# Scaling laws predict how much biological information single-cell data can reveal

**DOI:** 10.64898/2026.12.29.777451

**Authors:** Sijia Zhu, Jingyuan Hu, Gokul Gowri, Allon M. Klein, Rong Ma

## Abstract

Single-cell technologies generate diverse molecular profiles across cell types, biological conditions, and perturbations, yet how much biological information is gained by collecting more data remains difficult to predict. Across diverse single-cell data representations that summarize variation among cells or genes, we observe systematic scaling of biological information recovery with cell number and molecular depth, but the rigorous theoretical foundations remain elusive. We introduce a unified framework based on Random Matrix Theory that derives a broad class of single-cell scaling laws and characterizes how factors such as signal strength, noise, molecular depth, sample size, and batch effects determine recovery thresholds and information ceilings. We further extend this framework to representation learning and AI pretraining, showing how training-data scale and test-data quality jointly shape information recovery, including in models that translate cellular measurements into text. Finally, we use scaling laws fitted to pilot data to identify combinations of cell number and sequencing depth that minimize experimental cost while meeting specified information requirements. Applied to systemic lupus erythematosus data, this approach guides experimental design for recovering disease-associated biological signals. In perturbation screens, our scaling laws guide sequential allocation of a fixed cell budget across perturbations, improving virtual-cell predictions of cellular responses. Together, these results provide a quantitative basis for predicting the biological information gained from additional experimental, sequencing, and pretraining resources. Single-cell technologies generate diverse molecular profiles across cell types, biological conditions, and perturbations, yet how much biological information is gained by collecting more data remains difficult to predict. Across diverse single-cell data representations that summarize variation among cells or genes, we observe systematic scaling of biological information recovery with cell number and molecular depth, but the rigorous theoretical foundations remain elusive. We introduce a unified framework based on Random Matrix Theory that derives a broad class of single-cell scaling laws and characterizes how factors such as signal strength, noise, molecular depth, sample size, and batch effects determine recovery thresholds and information ceilings. We further extend this framework to representation learning and AI pretraining, showing how training-data scale and test-data quality jointly shape information recovery, including in models that translate cellular measurements into text. Finally, we use scaling laws fitted to pilot data to identify combinations of cell number and sequencing depth that minimize experimental cost while meeting specified information requirements. Applied to systemic lupus erythematosus data, this approach guides experimental design for recovering disease-associated biological signals. In perturbation screens, our scaling laws guide sequential allocation of a fixed cell budget across perturbations, improving virtual-cell predictions of cellular responses. Together, these results provide a quantitative basis for predicting the biological information gained from additional experimental, sequencing, and pretraining resources.

## INTRODUCTION

Single-cell sequencing enables molecular characterization of individual cells, revealing cellular diversity and changes in cell state across physiological conditions, disease, and experimental perturbations^1–4^. Interpreting these high-dimensional, noisy measurements requires extracting structure that captures meaningful biological variation^5^. Representation learning provides a general framework for this task: dimensionality reduction, visualization, trajectory inference, and network analysis transform single-cell measurements into representations of relationships among cells or genes^6^. Single-cell representations help identify cell types, characterize cell-state transitions, and compare biological responses^7^. The value of a representation depends on how faithfully it preserves the patterns relevant to the biological question, such as differences between cell types, subtle changes within a cell type, or relationships among responses to perturbations.

The single-cell community has progressively expanded profiling efforts, generating larger cellular atlases and perturbation screens to resolve increasingly diverse biological states and responses^1,2,8–10^. These efforts reflect the expectation that larger datasets can reveal finer distinctions among cell states and responses. The challenge of extracting the underlying biological structure from these datasets has motivated AI approaches that learn representations from large collections of cellular profiles^11^. Single-cell foundation models, for example, use these representations to identify cell states and marker genes and to predict perturbation responses^12–16^. Representations of cellular state also provide building blocks for AI systems that connect gene expression with natural language, as illustrated by Cell2Sentence and CellWhisperer^17,18^.

Although additional data may reveal more biological information, the magnitude of this gain and the point at which returns diminish remain difficult to predict^19–21^. In machine learning, scaling laws quantify how model performance on held-out data varies with training dataset size, model size, and computational budget. These relationships have guided model development and resource allocation^22–24^. For cellular representations, the corresponding question is how cell number and measurement quality affect biological information recovery. Quantifying these relationships would allow comparison of how models benefit from additional data and prediction of the measurements needed to recover a particular biological signal.

Resolving scaling laws for single-cell data is complicated by several factors that act together. Incomplete transcript detection and technical variability limit the biological structure available to a representation^25^. Information recovery depends on both cell number and molecular sampling depth: more cells improve estimation of shared expression patterns^26^, whereas more UMIs per cell reduce molecular sampling noise^27^. The measurement quality required also depends on the biological question. Distinguishing subpopulations within a cell type can require greater measurement sensitivity than separating major cell types^28^, and accurate cell-type separation can coexist with poor recovery of variation within a cell type^29^. Batch structure introduces additional complexity. Large studies often combine data from multiple biological samples and technical batches, capturing both shared and sample-specific biological variation alongside technical variations. Although batch correction methods are widely used to mitigate technical variation, they may inadvertently remove biological signals that overlap with batch-associated variation^30–32^ or introduce artificial structure^33–35^. Representation methods, from linear projections to deep neural networks, differ in how they handle these sources of noise, so the extent to which a representation preserves biological information as measurement conditions change requires careful evaluation.

Scaling laws in machine learning describe how model performance improves with larger training datasets, larger models, and more compute^22,23^. How these relationships extend to single-cell foundation models remains an open question: larger models can improve masked-learning performance^36,37^, yet downstream gains can plateau after pretraining on a fraction of the available data^19^. Beyond training-data scale, measurement quality also influences information recovery. Gowri et al.^38^ proposed an empirical scaling law linking measurement noise to the biological information retained in learned representations, based on a common pattern observed across models and tasks. However, how cell number and measurement quality jointly shape information recovery remains an open question. From an experimental perspective, information recovery further depends on how resources are allocated across cell number, molecular depth, and technical batches. Previous studies have examined tradeoffs between cell number and sequencing depth under fixed budgets for trajectory reconstruction^39^ and recovery of cell distributions^40^, as well as resource allocation for differential expression and genetic association^41,42^. However, these studies leave open how experimental resources and computational factors jointly determine the amount of biological information recoverable from single-cell data.

To address this gap, we develop a scaling-law framework based on random matrix theory (RMT)^43–45^ to explain and predict how biological information recovery scales with cell number, UMI depth, and technical batch structure in single-cell representation learning. The framework characterizes recovery thresholds, scaling rates, and information ceilings, while accounting for differences across representations and biological targets. We evaluate the scaling laws across diverse cellular representations and biological targets, including cell populations, developmental trajectories, gene coexpression networks, and differential expression. We further extend the scaling-law framework to AI pretraining and multimodal AI models integrating cellular representations with large language models (LLMs), revealing how pretraining scale and model choice shape biological information recovery, including generated text. Finally, we extrapolate scaling laws fitted to pilot data to guide experimental design, identifying cell-number and sequencing-depth combinations that minimize cost for a specified information-recovery target in a systemic lupus erythematosus (SLE) study. In this study, the selected design recovered key disease-associated changes in cell abundance and interferon activity reported in the original study using 81.6% fewer cells and 84.0% of the original median UMI depth per cell. We also use scaling laws to guide sequential cell acquisition under a fixed budget in perturbation screens. We evaluate this strategy by training STATE^46^ and PRnet^47^, two virtual-cell models that predict how gene expression changes in response to drug treatment. Compared with random sampling, this strategy required 39.4% fewer additional cells for STATE and 36.2% fewer for PRnet to reach the same information-score target on held-out perturbation responses. Together, these results establish a theoretical and practical foundation for predicting biological information recovery, evaluating representation quality, and guiding resource allocation across single-cell experiments and AI modeling for biological discovery.

## RESULTS

### A theoretical framework describes information scaling in cellular representations

To study the scaling laws of single-cell data, we asked how well a single-cell data representation captures biological state, such as cell types, developmental trajectories, or gene regulatory networks (Figure 1A). A computational method represents an expression matrix *X* as a single-cell data representation *H*_*X*_ = *f* (*X*). We evaluate this representation through the biological state *Y* underlying the single-cell data. In practice, we access *Y* through noisy measurements *Y* ^′^, such as paired protein abundance, or, more generally, through a learned representation *H*_*Y*_ of those measurements. Adapting the framework of Gowri et al.^38^, we quantify the biological information retained by *H*_*X*_ using an information score based on the canonical correlations between *H*_*X*_ and *H*_*Y*_ (STAR Methods):

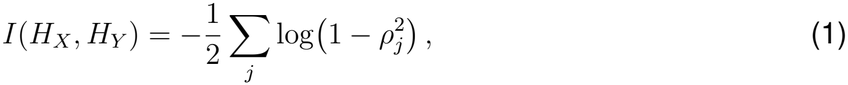

where *ρ*_*j*_ is the *j*th canonical correlation between *H*_*X*_ and *H*_*Y*_. When *H*_*X*_ and *H*_*Y*_ are jointly Gaussian, this score equals their mutual information. For a specified biological state *Y*, this nonnegative score measures the biological information captured by *H*_*X*_, with measurement noise in *Y* ^′^ weakening canonical correlations and limiting the shared signal that can be recovered.

**Figure 1:**
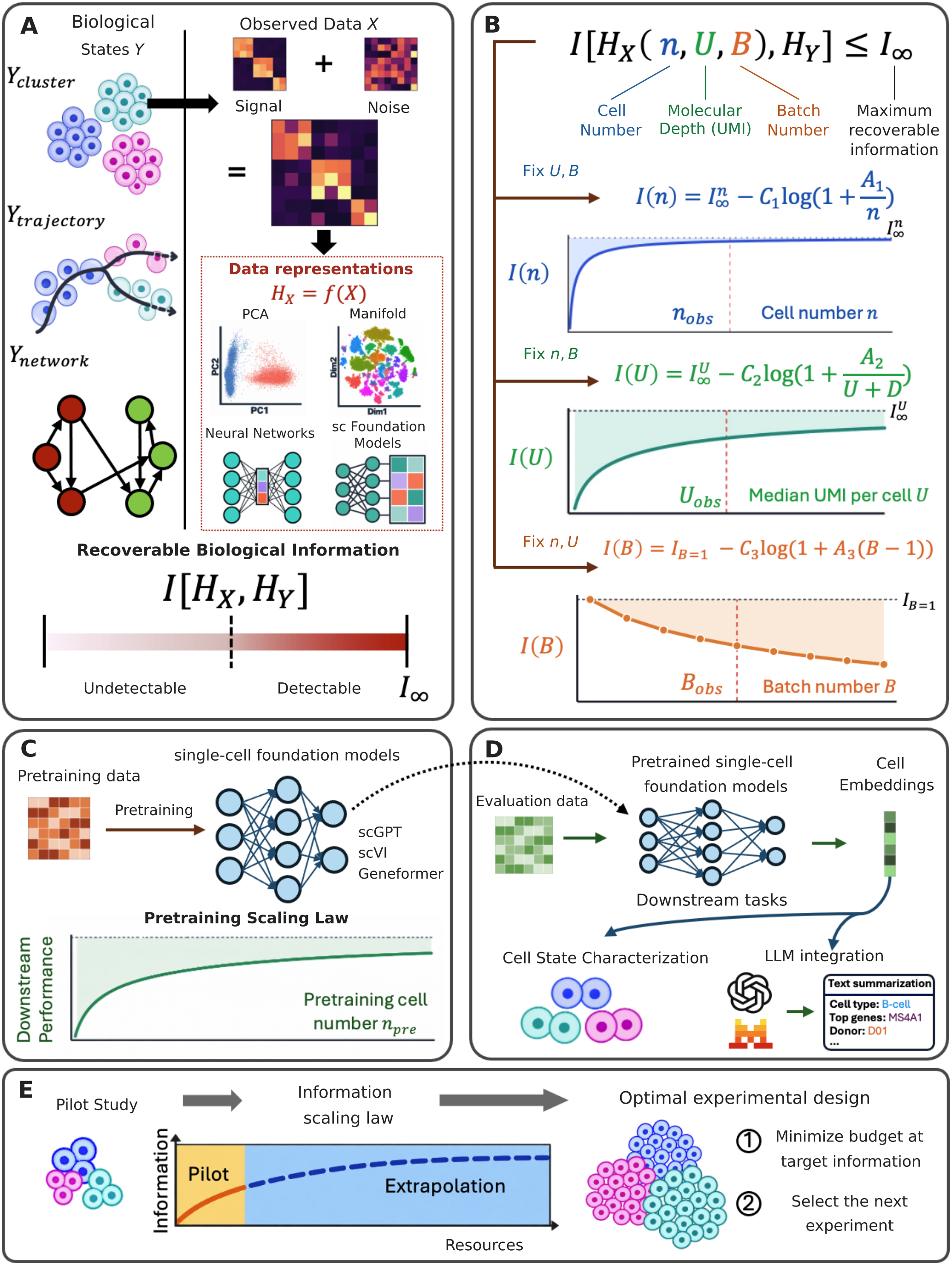
Information scaling laws guide single-cell experimental design. **(A)** Biological cell states *Y*, such as cell populations, trajectories, and networks, give rise to noisy data observations *X*. Biological information captured by cell representations *H*_*X*_ = *f* (*X*) is quantified using the information score *I*(*H*_*X*_, *H*_*Y*_) between *H*_*X*_ and a representation *H*_*Y*_ of *Y*, with information ceiling *I*_*∞*_. **(B)** Scaling laws describe how recoverable information changes with cell number, UMI count per cell, and batch number, holding the other variables fixed. Vertical dashed lines mark observed experimental settings. **(C)** Pretraining scaling laws relate pretraining cell number to downstream performance of single-cell foundation models. **(D)** Pretrained models encode evaluation data into cell embeddings for characterizing cell identity and state and integrating with large language models for biological interpretation. **(E)** Pilot data inform scaling-law extrapolation to guide experimental design: 1) minimizing experimental costs while retaining target information. 2) prioritizing the selection of next experiment.

To predict how biological information recovery changes with experimental resources, we use RMT to analyze the information score under an additive-noise model. The eigenvalue spectra and depth-dependent signal strengths observed in single-cell RNA data provide empirical support for the RMT model assumptions (Figure S1). A key prediction is a Baik–Ben Arous–Péché (BBP)-type phase transition in PCA recovery, whereby increasing measurement depth can make previously noise-obscured signals recoverable once their signal-to-noise ratios cross a critical threshold (Figure S2). RMT characterizes the spectral behavior of high-dimensional data matrices when both gene number and cell number are large, while accounting for their relative dimensions. This analysis yields a limiting expression for the information score (Box 1, particularly Eq. (6)), from which we derive scaling laws relating information recovery in single-cell representations *H*_*X*_ to cell number, molecular depth, and technical batch number (Figure 1B; STAR Methods). Our unified scaling law encompasses the UMI-depth scaling law of Gowri et al.^38^ as a special case (STAR Methods) and further generalizes it to high-dimensional data and to incorporate the interplay between cell number, batch number and UMI-depth in shaping biological information recovery.

First, at fixed molecular depth *U* (defined as median UMIs per cell) and technical batch number *B*, Eq. (6) yields the following scaling law for information recovery as a function of cell number *n*:

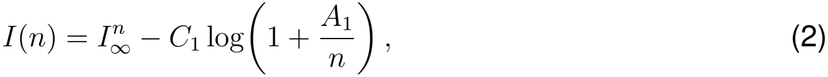

where 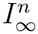 is the information ceiling as cell number increases, with *U* and *B* fixed. The parameters *A*_1_ and *C*_1_ are independent of cell number *n*, but depend on other experimental and biological factors, including *U*, *B*, gene number *p*, and underlying biological variation, with these dependencies characterized explicitly by closed-form expressions. This scaling law predicts that increasing cell number improves recovery of shared biological variation, but with diminishing gains as information recovery approaches its ceiling 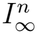 (Figure 1B).

Second, increasing molecular depth *U* strengthens biological signal relative to molecular sampling noise, thereby increasing the signal-to-noise ratio governing information recovery (STAR Methods). At fixed cell number *n* and batch number *B*, Eq.6 yields the following scaling law for information recovery as a function of molecular depth *U*,

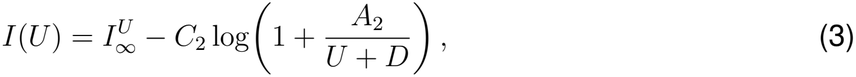

Where 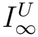 is the information ceiling as molecular depth increases, and *A*_2_, *C*_2_, and *D* are independent of *U*, with closed-form expressions determined by the remaining experimental and biological factors. As with cell-number scaling, increasing molecular depth improves information recovery with diminishing gains as the score approaches 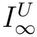 (Figure 1B).

Our RMT-based scaling law jointly models the effects of measurement noise and cell number on biological information recovery. Although increasing cell number improves information recovery, our scaling law predicts that the dependence on cell number is shaped by measurement noise (Document S2, Section S6.3). Specifically, greater input noise lowers the information Ceiling 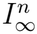 and increases the cell-number sensitivity *K* = *C*_1_*A*_1_, when biological variation and target recovery are held fixed. The definition of *K* follows from the large-*n* information deficit, 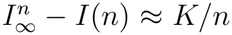. Thus, adding more cells to the same cell number baseline will lead to bigger improvement in the information score. Increasing cell number improves information recovery toward a ceiling determined in part by measurement quality. These predictions are supported by UMI-downsampling and controlled-noise experiments (Document S2, Figure S3).

Third, technical batch structure introduces an additional constraint on information recovery. For batch-corrected single-cell representations, we characterize information recovery in terms of both the shared biological signal retained after correction and the accuracy with which it can be estimated. At fixed total cell number *n* and molecular depth *U*, we obtain the following batch-number scaling law,

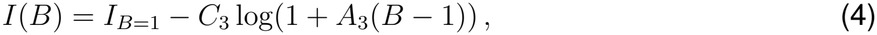

where *B* is the number of technical batches of equal size and *I*_*B*=1_ is the single-batch reference score at fixed cell number *n* and depth *U*. The parameters *A*_3_ and *C*_3_ are independent of batch number *B* but depend on other experimental and biological factors, particularly the degree of coupling between the technical batch-effect subspace and the biological signal subspace (STAR Methods). For batches of equal size and similar biological composition^32^, the scaling law predicts that distributing a fixed number of cells across more technical batches can reduce the amount of shared biological information retained after batch correction (Figure 1B; STAR Methods). Together, the information surface *I*(*n, U, B*) describes how cell number *n*, molecular depth *U*, and the number of technical batches *B* jointly determine biological information recovery. Each of the three scaling laws describes how information recovery changes as one factor varies while the other two are held fixed.

Derived analytically for PCA-based representations, these scaling laws also capture empirical information-scaling behavior across diverse single-cell representation methods, as we demonstrate below. The framework further extends to pretraining scaling in single-cell foundation models, linking pretraining cell number to biological information recovery in downstream tasks (Figure 1C). As one example, single-cell foundation models can be integrated with large language models to summarize single-cell data in text, as in CellWhisperer and Cell2Sentence^17,18^. Information in these text outputs also depends on single-cell model pretraining scale (Figure 1D).

Applying this framework supports extrapolation beyond the observed measurement conditions to guide optimal single-cell experimental design. By fitting the scaling relationships to cell and molecule subsamples from pilot data, we estimate an information surface that predicts biological information recovery across different experimental settings (Figure 1E). Combining this surface with the relationship between sequencing read pairs per cell *R* and molecular depth *U* (measured as median UMIs per cell), we identify combinations of cell number and sequencing depth that achieve a specified recovery target at minimum cost (Figure 1E).

#### Box 1.

**Random matrix theory for biological information recovery**

**Noisy measurements and biological targets**

Let *X* ∈ ℝ^*p*×*n*^ denote the noisy, normalized gene expression measurements of *p* genes in *n* cells, and let *Y* ∈ ℝ^*n*×*r*^ denote the underlying biological target, represented by *r* latent factors capturing aspects of cellular identity or biological programs. In practice, the biological target may itself be observed through another noisy measurement *Y* ^′^, such as paired protein abundance in the same cells. We model *X* and *Y* ^′^ through a shared low-rank signal with modality-specific loadings and noise: *X* = *U*_*X*_Λ_*X*_*Y*^⊤^ + *τ*_*X*_*W*_*X*_, *Y* ^′^ = *U*_*Y*_ Λ_*Y*_ *Y* ^⊤^ + *τ*_*Y′*_ *W*_*Y′*_. Here, *U*_*X*_Λ_*X*_*Y* ^⊤^ and *U*_*Y*_ Λ_*Y*_ *Y* ^⊤^ represent the low-rank signal components of the two measurements. *U*_*X*_ and *U*_*Y*_ describe how the shared biological factors contribute to the measured features in each modality, while the diagonal matrices Λ_*X*_ and Λ_*Y*_ characterize the strength of each factor, with entries *λ*_*X,k*_ and *λ*_*Y,k*_ for factor *k. W*_*X*_ and *W*_*Y ′*_ are independent noise matrices, scaled by noise levels *τ*_X_ and *τ*_*Y′*_, respectively. The biological target can be a noisy measurement or a noiseless reference, including discrete labels; the target choices and their representations are summarized in Table S5.

**Information score and signal recovery**

To derive how the information score in Equation 1 changes with the model parameters of the expression data *X*, we consider *H*_*X*_ and *H*_*Y*_ formed by principal component analysis (PCA) of *X* and *Y* ^′^, respectively. In the absence of noise (*τ*_*X*_ = *τ*_*Y′*_ = 0), PCA applied to either dataset recovers the subspace spanned by the shared latent biological factors in *Y*. With noise, however, the estimated principal components may deviate from the underlying biological factors. RMT quantifies this deviation under a high-dimensional asymptotic regime in which both *n* and *p* are large, with *p/n* → *c*_*X*_ *>* 0, while the paired measurement dimension satisfies *p*_*Y*_ */n* → *c*_*Y*_ *>* 0, and the number of shared factors *r* remains fixed. This asymptotic regime provides an approximation for finite datasets and does not imply that the number of measured genes must increase as more cells are collected.

Under these assumptions, let *θ*_*X,k*_ and *θ*_*Y,k*_ denote the asymptotic squared inner-product between the estimated PCA component and the true biological factor *k*, with *θ*_*Y,k*_ defined analogously for *Y* ^′^. RMT yields the following closed-form expression for *θ*_*X,k*_ ^25,48^

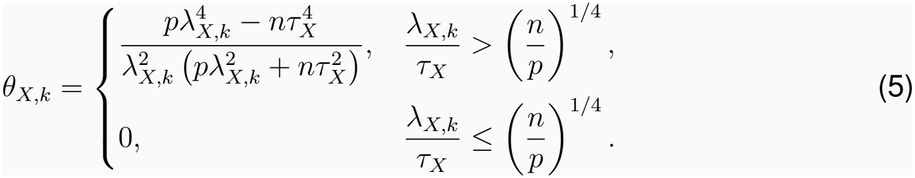

Here, *λ*_*X,k*_*/τ*_*X*_ measures the signal strength relative to noise. This expression reveals a phase transition in factor recovery: below a critical signal-to-noise ratio, the estimated PCA component has asymptotically zero alignment with the true biological factor, whereas above this threshold, recovery improves with increasing signal strength^48,49^. An analogous relationship holds for *θ*_*Y,k*_.

Because *X* and *Y* ^′^ provide independent noisy measurements of the same latent biological factors, the squared canonical correlation associated with factor *k* converges to the product of their recovery coefficients, 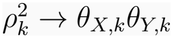. Substituting this relationship into Eq.(1) yields

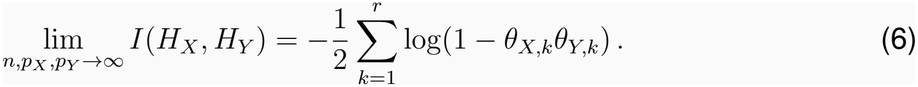

This expression connects the phase transition in PCA recovery to biological information recovery: a shared factor contributes to the information score only when it is recoverable in both representations, and its contribution increases with stronger recovery. When the biological target is measured without noise, *θ*_*Y,k*_ = 1, so information recovery is limited solely by the accuracy of the corresponding factor in *H*_*X*_.

Importantly, the recovery coefficients depend on experimental resources. Both cell number *n* and UMI depth *U* can increase the recovery coefficient *θ*_*X,k*_. More cells improve estimates of shared biological factors, while more UMIs per cell reduce relative sampling noise. At fixed *n*, correcting for more technical batches *B* can remove more of the shared biological signal. Accounting for these effects in Equation 6 and varying one factor at a time yields the scaling laws in Equations 2–4 (STAR Methods).

### Single-cell representations show resource-dependent information scaling

To quantify information scaling empirically, we computed the information score across 30 single-cell representation methods: 5 linear methods, 5 manifold learning methods, 10 neural networks, and 10 foundation models (Figure 2A; Table S1; STAR Methods). We fitted the free parameters in each scaling law (Equations 2–4) to the empirical information scores (STAR Methods). Using DOGMA-seq data^50^ from control and stimulated human peripheral blood mononuclear cells, we generated 1,380 representation matrices and evaluated RNA-derived representations against four measured biological signals: antibody-derived tag (ADT) abundance, chromatin accessibility (ATAC), cell type, and stimulation state. We computed information scores as RNA depth increased from 25 to 2,488 median UMIs per cell at fixed cell number, and as cell number increased from 250 to approximately 16,500 at fixed UMI depth.

**Figure 2:**
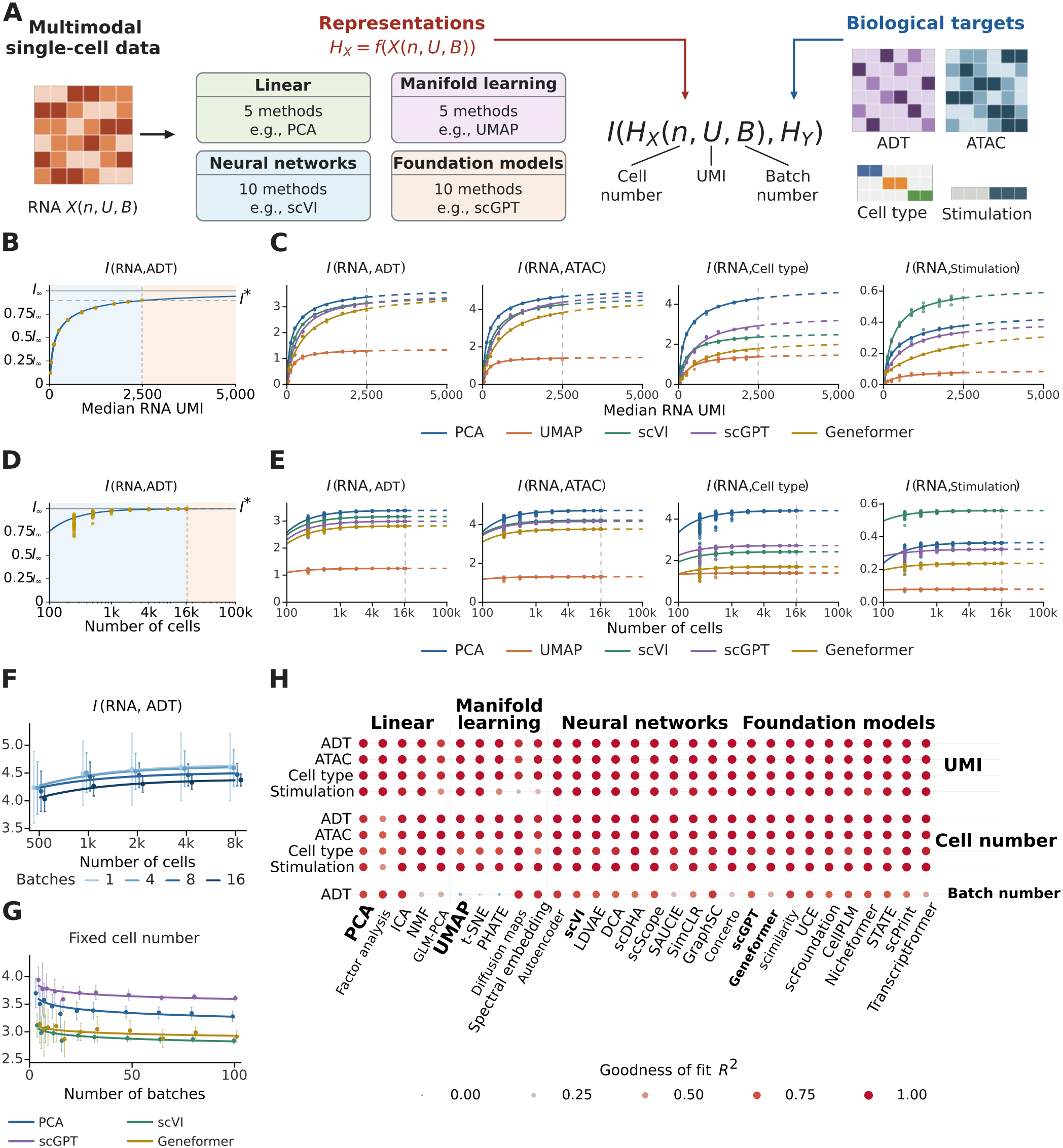
Information scaling laws across cell representations and biological targets. **(A)** Evaluation framework. RNA representations generated by linear methods, manifold learning, neural networks, and foundation models are evaluated using the Gaussian information score against matched protein measurements (ADT), chromatin accessibility (ATAC), cell types, and stimulation conditions. **(B)** Illustration of sequencing-depth scaling using PCA representations and the ADT target, showing observed information recovery, extrapolation, and the information ceiling. **(C)** Sequencing-depth scaling for five representative methods across four biological targets. Points show 5 replicates. **(D)** Illustration of cell-number scaling using PCA representations and the ADT target, showing extrapolation toward the information ceiling. **(E)** Cell-number scaling for the same methods and biological targets. In (D) and (E), points show 50 replicates, solid curves show fitted relationships, dashed curves show extrapolations, and vertical dashed lines mark the observed resource limits. **(F)** Cell-number scaling of RNA–ADT information at different batch numbers. Error bars represent standard deviation across 10 replicates. **(G)** Batch-number scaling at fixed cell number for four representation methods. Error bars represent standard deviation across replicates. **(H)** Goodness of fit across representation methods and biological targets.

The empirical UMI scaling at fixed cell number showed a typical scaling pattern, with information recovery increasing with UMI depth and approaching a plateau thereafter, as illustrated by PCA representations evaluated against ADT (Figure 2B). The fitted RMT depth law extrapolates this curve toward 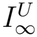, the depth law associated information ceiling. Similar saturating trends were observed across different representation methods and all four biological targets (Figure 2C; Figures S4–S7). The RMT-derived depth law in Eq. (3) captured these trends well, with the rate of information gain and predicted ceiling depending on both the representation method and the biological target.

The empirical cell-number scaling at fixed UMI depth likewise showed an initial rise in information recovery at smaller cell numbers followed by diminishing returns thereafter, consistent with our cell-number scaling law in Eq. (2), as illustrated by PCA representations evaluated against ADT (Figure 2D). The fitted RMT cell-number law extrapolates toward 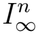, the cell number law associated information ceiling. Similar trends were observed across representation methods and all four biological targets (Figure 2E; Figures S8–S11), although the rates of information gain and predicted ceilings varied by representation method and target. Noteworthily, within their respective sampled ranges, the cell-number curve approached saturation earlier than the UMI-depth curve (Figure 2B-E).

We next examined batch-number scaling using paired RNA and ADT measurements from the COMBAT blood cohort^51^, which contained 124 participants, defining each participant as a batch. Using PCA representations, we evaluated cell-number scaling at 1, 4, 8, or 16 participants, sampling cells approximately evenly across the selected participants. At each batch number, information increased with cell number over the 500–8,000-cell range and approached a plateau. However, at the same cell number, shared information recovery was on average lower when cells were drawn from more participants (Figure 2F). In a complementary analysis, we selected one biological sample per participant and held the total cell number at 10,000 while varying participant number from 4 to 100. As the number of participants increased, nearly all representation methods recovered less biological information shared across batches (Figure 2G; Figure S12). The recovered biological signal shared between RNA representations and ADT decreased predictably with batch number, consistent with the RMT-derived batch-number scaling law (Equation 4;STAR Methods).

The RMT-derived scaling laws fit the observed UMI-depth and cell-number scaling patterns well across representation classes and biological targets (Figure 2H). To assess whether these trends extended beyond the illustrated methods, we evaluated all 30 representations across the biological targets and inspected the complete set of scaling curves (Figure 2H; Figures S4–S12). The RMT-derived laws fit UMI-depth and cell-number scaling better than batch-number scaling, with median *R*^2^ values of 0.996, 0.993, and 0.689, respectively. Among the four representation classes, foundation models showed the highest median *R*^2^ for both UMI-depth (0.999) and cell-number (0.998) scaling. We also tested sensitivity to scoring dimension, a user-selected hyperparameter that sets the number of dimensions used to compute the information score. The observed scaling patterns persisted across the tested scoring dimensions, supporting the robustness of the theoretical predictions to this choice (Figures S13–S15). Together, these results support RMT-derived scaling laws as a common description of resource-dependent information recovery.

### Information scaling tracks task-specific recovery of biological structure and signals

To establish the biological meaning of information scaling, we generated a range of information levels by subsampling RNA UMIs in a CD4+ T-cell activation dataset^52^. From the full-depth data, we inferred three aspects of the biological states of the sampled cells: cell clustering, pseudotime ordering, and gene coexpression networks. We then evaluated how well these structures could be recovered from subsampled data, using the full-depth analyses as references (Figure 3A; STAR Methods). For each task, we defined a task-specific information score that quantifies the information shared between the cell representation derived from UMI-subsampled RNA data and the corresponding biological structure inferred from the full-depth data Table S5. Higher scores therefore indicate greater recovery of the reference structure. Similarly, we define global RNA information as the information score between the cell representations derived from the UMI-subsampled RNA data and the corresponding full-depth data.

**Figure 3:**
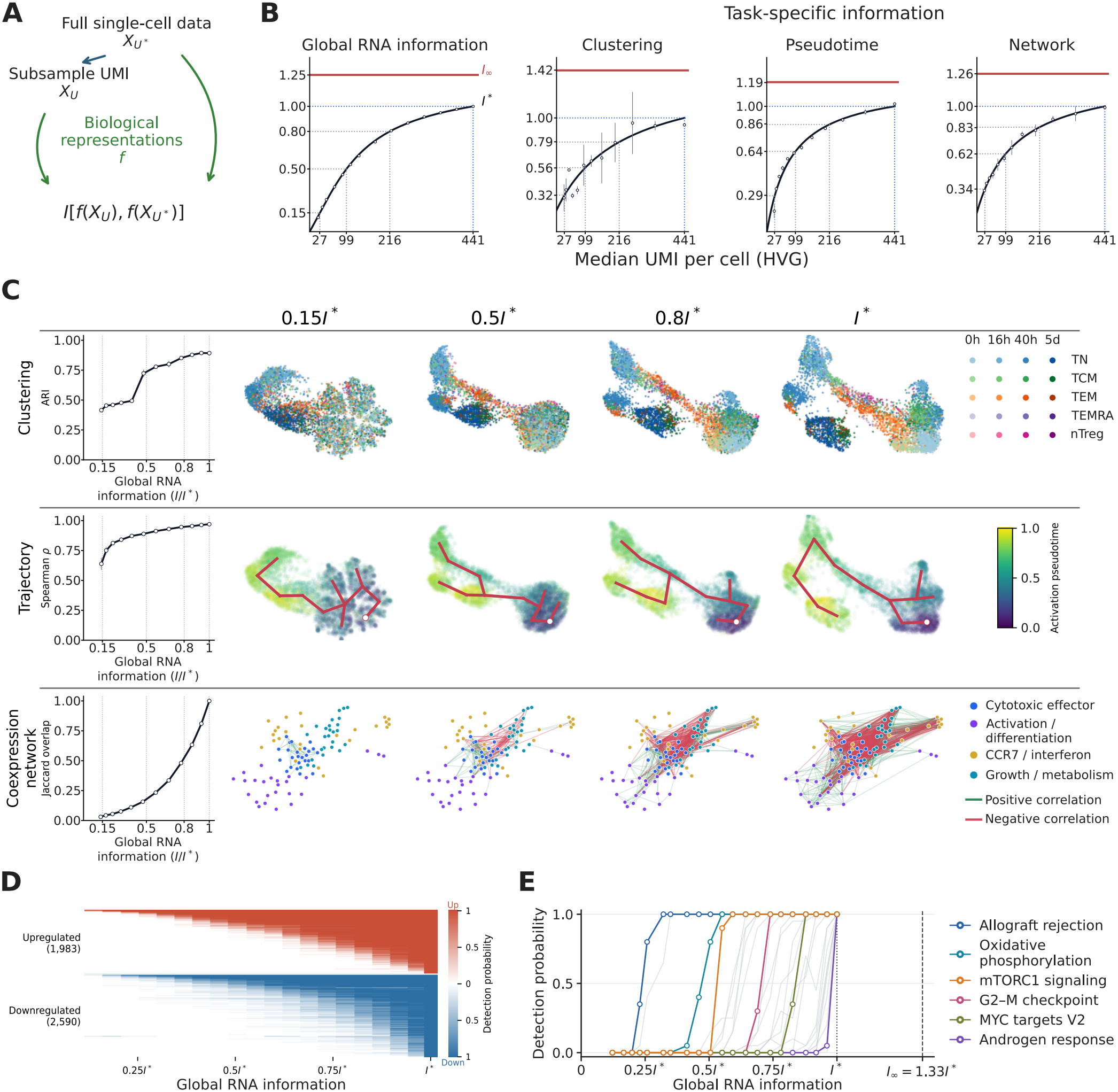
Recovery of biological information with increasing single-cell sequencing depth. (A) UMI subsampling framework for comparing biological representations with the full-data reference. (B) Global and task-specific information as functions of UMI depth; *I*^∗^ denotes reference information and *I*_*∞*_ the asymptotic limit. (C) Cell clustering, inferred trajectories, and gene coexpression networks at increasing fractions of reference information. (D) Differential expression in central memory CD4^+^ T cells 16 h after activation versus baseline (0 h). Detection probability is the fraction of 20 UMI subsamples per depth that reproduced full-depth upregulation (red) or downregulation (blue) at FDR *<* 0.05. (E) Detection probabilities for selected biological gene sets, illustrating their differing information requirements.

Both global RNA information and task-specific information scores increased with UMI depth, but exhibited distinct scaling behaviors (Figure 3B). Pseudotime and network information approached saturation faster than clustering information, with fitted information ceilings *I*_∞_ also varying across tasks These differences indicate that distinct aspects of biological structure are recovered at different rates as molecular depth increases. Consistent with these trends, higher global RNA information was accompanied by clearer separation of cell populations, greater agreement of inferred trajectories with the full-depth analysis, and recovery of more reference coexpression connections (Figure 3C). To quantify these relationships, we compared global RNA information with task-specific information scores and empirical measures of biological recovery. Across clustering, cell-type separation, differential expression, trajectory inference, and coexpression networks, these measures were correlated with global RNA information (Figure 3C, Figures S16), showing that increases in global RNA information were consistently associated with improved biological recovery across analysis tasks.

We next asked how much global RNA information was needed to detect differential expression reliably for individual genes. For each gene identified as differentially expressed in the full-depth data, we measured how often subsampling reproduced that finding. For many genes, the probability of detection rose sharply over a narrow range of global RNA information. This transition occurred at different information levels for different genes (Figure 3D). Biological programs required different information levels for reliable detection. For example, allograft rejection and oxidative phosphorylation are recovered at lower information levels than the G2–M checkpoint and MYC targets V2 gene sets (Figure 3E). These information-scaling relationships were also observed using scVI-generated and pretrained scGPT representations (Figures S17 and S18). Together, these results connect information scaling to recovery of biological structure across multiple analysis tasks.

### Scaling laws reveal how pretraining scale and model choice shape biological information recovery in single-cell AI models

In AI, larger training datasets are used to improve performance^22,23^. Pretraining allows a model to learn general patterns from a large dataset before it is adapted to specific downstream tasks. In single-cell analysis, a pretrained model uses these patterns to convert a new cell’s gene expression profile into a latent representation. A key question is whether these representations capture more biological information when the model is pretrained on more cells. To address this question, we extended the RMT framework to predict how training cell number and UMI depth affect information recovery in an independent test dataset. In this framework, principal components learned from the training data serve as the basis for representing test cells (STAR Methods). To test the pretraining scaling law for cell representations, we pretrained three models—Geneformer, scGPT, and scVI—at 14 scales ranging from 2,220 to 12.8 million cells sampled from the scTab dataset^53^. A separate analysis varied UMI depth at a fixed number of pretraining cells. We first used DOGMA-seq, a dataset excluded from pretraining, to assess how well the pretrained representations captured ADT abundance, chromatin accessibility, cell type, and stimulation state, the same four targets used to evaluate representation learning (Figure 2A). We found recovered information accross these targets increased with pretraining cell number and molecular depth, as in representation learning (Figure S19). Diminishing returns and an approach to saturation remained evident, consistent with performance plateaus reported in a recent evaluation of single-cell foundation models^19^. Within the measured range, increasing pretraining cell number continued to improve the representations learned by Geneformer, scGPT, and scVI, as indicated by increasing higher information score. In a baseline comparison, information scores for the pretrained PCA model remained nearly constant as the number of pretraining cells increased (Figure S19).

Single-cell foundation models can also serve as cellular encoders, embedding gene expression into representations that can be integrated with LLMs to build multimodal AI systems. Cell2Sentence and CellWhisperer illustrate two approaches to linking gene expression and text^17,18^. To investigate whether our theory-derived scaling laws extend to these multimodal systems, we adapted the framework by coupling a single-cell foundation model, acting as a cellular encoder, to an LLM through an adapter that enables the LLM to generate a text description of a given cell (Figure 4A,B). We paired each of the three cellular encoders with five language models—Mistral 7B Instruct v0.2, Qwen3.8-27B, gpt-oss-20b, Llama 4 Scout, and Phi-4 (14B)— for a total of 15 combinations (Figure 4A, Table S2 and STAR Methods). For each combination, we evaluated generated descriptions for the same 10,000 held-out cells against reference descriptions combining cell type, tissue of origin, and sample disease annotation (Figure 4C). We computed the information score between embeddings of the generated and reference descriptions (Table S3 and STAR Methods). Mistral generally achieved the highest scores and gpt-oss-20b the lowest, with Qwen, Llama, and Phi in between (Figure 4D). Increasing encoder pretraining data improved information recovery for all five language models, with diminishing returns captured by the fitted scaling laws.

**Figure 4:**
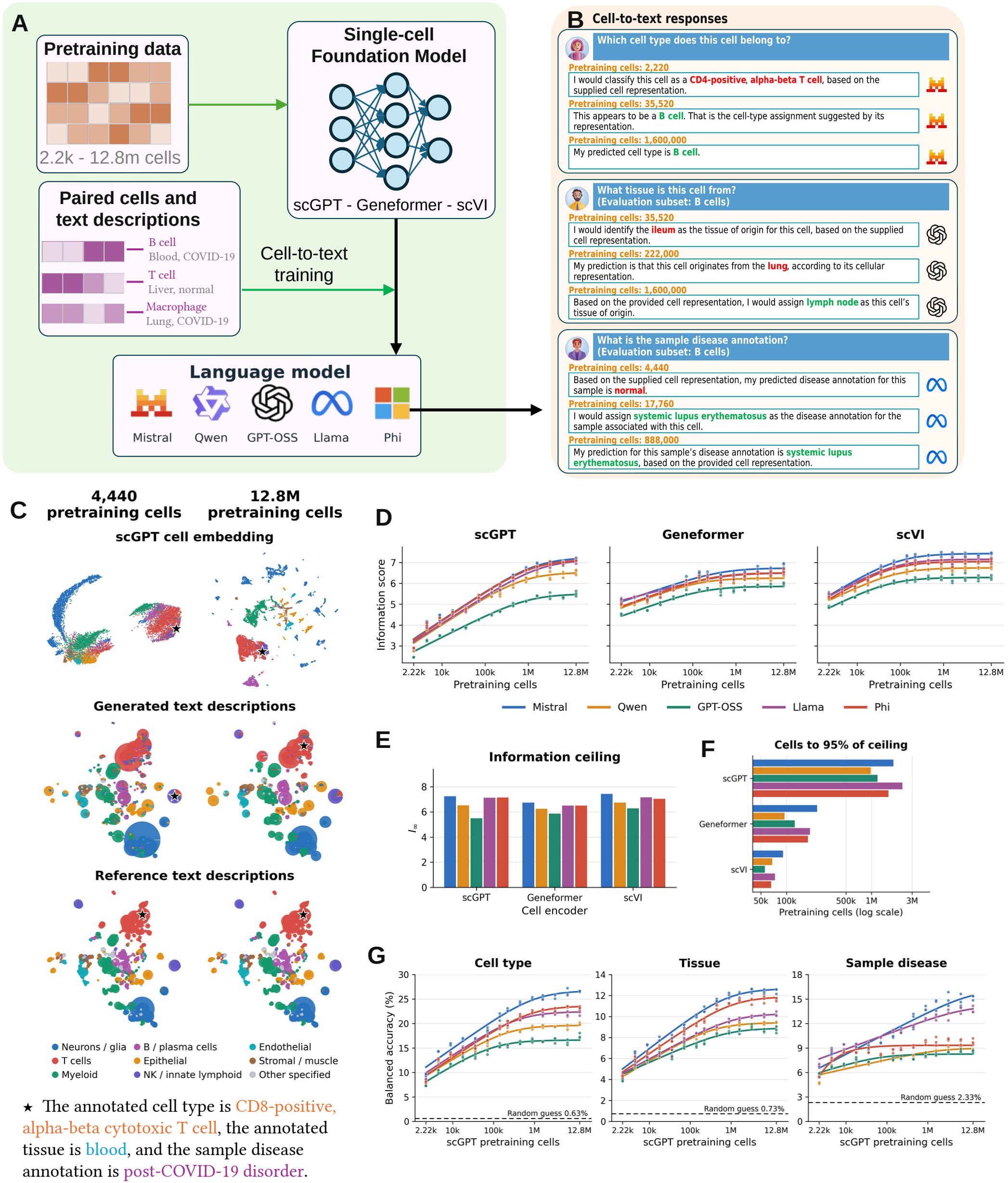
Cell-number scaling of information recovery in cell-to-text AI models. **(A)** Cell-to-text framework linking three single-cell foundation models to five language models through training on paired cells and text descriptions. **(B)** Illustrative responses to cell-type (Geneformer with Mistral 7B), tissue (scGPT with gpt-oss-20b), and disease (scVI with Llama 4 Scout) queries across pretraining scales. Tissue and disease queries were evaluated on B cells. Green and red text indicate correct and incorrect answers, respectively. **(C)** UMAP projections of scGPT cell embeddings, generated text descriptions, and reference text descriptions at two pretraining scales. Stars highlight the same example cell across projections. **(D)** Cell-number scaling of the information score *I* for each combination of cell encoder and language model. **(E)** Fitted information ceilings *I*_*∞*_ for each encoder–language model combination. **(F)** Number of pretraining cells required to reach 95% of each fitted information ceiling. **(G)** Cell-number scaling of balanced accuracy for cell-type, tissue, and sample disease prediction using scGPT as the cell encoder.

The fitted scaling laws also revealed distinct contributions of language-model and cellular-encoder choice. Fitted information ceilings varied less across cell encoders than across language models. For a given language model, the lowest ceiling across the three encoders was 7.3% to 12.5% below the highest. For a given encoder, the corresponding difference across the five language models was 13.0% to 24.1% (Figure 4E). The number of pretraining cells needed to reach 95% of each model’s fitted ceiling showed the opposite pattern. For all five language models, scGPT required more than 10 times as many cells as scVI, with Geneformer in between. For each encoder, the required number of cells varied by less than threefold across language models (Figure 4F).

We next evaluated the generated descriptions on three classification tasks. We used each language model paired with scGPT to predict cell type (160 classes), tissue of origin (137 classes), and disease condition (43 classes) for the 10,000 held-out cells. To account for class imbalance, we measured balanced accuracy and found that all five models substantially outperformed random guessing across all three tasks, even at the smallest pretraining size (Figure 4G). As the number of pretraining cells increased from 2,220 to 12.8 million, balanced accuracy generally increased across all three tasks. For example, Mistral’s balanced accuracy increased from 9.5% to 26.6% for cell type, from 4.3% to 12.4% for tissue of origin, and from 5.9% to 15.2% for disease condition (Figures 4G and S20). These findings demonstrate that pretraining on more cells enables language models to generate more accurate descriptions of cellular identity and biological context.

### Scaling laws identify a minimum budget design that preserves disease findings in SLE

Single-cell studies require prespecifying how many cells to profile and how deeply to sequence each cell. Existing tools address specific aspects of this decision. FastQDesign uses downsampling of a reference dataset to optimize recovery of clusters, marker genes, and trajectories^54^, while scPower models statistical power for differential expression and eQTL analyses^41^. In contrast, our joint scaling laws capture how cell number and molecular depth interact to determine biological information recovery. Given a pilot-study dataset, we can fit these laws to cell and molecular subsamples and extrapolate information recovery to larger datasets and measurement conditions beyond those observed in the pilot.

We formulated design as a joint choice of cell number and sequencing depth, measured as raw gene expression (GEX) read pairs per cell (Figure 5A; STAR Methods). For each candidate design, the fitted information surface predicts information retention, defined as the fraction of the attainable information ceiling *I*_∞_ recovered. We evaluated retention both globally across all cells and locally within selected cell populations or programs, accounting for biological signals that might be missed by designs preserving overall cellular structure (Figure 5B). We applied this framework to a donor cohort to identify the minimum budget design satisfying prespecified information-retention requirements.

**Figure 5:**
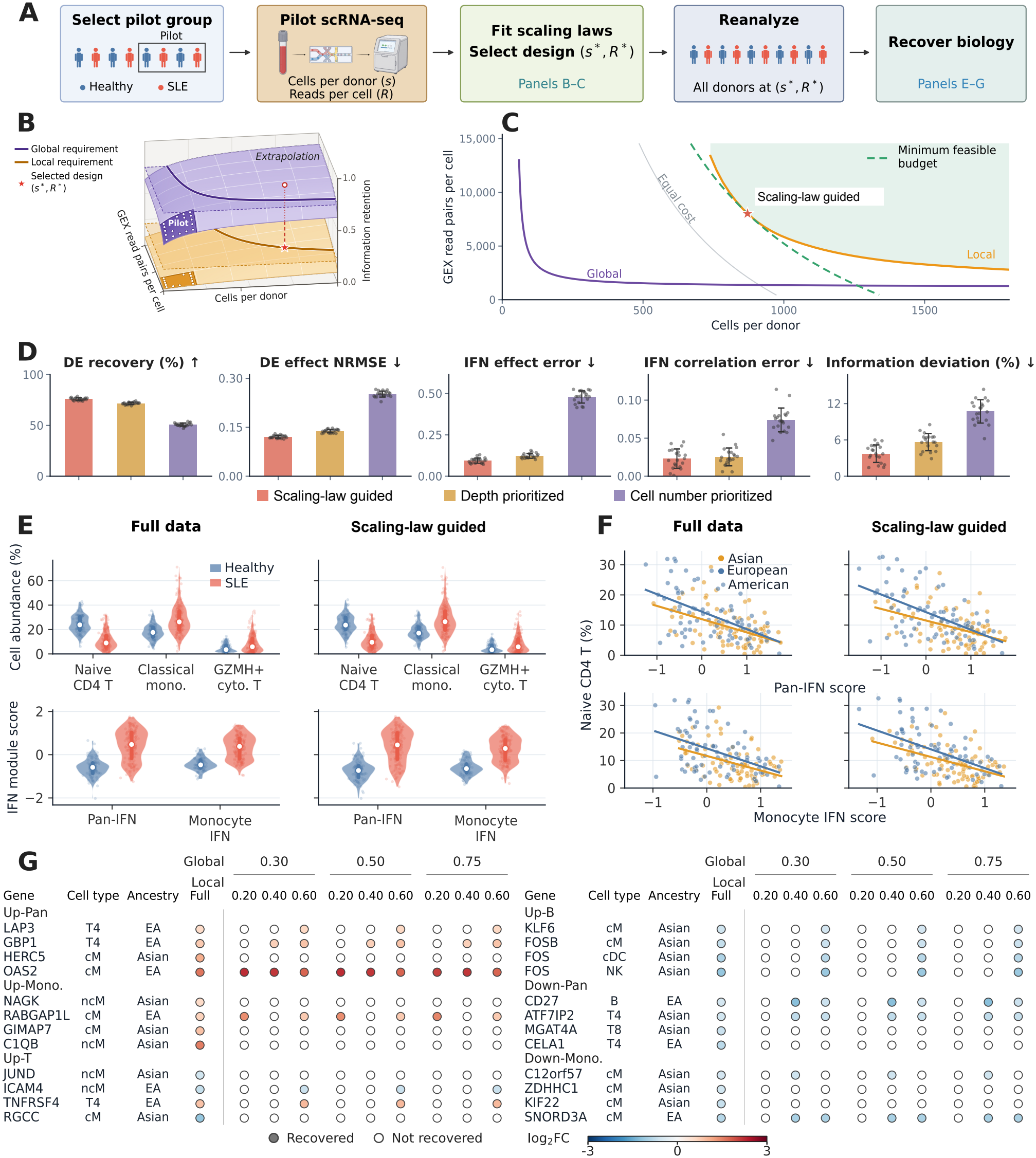
Minimum budget design for an SLE cohort. **(A)** Pilot-based selection of (*s*^∗^, *R*^∗^) and retrospective evaluation across all donors; *s*, cells per donor; *R*, raw GEX read pairs per cell. **(B)** Global and local information retention surfaces showing pilot coverage and extrapolation; horizontal planes mark requirements and curves mark their intersections with the surfaces. **(C)** Joint preparation and sequencing cost minimization: solid curves mark requirements, shading indicates predicted feasibility, gray curves connect equal-cost designs, and the green dashed curve marks the minimum feasible cost attained at the star. **(D)** Comparison of the scaling-law-guided, depth-prioritized, and cell-number-prioritized designs at the same planned cost, using the full data as the reference. bars and error bars show means and SDs across 20 sampling repeats (dots), with arrows indicating the favorable direction. **(E)** Cell abundances and IFN module scores in healthy (*n* = 98) and SLE (*n* = 158) donors. **(F)** IFN–abundance associations in SLE donors (83 Asian and 75 European American). Points represent donors and lines show ancestry-specific fits. **(G)** Recovery of 24 representative differential expression (DE) associations across retention requirements; filled/open circles indicate recovered/unrecovered associations and color indicates log_2_ fold change.

In the SLE cohort of Perez et al.^3^, we fitted scaling laws using pilot data from 78 donors (446,281 cells) and retrospectively evaluated the selected design across all 256 donors, including the pilot donors (STAR Methods). We required at least 0.75 global information retention and 0.60 local retention in each of three cell populations: naive CD4 T cells, GZMH^+^ cytotoxic T cells, and classical monocytes. Minimizing the joint reference cost of cell preparation and sequencing specified 871 cells per donor and 8,023 GEX read pairs per cell (target mean of 2,127 UMIs per cell), corresponding to a planned reference cost of USD 19,547.59 (Figure 5C; Table S4). The local retention requirement for GZMH^+^ cytotoxic T cells was the binding constraint (predicted retention 0.600), whereas predicted global retention was 0.840. Applied to the full dataset, this design retained 222,451 of 1,208,030 cells (after QC), an 81.6% reduction; the median molecular depth was 1,782 UMIs per cell in the first repeat, compared with 2,121 in the full data.

At the same planned reference cost, the scaling-law-guided design recovered 76.0 ± 1.3% of the fixed 502 reference associations, compared with 71.7 ± 1.1% for the depth-prioritized design and 50.8 ± 1.6% for the cell-number-prioritized design (mean ± SD across 20 sampling repeats; Figure 5D).

We next assessed whether the selected design preserved key biological findings from the original study. The major differences between SLE and healthy donors (158 SLE and 98 healthy donors) remained detectable (Figure 5E): naive CD4 T cells were less abundant in SLE, classical monocytes and GZMH^+^ cytotoxic T cells were more abundant, and both pan-IFN and monocyte IFN scores in classical monocytes were higher. All five differences remained significant (*P <* 0.01). After adjustment for covariates and combination across ancestry groups, naive CD4 T cell abundance was 12.0 percentage points lower in SLE than in healthy donors in the selected design, closely matching the 12.6 percentage points in the full data.

The selected design also preserved the association between interferon (IFN) activity and cell composition among the 158 SLE donors. IFN module scores remained negatively correlated with naive CD4 T cell abundance (Figure 5F). Combining results across Asian and European American ancestry groups, the correlations were *r*_meta_ = −0.49 for the pan-IFN score and −0.48 for the monocyte IFN score in the selected design, closely matching the corresponding values of −0.49 and −0.44 in the full data.

Finally, we examined how retention requirements affect disease-signal recovery and the required reference cost. Recovery of differential expression between SLE and healthy donors was more sensitive to local than global retention requirements (Figure 5G). With the global retention requirement fixed at 0.75, raising the local requirement from 0.20 to 0.60 improved mean recovery of 502 reference associations from 25.5% to 76.9% across three repeats, while increasing the minimum planned reference cost from USD 1,550.81 to USD 19,547.59 (Table S4). In contrast, increasing the global retention requirement from 0.30 to 0.50 did not change the selected design, as the local retention constraints remained binding. These results quantify the tradeoff between recovering population-specific disease signals and reducing modeled experimental costs.

### Scaling laws guide the allocation of cells in perturbation screens

We next asked whether scaling laws could guide how to allocate a fixed cell budget across perturbation conditions. Data from perturbation screens can be used to train virtual-cell models to predict how gene expression changes in response to drug treatment. Using the Tahoe-100M dataset^55^, we asked whether scaling laws could help identify which experiments to add to the training set next (Figure 6A). A fixed cell budget can be allocated between sampling new drug–cell line combinations and collecting more cells for combinations already measured^56^.

**Figure 6:**
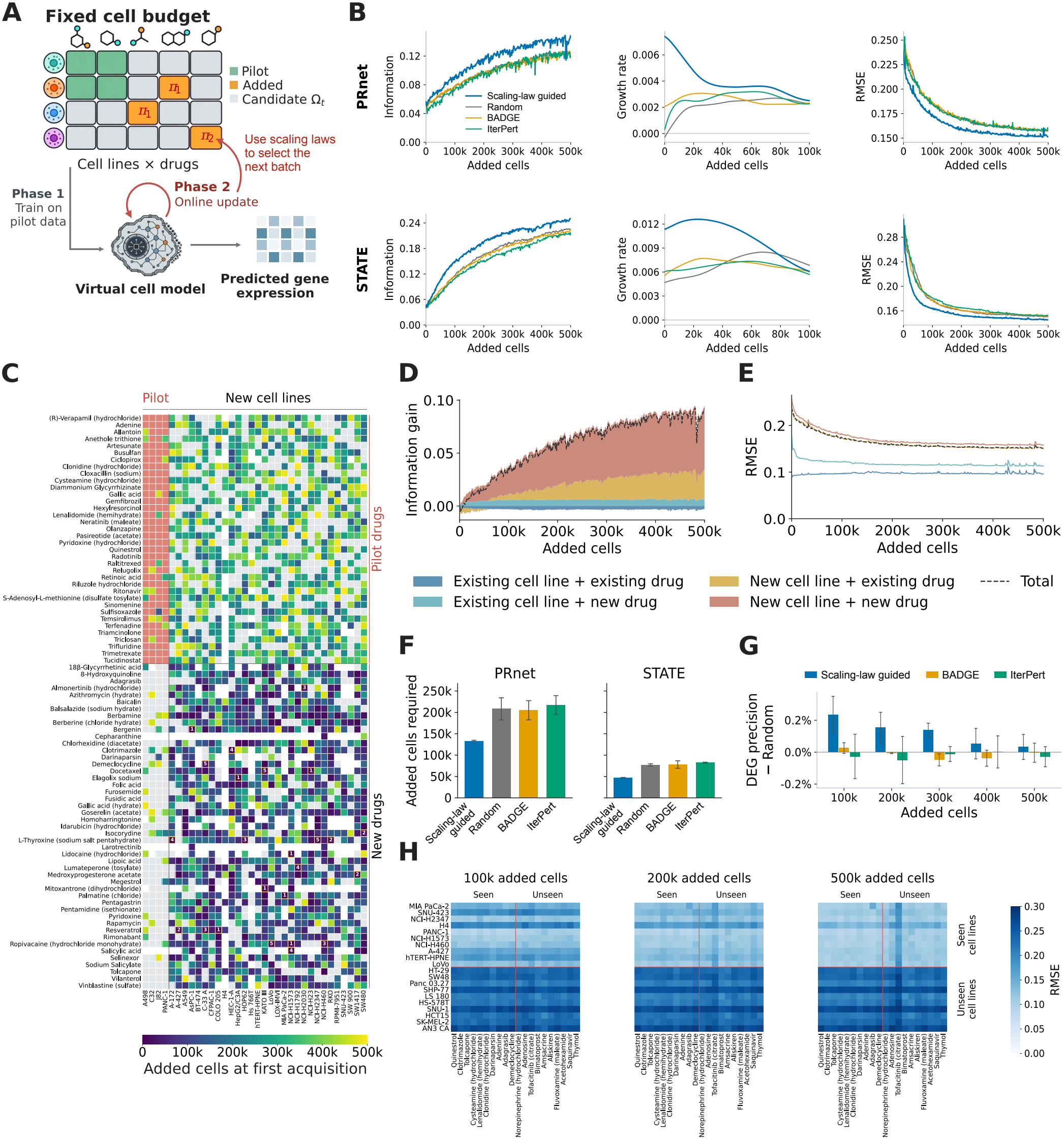
Cell sampling strategies and virtual-cell prediction in the Tahoe dataset. (A) Scaling-law-guided sampling workflow for virtual-cell model training and online updating. (B) Comparison of 4 sampling methods using STATE and PRnet across information score, information growth rate, and response root mean square error (RMSE), respectively. (C) Order in which scaling-law-guided sampling acquired cells from each drug–cell line combination. (D) Information-gain contributions for four groups defined by whether cell lines and drugs were present in the initial pilot, together with the overall total. (E) Within-group RMSE for four groups defined by whether cell lines and drugs were present in the initial pilot, together with the overall RMSE. (F) Additional cells required to reach an information score of 0.1 using STATE and PRnet. (G) Differentially expressed gene precision relative to Random at 100k, 200k, 300k, 400k, and 500k added cells. (H) Held-out response RMSE across seen and unseen cell lines and drugs at 100k, 200k, and 500k added cells using scaling-law-guided sampling.

We considered training data from a set Π of perturbation conditions, each defined by a drug and a cell line. Holding the fraction of cells from each condition fixed, our scaling law gives how information recovery changes with the total number of training cells *N* using the cell-number scaling law,

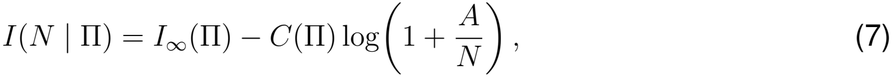

To assess how additional training cells affected prediction accuracy, we used an online learning setup. After each acquisition, we updated the virtual-cell model using a mix of newly acquired and previously sampled cells. Adding a batch of cells can change the relative frequencies of perturbation conditions in the existing training data. We therefore adapted the scaling law to predict the information gain for each drug–cell line pair in a candidate batch. For each pair, we modeled the coefficient C to depend on how many cells we had sampled for the drug and the cell line separately, as well as their similarity to drugs and cell lines in the pilot. The more cells we had already sampled for that particular pair, the smaller the predicted gain from adding a fixed number of cells (Figures S21 and STAR Methods).

Given a fixed cell budget, we sought to select and order *T* batches from the candidate set Ω to maximize cumulative predicted information gain,

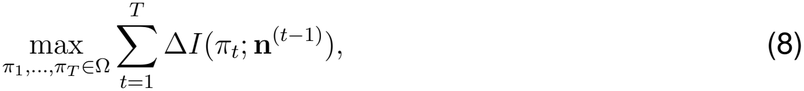

where *π*_*t*_ is the batch selected at step *t* from the remaining eligible batches Ω_*t*_ (Figure 6A). The batch gain Δ*I* sums the predicted gains across pairs given the prior cell counts **n**^(*t*−1)^ for each drug, cell line, and pair.

We evaluated scaling-law-guided sampling on two virtual cell models STATE^46^ and PRnet^47^, comparing it with random sampling, BADGE^57^, and IterPert^56^. We defined the pilot using 153k treated cells from 36 drugs across 4 cell lines. Each strategy then acquired 500k additional cells in batches of 1k–5k cells. Each batch contained one or more experiments (drug–cell line combinations), with at least 250 cells per experiment. Across three computational seeds, scaling-law-guided sampling generally achieved higher mean information and lower RMSE over almost the entire acquisition range for both models (Figure 6B). Its information growth rate was also higher during the early rapid-growth phase, with diminishing gains as acquisition progressed.

Scaling-law-guided sampling initially prioritized combinations in which both the drug and the cell line were absent from the pilot (Figure 6C). Combinations involving new cell lines accounted for most of the observed information gain (Figure 6D). The reduction in RMSE was likewise dominated by combinations in which both the drug and the cell line were absent from the pilot (Figure 6E), highlighting the value of expanding coverage of previously unmeasured perturbations and cellular contexts.

These gains translated into more efficient data collection. Among the compared strategies, scaling-law-guided sampling required the fewest additional cells to reach an information score of 0.1 for both models (Figure 6F). scaling-law-guided sampling required a mean of 133k additional cells for PRnet and 46.7k for STATE, compared with 208k and approximately 77k for Random, respectively. These correspond to reductions of 36.2% and 39.4% in added cells. For STATE, scaling-law-guided sampling improved mean differentially expressed gene precision relative to Random at each of the five evaluated budgets from 100k to 500k added cells (Figure 6G).

Finally, we assessed how well PRnet generalized to unseen drugs and cell lines after adding 100k, 200k, and 500k cells through scaling-law-guided sampling. At each budget, we evaluated the same 400 combinations of 20 drugs and 20 cell lines. Ten drugs and ten cell lines had appeared in pilot or online training by the first evaluation, while the remaining ten drugs and ten cell lines remained unseen throughout training. Crossing seen and unseen drugs with seen and unseen cell lines yielded four groups of 100 combinations each. Prediction errors decreased most clearly for cell lines included in training, whereas errors remained substantially higher for unseen cell lines even after 500k additional cells (Figure 6H). These results show how scaling-law-guided acquisition can improve the efficiency of training-data collection, while highlighting the remaining challenge of prediction in unobserved cellular contexts.

## DISCUSSION

As single-cell atlases expand across tissues, donors, and disease contexts, a central question is how much additional biology can be learned from collecting more data^2,58^. Our framework describes how cell number and molecular depth jointly shape the biological information recovered from single-cell data. Across the settings examined, scaling laws fitted to pilot data helped predict the gains from further sampling and identify lower-cost designs that preserve the information needed for a biological question. For virtual-cell models, this approach also guided the allocation of a fixed cell budget across drug–cell line combinations to improve prediction of perturbation responses.

For atlas and consortium efforts, scaling laws could help guide investment in additional cells, deeper measurements, or broader biological coverage^2,30^, complementing designs based on statistical power or reference-data downsampling^41,54^. Additional donors introduce variation and support population-level inference^3,41,52^, while the cellular states represented in training data influence generalization^59^. Another important question is when complementary assays, such as chromatin accessibility or spatial profiling, reveal information that cannot be recovered by collecting more RNA data alone. Extending scaling analyses to jointly vary the amount, depth, and pairing of these measurements could help guide the design of multimodal biological studies.

We found that information recovery approached a ceiling that depended on the biological target and representation. Here, we evaluated scaling with the number of cells and depth of RNA measurements, treating other modalities as targets rather than independently varying their sampling or measurement depth. The fitted information ceiling describes how much information a given representation can recover about a specific biological target for a particular measurement modality and sampled population. Changing the assay or model may shift this ceiling^38,60,61^. In our CD4^+^ T-cell activation analysis, information about pseudotime and gene coexpression networks approached saturation faster than clustering information as UMI depth increased (Figure 3B). These task-specific scaling patterns can help identify which biological questions would benefit most from deeper sequencing. The choice of representation method therefore remains important: better methods may extract more biological information from the same data, improve how information recovery scales with additional data, and raise the attainable information ceiling.

Data collection in perturbation screening is an ongoing effort to expand coverage of genes, treatments, and cellular contexts. Coordinated efforts such as the Impact of Genomic Variation on Function (IGVF) Consortium and the Molecular Phenotypes of Null Alleles in Cells (MorPhiC) Consortium are building systematic resources to map the effects of genomic perturbations across cellular contexts^62,63^. As these collections grow in successive batches, each round presents a choice about both how many cells to collect and which perturbations or cellular contexts to sample next. Our scaling theory helps weigh these sequential design choices by comparing the expected information gain from profiling new perturbations with that from sampling previously measured perturbations more deeply. This provides a basis for treating data collection and model development as a continuing, coordinated process. Applying this strategy prospectively to new experiments, and extending it to a broader range of perturbations and biological systems, could help prioritize perturbations and cellular contexts with the greatest potential for improving virtual-cell predictions.

Looking ahead, scaling laws could help guide the development of biological AI by identifying which additional measurements are most likely to improve its ability to answer biological questions. Multimodal models that connect cellular measurements with language already offer ways to query and interpret cellular data^17,18,64,65^. This broader direction is supported by models integrating histology and genomic profiles (for example, for cancer prognosis)^66^, combining electronic health records with images and clinical text^67^, and handling clinical language, imaging, and genomics within a shared model^68^. These advances suggest a path toward multimodal AI that connects molecular variation with tissue organization and clinical context. Scaling analyses could help determine how much data from each source, and how much matched data across sources, are needed for a specified biological or clinical task. This could guide investment in training datasets that support prediction and interpretation across these forms of information. Agentic systems for single-cell analysis and interpretation could offer a further opportunity^69–71^: future workflows could combine estimates of information gain with model predictions to propose the next experiment, evaluate its results, and update subsequent choices. Such a cycle could connect data collection and model development more closely, directing resources toward unresolved biological questions.

### Limitations of the Study

Neural scaling laws describe how predictive performance depends on training dataset size, model size, and computational resources, enabling compute-aware allocation between data and model capacity^22,23^. Our analysis focused on how cell number and measurement quality shape biological information recovery, without systematically varying model size or computational budget. Training objectives and biological priors can also influence model performance. For example, incorporating cell ontology into annotation losses can alter generalization without increasing model complexity^72^. Several model and training characteristics varied together across architectures, limiting our ability to attribute an observed plateau in information recovery to measurement quality, model capacity, or training alone. Jointly varying experimental resources, model capacity, and compute would help determine when better measurements, more training data, or a different learning procedure offer the greatest gain, a need also highlighted by analyses of measurement-noise and pretraining-data scaling^19,38^. Such a framework could extend established compute-aware scaling analyses^22,23^ to include the costs and noise properties of biological data acquisition.

## RESOURCE AVAILABILITY

### Lead contact

Requests for further information and resources should be directed to and will be fulfilled by the lead contact, Rong Ma.

### Data and code availability

All data analyzed in this study were obtained from publicly available datasets, including DOGMA-seq (GSE166188)^50^, COMBAT^51^, the CD4^+^ T-cell activation dataset^52^, scTab^53^, the systemic lupus erythematosus cohort^3^, K562 Perturb-seq^73^, and Tahoe-100M^55^. Dataset sources and preprocessing procedures are described in the STAR Methods.

The scScale R package for fitting scaling laws and extrapolating beyond observed data is available at https://github.com/ChesleaZ/scScale. Analysis code, processed results, and workflows for reproducing the manuscript figures are available at https://github.com/jingyuanhu01/scScale_manuscript.

## ACKNOWLEDGMENTS

This work was funded by [FUNDER] via grant [GRANT NO.]. The authors thank all members of the lab for their support.

## AUTHOR CONTRIBUTIONS

Conceptualization, S.Z., J.H., G.G., A.M.K. and R.M.; methodology, S.Z., J.H., G.G., A.M.K., and R.M.; investigation, S.Z., J.H., and R.M.; writing-–original draft, S.Z. and J.H.; writing-–review & editing, G.G., A.M.K. and R.M.; funding acquisition, A.M.K. and R.M.; supervision, A.M.K., and R.M.

## DECLARATION OF GENERATIVE AI AND AI-ASSISTED TECHNOLOGIES

During the preparation of this work, the authors used ChatGPT and Claude for editing and proofreading of manuscript text. The authors reviewed and edited all content and take full responsibility for its outputs.

## SUPPLEMENTAL INFORMATION

Document S1. Figures S1–S24 and Tables S1–S8. Document S2. Derivations of the scaling laws.

## STAR METHODS

### Method details

#### Overview of the framework

We first constructed input and biological-target representations and quantified their shared structure using an empirical information score based on canonical correlations. We then derived scaling laws for principal component analysis (PCA) representations under a paired spiked-matrix model using random matrix theory (RMT). To evaluate these laws across datasets and representation methods, we generated cell-number, molecular-depth, and batch-number series, computed information scores at each resource level, and fitted the corresponding scaling curves.

For optimal experimental design, we combined pilot-based information estimates with an empirical relationship between raw read pairs and unique molecular identifier (UMI) counts. We used these estimates to select cell numbers and sequencing depths, either to minimize the raw-read budget at specified information targets or to maximize predicted information within a fixed raw-read budget. We then developed an experiment-selection procedure that prioritizes perturbations by maximizing predicted information to guide the collection of perturbation-screen data for training virtual-cell models.

#### Representations and information scores

To quantify recovery of a biological target, we measured the shared structure between input and target representations across matched cells. We used an information score, which summarizes covariance-based through its subspace. At the population level, this score equals mutual information when the paired representations are jointly Gaussian.

Let *X* ∈ ℝ^*p*×*n*^ denote the noisy, normalized gene expression matrix of *p* genes in *n* cells, and let *Y* denote the latent biological factors capturing aspects of cellular identity or biological programs. Let 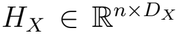 and 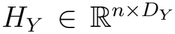 denote the input and target representations of *n* matched cells, with dimensions *D*_*X*_ and *D*_*Y*_, respectively. The input representation *H*_*X*_ is an embedding of *X*, whereas the target representation *H*_*Y*_ depends on the application (Table S5).

We center each representation by subtracting the mean of each coordinate across cells. Let *Q*_*X*_ and *Q*_*Y*_ be orthonormal bases for the resulting column spaces, with ranks *r*_*X*_ and *r*_*Y*_, respectively. The empirical canonical correlations are

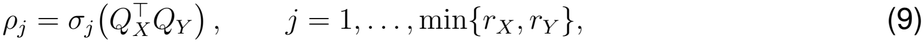

where *σ*_*j*_ denotes the *j*th singular value. We define the empirical information score as

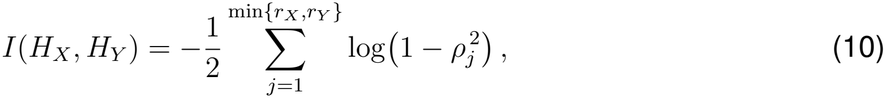

using natural logarithms, so that scores are reported in nats. The score is finite when all retained canonical correlations are strictly less than one.

This empirical score equals the mutual information of a Gaussian distribution with the same empirical covariance as the paired representations. For general representations, it measures covariance-based dependence rather than their full mutual information. It is invariant to invertible linear transformations within either representation.

### RMT model and phase transitions

We modeled the input measurements *X* ∈ ℝ^*p*×*n*^ of *p* features in *n* cells and the target measurements *Y* ^′^ ∈ ℝ^*p*_*Y*_×*n*^ in the same cells as noisy observations of a shared biological state *Y* ∈ ℝ^*n*×*r*^:

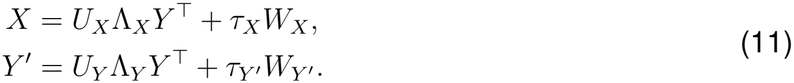

Here *U*_X_ ∈ ℝ^*p*×*r*^ and *U*_Y_ ∈ ℝ^*p*_*Y*_×*r*^ are feature loadings, Λ_*X*_ = diag(*λ*_*X*,1_, …, *λ*_*X,r*_) and Λ_*Y*_ = diag(*λ*_*Y*,1_, …, *λ*_*Y,r*_) are factor strengths, *W*_*X*_ and *W*_*Y′*_ are noise matrices, and *τ*_*X*_ and *τ*_*Y′*_ are noise levels. The factor and loading matrices were deterministic with orthonormal columns, and the biological factors were centered across cells. The noise matrices had independent Gaussian entries with mean zero and variance 1*/p* for *W*_*X*_ and 1*/p*_*Y*_ for *W*_*Y′*_, and were independent across modalities. The rank *r* was fixed as *n* → ∞ with *p/n* → *c*_*X*_ and *p*_*Y*_*/n* → *c*_*Y*_. Full normalization and asymptotic assumptions are specified in Document S2 (Section S1).

We retained the leading *r* principal components in each modality. In this model, *H*_*X*_ and *H*_*Y*_ are the PCA embeddings of *X* and *Y* ^′^, respectively, with rows corresponding to cells and columns to the retained principal components. In the absence of noise, both embeddings recover the shared biological factors *Y*, up to component scaling and orthogonal rotation. The recovery coefficient *θ*_*X,k*_ and *θ*_*Y,k*_, denotes the limiting squared alignment between an empirical PCA direction and its corresponding shared factor. This alignment is zero below a signal-strength threshold and positive above it, defining a Baik–Ben Arous–Péché (BBP)-type phase transition in PCA recovery^25^. Explicitly, the two recovery coefficients are

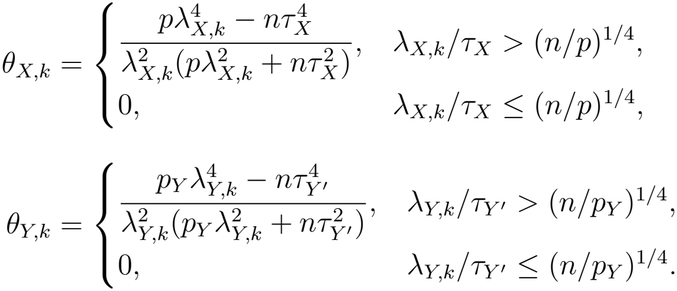

Under the stated assumptions, the Under the stated assumptions, the information score converges to

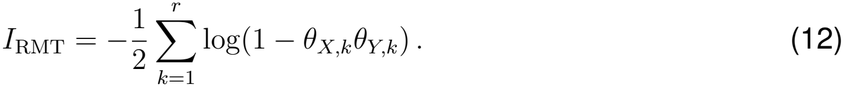

Thus, a shared factor contributes to the limiting score only when it is recoverable in both modalities, and its contribution depends on recovery in each.

The paired spiked model was used to derive the scaling laws. For categorical labels, such as cell types or cluster assignments, *H*_*Y*_ was the centered indicator matrix of the labels and was used without PCA. When the target representation perfectly captures the shared latent factors, *θ*_*Y,k*_ = 1, so Equation 12 reduces to 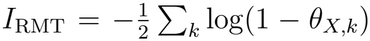 and only input recovery limits the score. For a measured modality, such as ADT abundance or chromatin accessibility, *H*_*Y*_ consisted of its leading principal components or LSI components, and both recovery coefficients apply.

### Signal-to-noise ratio in the RMT model

The recovery coefficients above depend on the strength of each biological factor relative to noise. To connect this dependence to experimental resources, we first express signal and noise on comparable scales and identify the signal-strength parameter governing PCA recovery.

For the centered low-rank signal matrix *S* = *U*_*X*_Λ_*X*_*Y* ^⊤^, the nonzero eigenvalues of *SS*^⊤^*/n* are 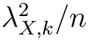 for *k* = 1, …, *r*. Dividing each eigenvalue by *p* gives the mean variance per feature contributed by factor *k*. We define the normalized signal amplitude *β*_k_ and the noise standard deviation *σ*_*X*_ by

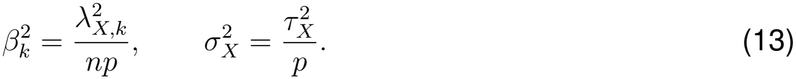

For cells sampled from the same population with a fixed feature set, *β*_*k*_ estimates the same population signal amplitude regardless of the number of cells sampled. The ratio *β*_*k*_*/σ*_*X*_ is a scale-free measure of signal strength relative to noise. At the matrix level, the signal has spectral norm *λ*_*X,k*_, and the spectral norm of the Gaussian noise has asymptotic scale 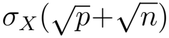. Their ratio is therefore

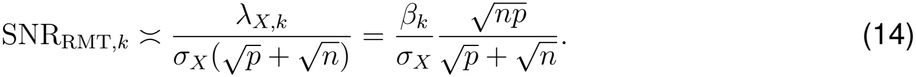

With the feature set and per-cell signal and noise levels held fixed, increasing the cell number *n* raises the predicted spectral SNR because the aspect ratio *p/n* decreases. The signal-strength parameter governing PCA recovery is

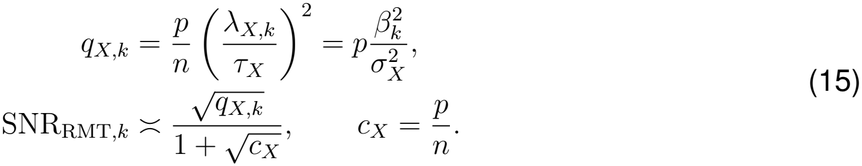

For a given aspect ratio *c*_*X*_, recovery depends on signal and noise through *q*_*X,k*_. In terms of *q*_*X,k*_, the recovery coefficient in Equation 5 is

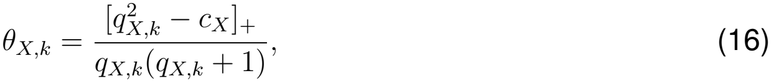

where [*x*]_+_ = max(*x*, 0), so factor *k* is recovered only when 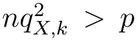. The same derivation applies to the target measurements *Y* ^′^, yielding *q*_*Y,k*_ and *θ*_*Y,k*_.

### Linking single-cell molecular sampling to the RMT model

To apply the RMT model to single-cell sequencing data, we next relate molecular sampling depth to the signal and noise parameters defined above. We use a Poisson sampling model to describe how increasing UMI depth changes biological signal strength relative to sampling noise.

For single-cell RNA data, let *C*_*ji*_(*U*) be the count for gene *j* in cell *i* at expected depth *U* UMIs per cell, and let *π*_*ji*_ be its relative expression, with ∑ _j_ *π*_*ji*_ = 1. Under Poisson molecular sampling,

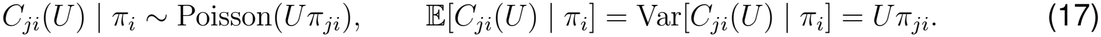

Because genes are not equally expressed, the effective number of genes is 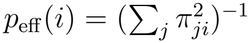. This equals *m* when expression is shared equally among *m* genes. Taking a stable characteristic value *p*_eff_ across cells and depths, the effective expression level per gene is *d*(*U*) = *U/p*_eff_. At fixed relative expression, expected counts scale with depth while their Poisson standard deviations scale with its square root. Under the spectral scaling assumptions in Document S2 (Section S4), a centered biological component has signal of order 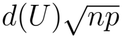 and sampling noise has spectral norm of order 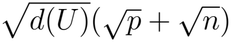. Thus, up to a factor-specific constant,

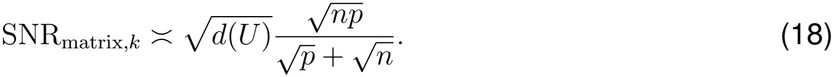

Matching this expression to equation (15) gives

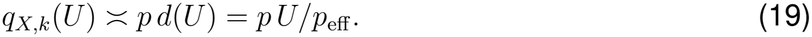

Thus, for fixed features, biological amplitudes, and effective gene number, molecular sampling motivates *q*_*X,k*_ proportional to sequencing depth. We allowed an empirical offset and used

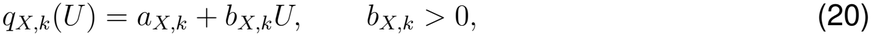

with *q*_*X,k*_(*U*) *>* 0 over the analyzed range. The derivation is provided in Document S2 (S4).

### Scaling laws for experimental resources

From Equation (12), we derived scaling laws that predict how biological information recovery varies with cell number *n* and molecular depth *U*. For RNA data, we measured *U* as the median number of UMIs per cell. The feature number *p*, retained rank *r*, and target recovery coefficients 0 ≤ *θ*_*Y,k*_ *<* 1 were held fixed. Input signal strength was described by *q*_*X,k*_ as defined in equation (15).

For cell-number scaling, sequencing depth was fixed and *q*_*X,k*_ *>* 0 was assumed independent of *n*. When all retained input factors were above their recovery thresholds,

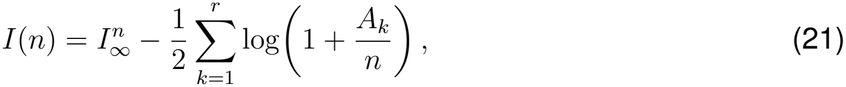

where *A*_*k*_ ≥ 0 controls the information loss due to finite cell number and 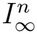 is the ceiling at the fixed sequencing depth. Increasing cell number improves the estimation of shared directions and reduces the gap to this ceiling, which remains dependent on sequencing depth. Merging the *r* terms into one effective term, with coefficient *C*_1_ and constant *A*_1_, gives equation (2).

For sequencing-depth scaling, *n* and *p* were fixed, with *c*_*X*_ = *p/n*, and input signal strength followed the affine-depth parameterization in equation (20) over the depth range considered. Above all retained input recovery thresholds,

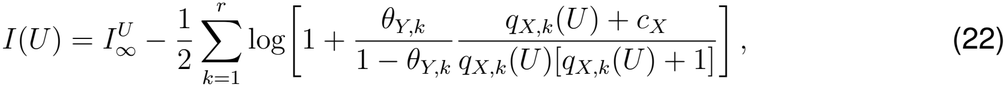

where 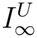 is the ceiling for perfect input recovery, determined by the target recovery coefficients. The prediction is nondecreasing with depth and approaches this ceiling in the formal limit *U* → ∞ under the affine-depth model. With one effective component and *q*_*X*_ ≫ max(1, *c*_*X*_), equation (22) reduces to equation (3), with *D* = *a*_*X*_*/b*_*X*_ and *A*_2_ = *θ*_*Y*_ */*[(1 − *θ*_*Y*_)*b*_*X*_].

Joint predictions additionally assumed that *a*_*X,k*_ and *b*_*X,k*_ were independent of cell number. For each factor, the input recovery threshold is *nq*_*X,k*_(*U*)^2^ *> p*. We obtained *I*(*n, U*) by evaluating equation (12) with the resource-dependent recovery coefficients.

### Scaling laws for pretraining resources

We extended the paired spiked-matrix model to a training dataset *A* and an independent test dataset *B*. Training inputs *X*_*A*_ and test inputs *X*_*B*_ shared the population gene-loading directions *U*_*X*_, but had separate cell factors, signal strengths, and noise levels. Paired test measurements *X*_*B*_ and 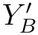shared the test cell factors *Y*_*B*_. Specifically, we used

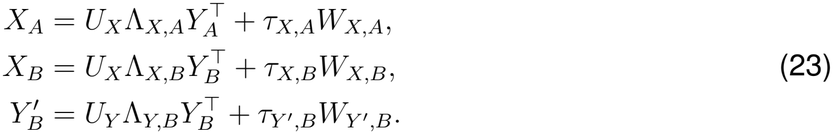

The noise matrices are mutually independent, with the Gaussian normalization as above. We estimated PCA loading directions using *X*_*A*_ alone and generated test representations as 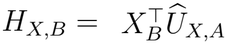, while keeping the target representation *H*_*Y,B*_ fixed across training designs.

Let *η*_*A,k*_ denote the limiting squared alignment between the learned and population gene directions, and let *q*_*X,B,k*_ denote the test-input signal-strength parameter defined using the same normalization as above. The limiting Gaussian information score was

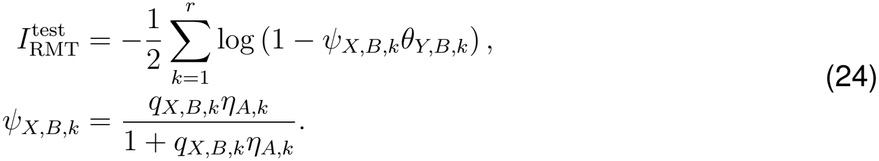

Here, *ψ*_*X,B,k*_ describes recovery of the test cell factor, and *θ*_*Y,B,k*_ is the fixed target recovery coefficient. When training and test signal strengths and aspect ratios match, *ψ*_*X,B,k*_ = *θ*_*X,B,k*_.

For training cell-number scaling, per-cell input quality and the test dataset were held fixed. When training and test input strengths matched in each retained direction, the cell-number law described above was recovered. For training-depth scaling, training cell number and the test dataset were held fixed, and training input strength followed the affine-depth parameterization described above. Increasing training depth improved estimation of the gene directions, but the information ceiling remained constrained by test-input noise and target recovery. The full curve therefore differed from the measurement-depth law, while retaining an inverse-depth deficit at large depth for nonzero shared signals. The proofs are provided in Document S2 (S7).

### Batch effects and signal coupling

We modeled technical batch effects as additive covariate effects and removed them by least-squares residualization, *X*_corr_ = *XM*_*G*_, where *M*_*G*_ projects onto the space orthogonal to the technical covariates in *G*. Donor or condition variables defining the biological target were excluded from *G*. Correction can also remove biological variation aligned with these covariates. Let *h*_*k*_(*G*) denote the fraction of the squared magnitude of shared factor *k* retained after correction. Assuming that the residualized factors remain orthogonal, the predicted information relative to the original target is

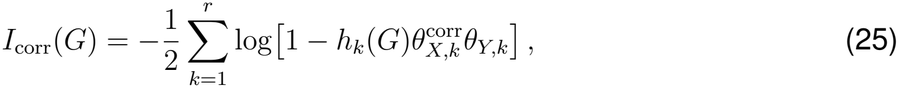

where 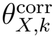 measures PCA recovery of the retained direction, with fully removed factors assigned zero recovery. Information recovery therefore depends on both the biological signal retained and its recovery from noisy measurements.

To isolate dependence on technical batch number, we fixed cell number, feature number, sequencing depth, and biological signal strengths. For balanced batches, we assumed that the fraction of signal retained after correction, *h*_*k*_, decreases at the same rate for all biological factors as the number of batches increases (Document S2, Section S5.3). When all corrected input factors remain above their recovery thresholds,

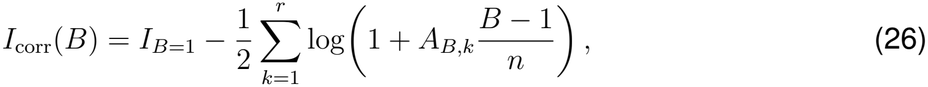

where *I*_*B*=1_ is the corresponding prediction without technical batch effects and *A*_*B,k*_ ≥ 0 controls the loss associated with correction. The prediction is nonincreasing with technical batch number within this regime. Merging the *r* terms into one at fixed *n* gives equation (4), where *A*_3_ absorbs the factor 1*/n*. This law assumes that batches overlap equally in biological composition, which balanced batch sizes alone do not guarantee^32^.

We combined this correction model with the joint cell-number and sequencing-depth model to obtain *I*_corr_(*n, U, B*). For *B* = 1, no batch covariates are removed, and the prediction reduces to the model without batch correction.

### Comparison with the Gaussian-channel model

Gowri et al.^38^ described information recovery under measurement noise using a Gaussian-channel model. Our RMT formulation additionally accounts for the estimation of shared directions from high-dimensional data. For a single shared factor without batch correction, the limiting information expressions coincide, in the same information units, under the identification

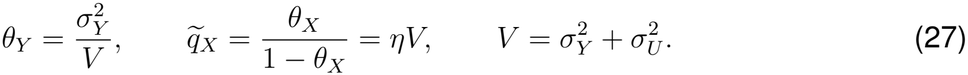

Here, *η* is the Gaussian-channel parameter, and 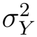 and 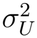 are the signal and intrinsic-noise variances in that model. Agreement of the UMI-depth curves additionally requires 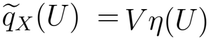 over the depth range considered. Under the direct identification *q*_*X*_ = *ηV*, the Gaussian-channel expression is recovered as *c*_*X*_ → 0^+^. The proofs are provided in Document S2 (S6).

### Fitting RMT scaling laws

We fitted the cell-number, UMI-depth, and batch-number scaling laws independently by least squares using scScale. UMI-depth and cell-number fits used inverse-variance weights when replicate variances were available; batch-number fits assigned equal weight to each replicate. For each representation method and biological target, we estimated the free parameters from the observed information scores using

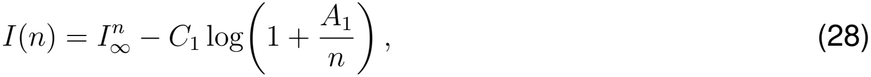

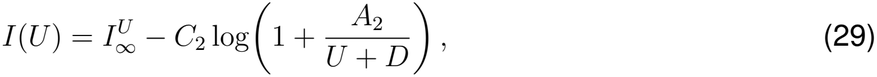

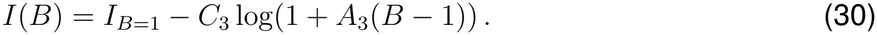

The free parameters for each law were:

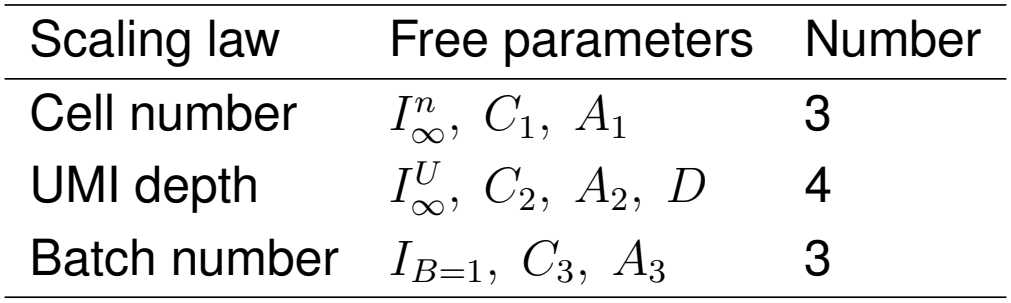

We constrained *A*_1_, *A*_2_, *A*_3_ *>* 0, *C*_1_, *C*_2_, *C*_3_ ≥ 0, and *D* ≥ 0, with *U* + *D >* 0. The information ceilings and single-batch reference were fitted intercepts without an imposed upper bound.

For batch-number scaling, we applied linear batch correction to the RNA representations. For each representation coordinate, regressing on categorical batch indicators and retaining the residuals is equivalent to subtracting the within-batch mean. We implemented this correction by batch-wise centering, then calculated information scores from the corrected representations.

For UMI-depth and cell-number fitting, we averaged scores at each distinct measured resource value. When replicate variances were available at all values, weights were 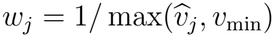, where 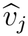 is the estimated variance of the replicate mean. The variance floor was 5% of the median positive variance, bounded below by machine precision. Otherwise, resource values received equal weight.

For cell-number fitting, we searched over *A*_1_ on a logarithmic grid; at each candidate value, weighted linear regression estimated 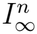 and *C*_1_. For batch-number fitting, we similarly searched over *A*_3_ and estimated *I*_*B*=1_ and *C*_3_ by weighted linear regression. We refined local minima of both grid searches. For UMI-depth fitting, we jointly optimized *A*_2_ and *D* numerically from 30 starting values; at each candidate pair, weighted linear regression estimated *I*_∞_^*U*^ and *C*_2_. In each regression, the coefficient *C*_*i*_ was constrained to be nonnegative. Batch-level means were weighted by their replicate counts, giving the same parameter estimates as equal-weight fitting of individual replicates. For each law, we retained the solution with the smallest weighted sum of squared residuals.

### Datasets and preprocessing

All analyses used publicly available single-cell datasets. We used DOGMA-seq measurements from control and stimulated human peripheral blood mononuclear cells (GSE166188)^50^ to evaluate RNA representations against matched protein abundance, chromatin accessibility, cell type, and stimulation state. We pretrained the single-cell foundation models on the scTab dataset^53^, derived from the May 15, 2023 release of the CZ CELLxGENE Census^74^. In our analysis, single-cell expression profiles were paired with reference text. We then evaluated the pretrained representations on DOGMA-seq, which was not used in pretraining. For batch-number scaling, we used paired RNA and protein measurements from the COMBAT cohort^51^, treating each participant as a batch.

Using the CD4^+^ T-cell activation dataset^52^, we examined how global RNA information relates to task-specific information for cell clustering, pseudotime ordering, and gene coexpression networks across UMI depths.

We evaluated two applications of scaling laws to experimental design. In the systemic lupus erythematosus (SLE) cohort of Perez et al.^3^, we identified the combination of cells per donor and sequencing depth that minimized total cell preparation and sequencing costs while meeting prespecified information retention requirements. In Tahoe-100M^55^, we tested whether scaling-law-guided sampling improved the accuracy of virtual-cell models in predicting drug responses compared with other sampling strategies under the same cell budget.

### Representation benchmark and resource scaling

We evaluated 30 representation methods (Table S1) using DOGMA-seq RNA measurements, with matched ADT, chromatin accessibility, cell type, and stimulation state as biological targets. For each method, we used its default preprocessing settings and retained its default embedding dimension. For example, UMAP produced a two-dimensional embedding and scVI produced a ten-dimensional embedding. RNA counts were subsampled at 10 depth fractions (0.01, 0.02, 0.05, 0.1, 0.2, 0.35, 0.5, 0.7, 0.85, and 1), with five replicates per reduced depth and one full-depth reference, yielding 1,380 representation matrices. Cell-number scaling used nested subsamples of 250–16,500 cells with 50 replicates per level; full-depth representations were reused rather than retrained for each cell-number subsample. Information was evaluated against fixed target representations, using the scoring dimensions in Table S1. For COMBAT, we defined participants as batches and sampled cells approximately evenly across participants, varying cell number at fixed participant count or participant count at 10,000 total cells. The fixed-cell analysis used one biological sample per participant from 109 eligible participants, 11 participant-count levels spanning 4–100, and 10 replicates per level. We fitted the RMT scaling laws to the mean information score across replicates at each resource level and assessed goodness of fit using the coefficient of determination (*R*^2^) across resource levels. Exact preprocessing, method settings, resource grids, and method-specific exclusions are provided in the accompanying code and configuration files.

## Information recovery in T-cell activation analyses

We used the CD4^+^ T-cell activation dataset of Soskic and Cano-Gamez et al.^52^ to relate information recovery to biological analysis outcomes. RNA UMIs were subsampled at fixed cell number, and RNA, clustering, pseudotime, and gene coexpression representations were compared with their corresponding full-depth references using the information score described below. We fitted the depth-scaling law to global and task-specific information scores to estimate their information ceilings, *I*_∞_, and used fractions of the full-depth reference value, *I*^∗^, to display biological recovery at comparable global information levels. Gene recovery was evaluated by the frequency with which subsamples detected differential-expression signals identified in the full-depth reference; selected gene sets were evaluated for their detection across global information levels. Each task was converted to a fixed-dimension representation, and the same construction was applied to subsampled and full-depth data (Table S5). Network scores were computed across genes rather than cells. Remaining preprocessing, subsampling settings, and gene and gene-set detection criteria are specified in the accompanying analysis code.

### Pretraining scaling analysis

We pretrained Geneformer, scGPT, and scVI on cells sampled from scTab^53^ and evaluated their representations on held-out DOGMA-seq cells. In the cell-number series, we varied the number of pretraining cells across 14 scales from 2,220 to 12.8 million without subsampling UMIs (Table S2). In the depth series, we started with the same 222,000 cells per seed and used binomial thinning to retain 2.5%, 5%, 10%, 20%, 40%, or 70% of UMIs in expectation, with the original counts as the full-depth reference. For each encoder checkpoint, we computed RNA representations for the same DOGMA-seq cells and measured their information scores against four fixed targets: protein abundance, chromatin accessibility, cell type, and stimulation state.

For the cell-to-text analysis, Geneformer, scGPT, and scVI^75–77^ were each paired with five language models (Table S2). Cell-number analyses varied the pretraining cell number while fixing each encoder’s architecture, downstream data, and questions. Three pretraining-subsampling seeds were retained at each scale. We evaluated cell-to-text performance across these 42 cell-number checkpoints. Checkpoint counts, pretraining scales, and downstream sample sizes are listed in Table S2.

All model pairs used the same 8,000 training, 5,000 validation, and 10,000 test cells. Cells overlapping the largest pretraining datasets by cell identifier or exact expression profile were excluded. Downstream splits were disjoint at the collection–donor level. For evaluation, we requested a single description specifying the cell type, tissue of origin, and sample disease annotation for each test cell.

### Cell-to-text training

The cell-to-text pipeline comprised three stages (Figure 4A). First, we pretrained three cell encoders (Geneformer, scGPT, and scVI)^75–77^ as described above. Second, we trained a cell-to-text adapter to align each encoder’s representations with reference descriptions embedded by BioBERT^78^. Third, we trained a chat adapter and fine-tuned the language model using low-rank adaptation (LoRA)^79^ to generate text from the aligned cell representations. We paired each encoder with five language models (Mistral 7B Instruct v0.2, Qwen3.8-27B, gpt-oss-20b, Llama 4 Scout, and Phi-4), yielding 15 model pairs (Table S2).

### Training data and encoder checkpoints

All 15 pairs shared the same 8,000 training, 5,000 validation, and 10,000 test cells. We excluded cells that matched a pretraining cell by identifier or exact expression profile and kept each collection–donor combination in a single split. The cell-to-text scaling analysis used 42 checkpoints per encoder, corresponding to 14 pretraining dataset sizes and three subsampling seeds per size (Table S3).

### Cell-to-text alignment with BioBERT

Following CellWhisperer^80^, we aligned cell and text representations using contrastive learning. Each training cell had one reference description containing its cell type, tissue of origin, sample disease annotation, donor developmental stage, donor sex, and sequencing assay. We averaged BioBERT embeddings across non-special tokens to obtain one text embedding per description. The corresponding cell representation was the mean gene token embedding for Geneformer, the CLS token embedding for scGPT, or the posterior mean for scVI.

For each encoder checkpoint, a separate adapter mapped cell representations into the BioBERT embedding space. The cell encoder and BioBERT remained frozen. The adapter used layer normalization, GELU activation, and *L*_2_ normalization of its output. A symmetric multi-positive contrastive loss treated cells with identical descriptions as positive matches. The adapter with the lowest validation retrieval negative log-likelihood was shared across all five language models. **Text generation with LoRA** For each model pair, we trained a single generator using precomputed aligned cell representations from multiple encoder checkpoints. A chat adapter with GELU activation converted each representation into eight continuous tokens. The language model received these tokens alongside a question formatted with its native tokenizer and chat template. For each training example, we sampled an encoder checkpoint and a cell independently and uniformly, then randomly selected one of seven tasks for that cell. Six tasks asked for the cell type, tissue of origin, sample disease annotation, a cell description, the five most abundant genes, or the three highest-scoring Reactome gene sets. The seventh paired a cell-type question with a follow-up question about tissue of origin. We computed cross-entropy loss only over tokens in the reference answer.

The first 200 updates trained only the chat adapter. The next 1,800 updates jointly trained the chat adapter and rank-8 LoRA weights in the language model’s attention layers. All other parameters remained frozen. For each model pair, we selected the generator checkpoint with the lowest validation loss averaged across encoder checkpoints on a fixed subset of validation cells.

### Cell-to-text generation and evaluation

For each combination of cellular encoder and language model, we generated descriptions for the same 10,000 held-out cells at each pretraining scale and subsampling seed. We used a fixed prompt requesting a single sentence specifying the annotated cell type, tissue of origin, and sample disease annotation. Reference descriptions were constructed from the corresponding metadata using the same sentence template. The selected generator parameters were held fixed across pretraining scales.

We embedded generated and reference descriptions using all-MiniLM-L6-v2, a frozen sentence encoder independent of the five language models tested. For each pretraining seed, we computed the information score between the two sets of embeddings using the first 12 principal components of each (Equation 10). We then fitted the cell-number scaling law to these scores. For scGPT paired with each language model, we evaluated the accuracy of annotations extracted from the generated descriptions. We calculated balanced accuracy as mean recall across classes separately for cell type (160 classes), tissue of origin (137), and sample disease annotation (43). Missing or unrecognized predictions counted as incorrect.

### Optimal experimental design

To minimize experimental cost while retaining biological information, our optimal design framework varied cell number and sequencing depth within pilot datasets and fitted the RMT resource model to the resulting empirical information scores. Global targets captured biological structure across all analyzed cells, whereas local targets focused on prespecified cell populations or functional programs. For example, in paired RNA–protein data, global information measures shared structure across all cell types, whereas local information measures this structure within a selected cell type. Including local targets helps protect signals that may be poorly recovered despite high global recovery. Feature sets, biological targets, and scoring rules were held fixed across designs.

Let *s* denote the number of cells per donor and *R* the number of raw gene expression (GEX) read pairs per cell. Using molecule-level read counts from Cell Ranger outputs generated from pilot FASTQ files, we estimated UMI recovery across read depths while keeping the full depth QC cell set fixed. We fitted a Michaelis–Menten saturation model^61^,

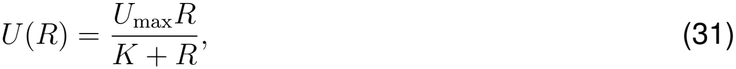

where *U*_max_ is the asymptotic UMI yield and *K* is the read depth at half-maximal recovery. This study-specific calibration converts read depth to the UMI depth used in the RMT model.

For each global or local target *t* ∈ *T*, we defined predicted information retention as 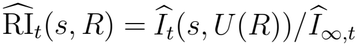. The denominator is the theoretical information ceiling under ideal input recovery without batch loss, distinct from information measured in the finite full dataset.

For the 256 donors in the SLE cohort, the total cost of cell preparation and sequencing was

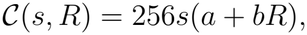

where *a* is the preparation cost per effective cell and *b* is the sequencing cost per GEX read pair. Let *D* denote the set of feasible designs given cell availability and supported sequencing depths. We selected the least expensive design that met the prespecified retention threshold *τ*_t_ for every target,

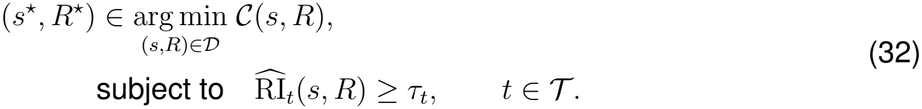

Selected designs were evaluated retrospectively on the complete study data rather than on samples held out from model fitting, and designs were not retuned against evaluation results. Each design was compared with the corresponding full data reference, and endpoint definitions were held fixed across designs.

### Minimum budget design in SLE

We applied minimum budget design (Equation 32) to the SLE cohort of Perez et al.^3^, selecting cells per donor and sequencing depth with the donor cohort fixed. The analysis included 256 donors of Asian or European ancestry (158 SLE and 98 healthy; Table S4). Models were fitted to 78 pilot donors (39 SLE and 39 healthy) chosen to span cell number, sequencing depth, and donor characteristics, without using expression data or downstream results.

After adjusting both donor-level RNA representations and disease status (SLE or healthy) for ancestry, sex, age, and processing cohort, we estimated the information shared between them as 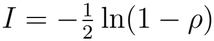, where *ρ* is the squared regularized multiple correlation.

The global representation comprised donor means of 39 RNA factors across all cells. Each local representation combined the cell population’s frequency with its mean RNA factor scores per donor. We estimated information ceilings by nested cross-validation across pilot donors at full depth and required at least 75% retention globally and 60% for each of three populations (Table S4B). Fitting Equation 31 to eight libraries yielded *U*_max_ = 3,830.5 UMIs per cell and *K* = 6,426.4 read pairs per cell.

Reference preparation and sequencing costs based on scPower^41^ were *a* = 0.05519267 USD per effective cell and *b* = 4.04771863 × 10^−6^ USD per GEX read pair in the joint cost function. These full-utilization allocations used the 2021 average exchange rate of USD 1.1827 per EUR and excluded pilot expenditure and common fixed costs.

We minimized joint cost subject to the predicted retention requirements within the depth-search range of 250–2,657.9 UMIs per cell. At the same planned cost, the depth-prioritized design maximized sequencing depth and the cell-number-prioritized design maximized cells per donor within these bounds. Neither design imposed the information retention requirements.

Each donor contributed up to 871 cells sampled without replacement, followed by binomial thinning of UMI counts. All 256 donors were retained. In each repeat, 76–80 donors had insufficient molecular depth to reach the target of the scaling-law-guided design. For these donors, we retained all available UMI counts in the sampled cells. We repeated cell subsampling and UMI thinning 20 times for each of the three designs compared in Figure 5D and three times for each combination of information-retention requirements. Figures 5E–G show results from the first sampling repeat.

For each donor, we averaged gene expression *z* scores from classical monocyte pseudobulk profiles within the Up-Pan and Up-Monocyte IFN gene sets of Perez et al.^3^, using pilot donors for standardization. Within each ancestry group, we compared cell abundances and IFN scores between SLE and healthy donors using weighted least squares adjusted for sex, age, and processing cohort composition. We pooled effects by inverse variance weighting using HC3 robust standard errors. Among SLE donors, we pooled ancestry-specific correlations between IFN scores and naive CD4 T-cell abundance using Fisher’s *z* transformation, weighting each group by its number of SLE donors minus three.

We retested SLE associations reported by Perez et al.^3^ using edgeR on donor pseudobulk profiles by cell type and ancestry, adjusting for age and processing cohort composition. Of these, 502 met both thresholds in the full dataset (FDR *<* 0.05 and |log_2_ FC| *>* 0.5). Recovery required meeting both thresholds with the same direction of change.

Figure 5D compares each design with the full dataset. We normalized the RMSE of the 502 log fold changes by their root mean square in the full dataset. For IFN effects and correlations, we averaged absolute errors across the two modules, keeping donor precision weights fixed at full-data values for effect estimates. Information deviation was the mean absolute percentage difference from the full dataset across the four observed information scores.

### Optimal perturbation screening design for virtual cell training

In Tahoe-100M, we defined the candidate set of cell-line–drug combinations as Π = *C* × *D*, where *C* and *D* are the sets of cell lines and drugs. Each combination *π* = (*c, d*) ∈ Π defines a target distribution of cells from line *c* treated with drug *d*. Let *n*_*cd*_ be the number of cells already sampled from this distribution and *b* the number to be added. For the scaling-law marginal gain d*I/*d*N* = *C*(*π*)*A/*[*N* (*N* + *A*)], the finite gain from adding *b* cells is

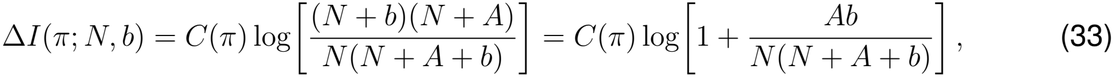

where *N* is the total cell count. Acquisition asks for the value of adding cells from a target distribution; the total dataset size does not describe how well that distribution has been sampled. We therefore used the effective count *n*_*cd*_ + *s*, where *s* represents information transferred from other combinations in cell units. Motivated by the finite-gain form above, we modeled the gain for the target distribution as

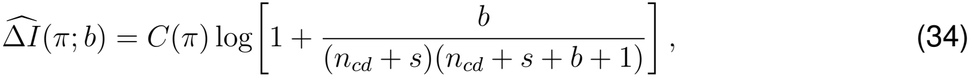

The fit to the observed information gains is shown in Fig. S21. Holding the amplitude fixed over the proposed batch, we modeled its log-scaled dependence on the numbers of cells already sampled for the cell line and drug, and their similarity to the pilot, as:

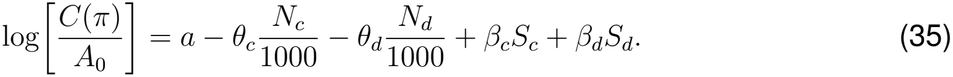

Here *N*_*c*_ and *N*_*d*_ are the total numbers of sampled cells from cell line *c* and under drug *d*, respectively. Using virtual-cell embeddings, *S*_*c*_ and *S*_*d*_ are the minimum cosine similarities to the pilot cell lines and drugs, respectively. Similarities remained fixed during acquisition.

We fitted the parameters in stages. First, to capture the common scaling pattern with an emphasis on early information gain, we estimated *s* from the first ten increments of new-line/new-drug trajectories and used the median estimate across pilot initializations. Next, we estimated *θ*_*c*_ and *θ*_*d*_ to capture differences in information gain between new and previously sampled cell lines and drugs. We fitted *θ*_*c*_ from new-versus-old cell-line contrasts with new drugs, followed by *θ*_*d*_ from new-versus-old drug contrasts within both cell-line groups. Finally, holding the preceding parameters fixed, we jointly fitted *a, β*_*c*_ and *β*_*d*_ to the ratio of observed cumulative gain to the gain predicted before the similarity correction, using squared error without regularization or sign constraints. This fit excluded old-line/old-drug trajectories. Fits gave each pilot initialization and group equal total weight. The fitted parameters were *s* = 239.38, *A*_0_ = 5.23359, *a* = 0.359115, *θ*_*c*_ = 0.0289532, *θ*_*d*_ = 0.0526008, *β*_*c*_ = −0.541082 and *β*_*d*_ = −0.396136.

All sampling strategies used the same catalog of 4,788 candidate batches and a budget of 500k additional cells. Each batch contained 1k–5k cells from one or more drug–cell line pairs, with at least 250 cells per pair. The same pair could contribute to multiple batches, but each cell could be acquired only once.

For scaling-law-guided sampling, we planned the full acquisition sequence before online training. We calculated the predicted information gain for each candidate batch by summing the gains across its drug–cell line pairs. At each step, we selected the feasible batch with the highest predicted gain per cell and updated *N*_*c*_, *N*_*d*_, and *n*_*cd*_ before rescoring the remaining batches. Once the sequence reached 500k cells, we refined it through 30,000 iterations of local search to maximize cumulative predicted information gain. For each virtual-cell model, all sampling strategies started online training from the same pilot-trained checkpoint. After each batch, we updated the model using newly acquired cells together with previously sampled cells and controls.

### Data partitioning for virtual-cell training

We used a panel of 44 cell lines and 94 drug names from Tahoe-100M plate 6, with a pilot comprising 4 cell lines and 36 drugs. After excluding the evaluation cells, we randomly assigned half of the available cells within each pilot pair (rounding down) to initial training. The online training pool included the remaining cells from the pilot pairs and eligible cells from other drug–cell line pairs. No cell was shared across pilot training, online acquisition, and evaluation. Within-pair acquisition orders were fixed and shared across sampling strategies.

We additionally used 750 query control cells from each of the 44 cell lines. Training controls were restricted to cell lines available during training. Controls from unseen cell lines were supplied only at evaluation.

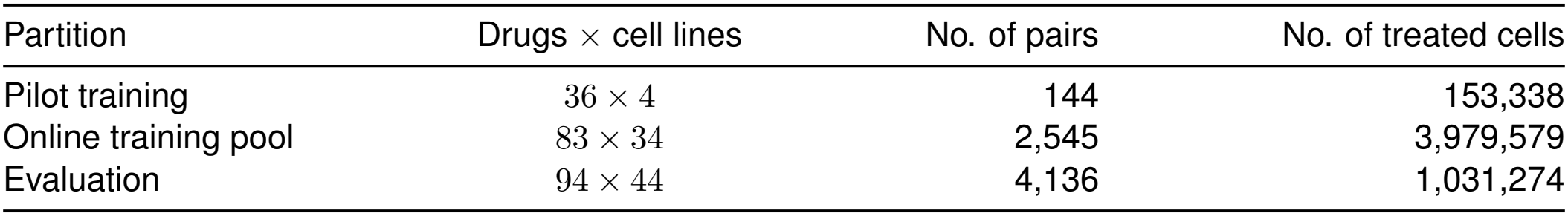

| Partition | Drugs × cell lines | No. of pairs | No. of treated cells |
|---|---|---|---|
| Pilot training | 36 × 4 | 144 | 153,338 |
| Online training pool | 83 × 34 | 2,545 | 3,979,579 |
| Evaluation | 94 × 44 | 4,136 | 1,031,274 |

### Training the virtual cell model

We trained PRnet on 1,977 genes using its Gaussian negative log-likelihood objective, with 384 treated and 128 control examples per pilot-training update. Pilot training used Adam with learning rate 10^−3^ for ten epochs and 10^−4^ thereafter, stopping at epoch 100 under a training-loss and training-RMSE plateau criterion, without held-out checkpoint selection. STATE predicted the same gene panel using an energy-distance objective. All 4 acquisition methods started from the same model and optimizer checkpoint within each architecture, with matched initial training random-number states within each seed.

Each acquisition added 1k–5k unused cells and received 80 updates per 1k cells at a constant learning rate of 10^−4^. PRnet updates used 128 new, 256 previously acquired and 128 control cells. STATE updates used 2 new, 4 previously acquired and 2 control sets of 128 cells. We compared scaling-law-guided sampling with three baselines across three random seeds using the same cell pools, training protocol, and evaluation criteria. Random sampling selected uniformly among feasible batches. We adapted BADGE^57,81^ for regression by applying *D*^2^ sampling to projected response features. Our implementation of IterPert^56^ prioritized drug–cell line pairs dissimilar to those already sampled, using fixed control, chemical, and predicted-response features.

After every completed batch, we evaluated the same held-out reference cells across 4,136 measured pairs, retaining low-cell-count pairs. Existing evaluation cells were preserved, and up to 250 measured cells were assigned to previously omitted pairs. For each pair, we computed the information score from the Pearson correlation between predicted and observed mean expression responses relative to matched controls. We used 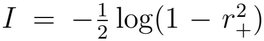 with *r*_+_ = max(0, min(*r*, 1 − 10^−12^)). We averaged this score equally across valid pairs and reported the absolute score in Figure 6B and gain relative to the shared pilot baseline in Figure 6D. Evaluation cells were excluded from predictor training and acquisition.

## SUPPLEMENTAL INFORMATION

**Figure S1.**
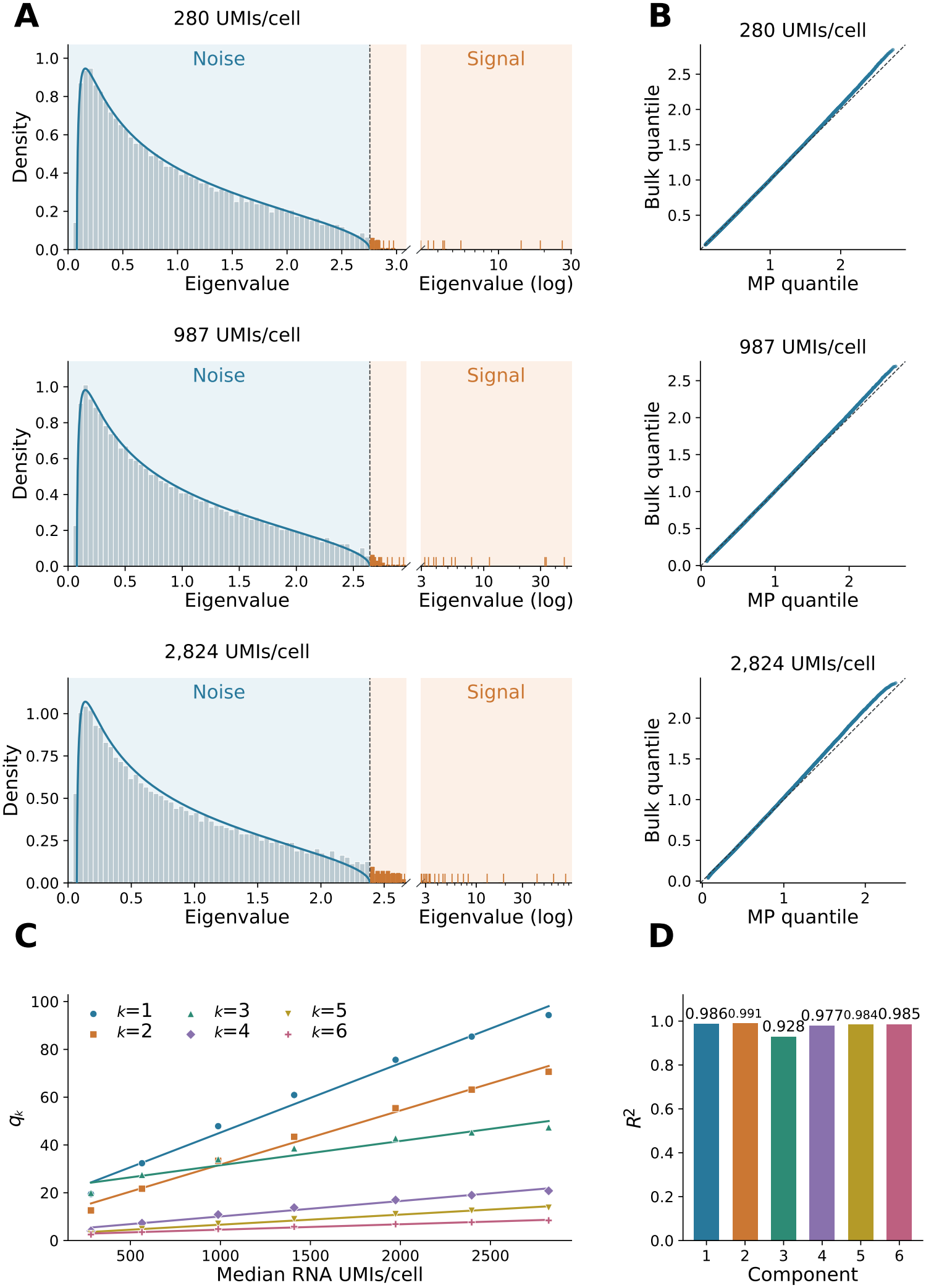
Empirical support for the RMT model in single-cell RNA data. RNA measurements from one COMBAT donor were subsampled to 4,000 cells and analyzed across sequencing depths. **(A)** Eigenvalue distributions at median depths of 280, 987, and 2,824 RNA UMIs per cell. Blue curves show the Marchenko–Pastur (MP) distributions, and dashed vertical lines mark their upper edges. Orange marks indicate eigenvalues above these edges. Broken axes show the bulk on a linear scale and larger eigenvalues on a logarithmic scale. **(B)** Quantile–quantile plots comparing the empirical spectral bulk with the corresponding MP distributions; dashed lines indicate equality. **(C)** Estimated signal-to-noise ratios *q*_*k*_ across RNA UMI depths for the first six principal components defined at full depth. Points show mean estimates and lines show linear fits. **(D)** Coefficients of determination (*R*^2^) for the fits in (C).

**Figure S2.**
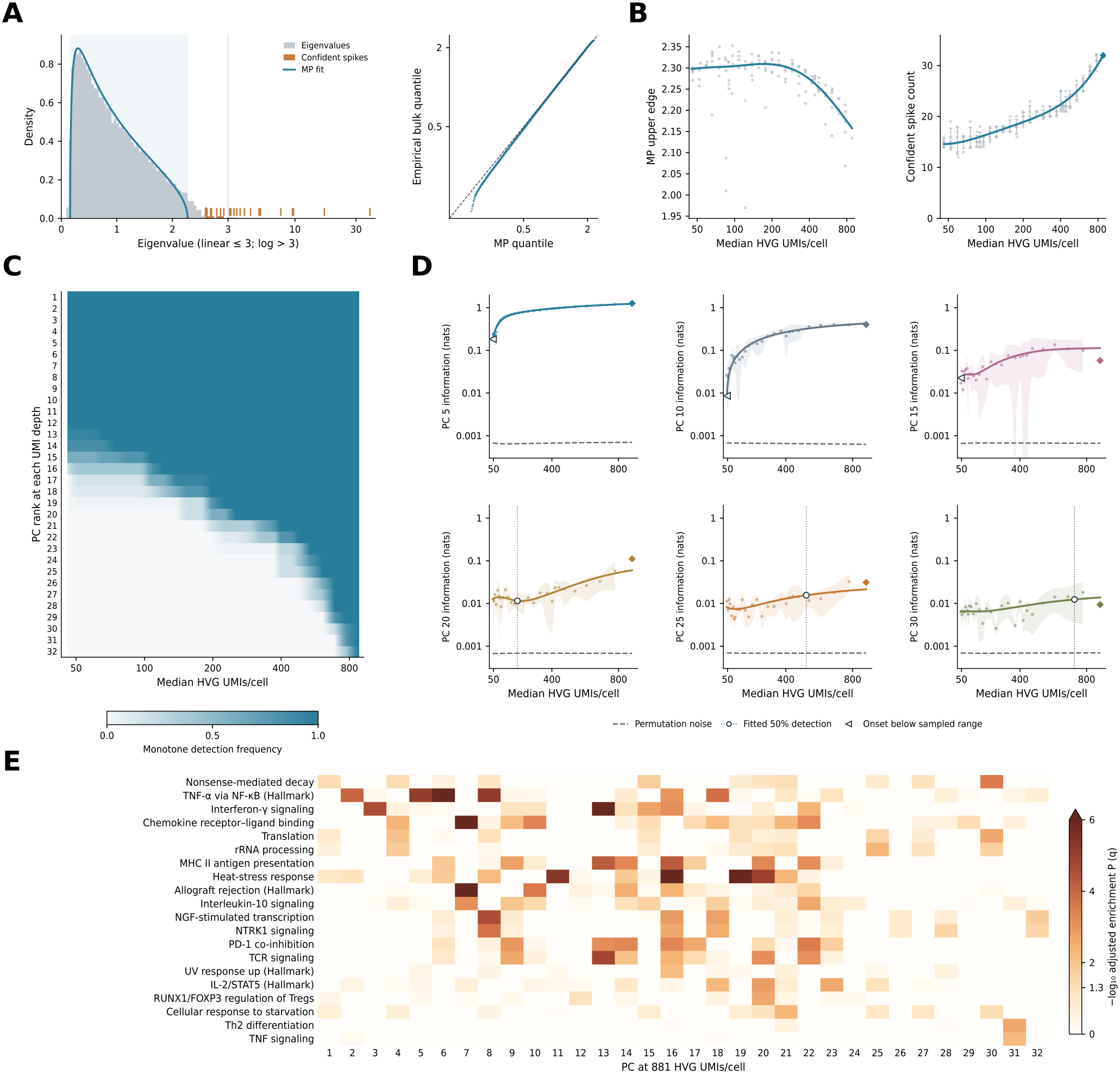
BBP phase transitions and information recovery in T cells. Analysis uses 5,868 cells and 2,000 highly variable genes. **(A)** Marchenko–Pastur (MP) fit and bulk Q–Q plot at 400 target UMIs/cell; orange indicates confident spikes. **(B)** Smoothed MP edge and monotone spike count. **(C)** Fitted detection frequency for PCs 1–32. **(D)** PC information relative to the full-depth RNA reference; open circles mark fitted 50% spectral-detection depths. **(E)** Pathway enrichment among PC-loading genes, shown as − log_10_(BH-adjusted *P*).

**Figure S3.**
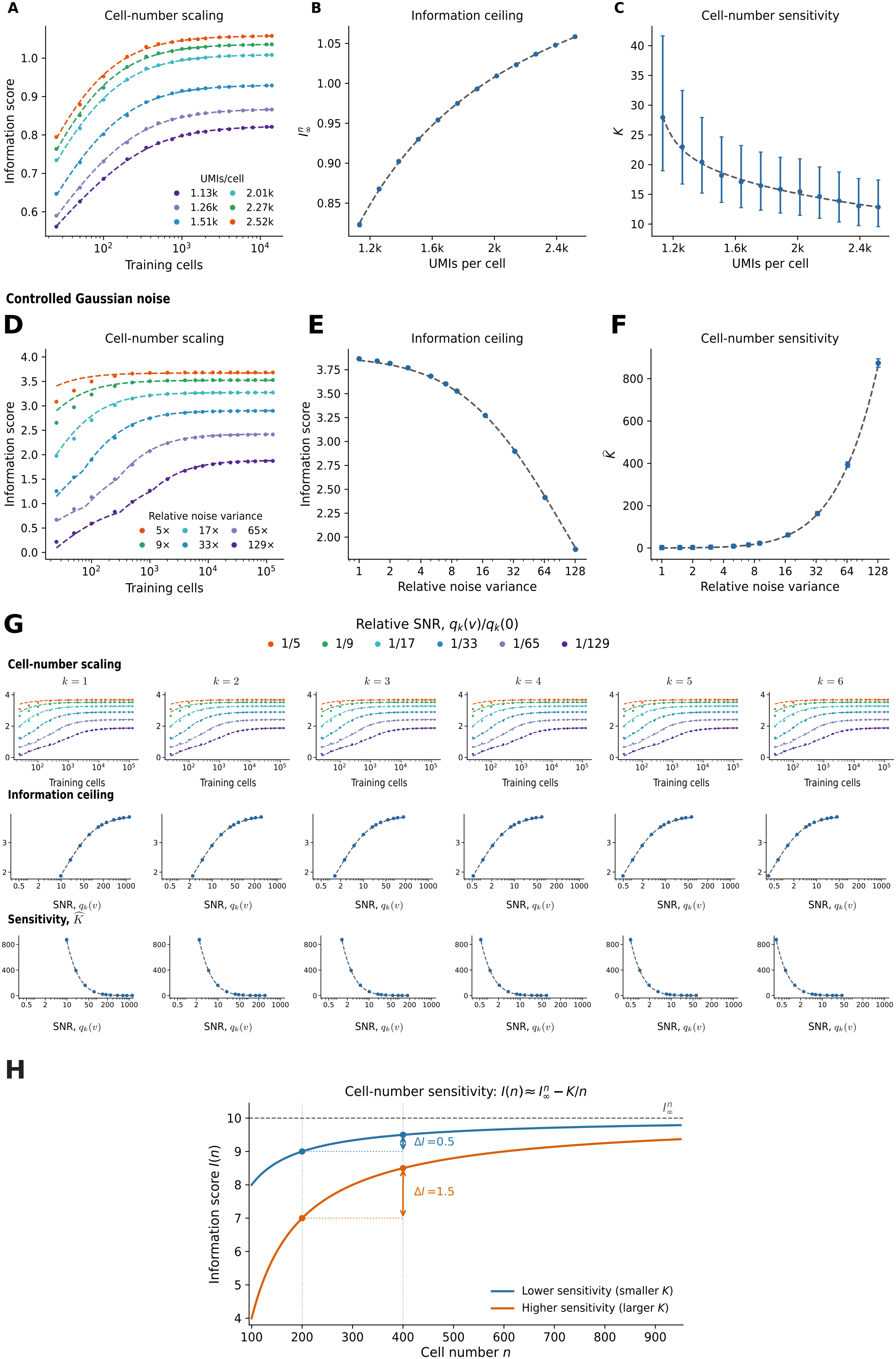
Measurement noise and UMI depth shape cell-number scaling. **(A–C)** Effect of UMI depth on cell-number scaling in DOGMA-seq. **(A)** Cell-number scaling at different UMI depths. Points show measured information and dashed lines show our theoretical RMT fits. Curve labels indicate median RNA UMIs per cell. **(B)** Information ceiling 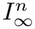 and **(C)** cell-number sensitivity *K* estimated at 12 UMI depths. Dashed lines in B and C show separate RMT-derived depth fits. Error bars show 95% bootstrap confidence intervals. **(D–F) RMT predictions under controlled Gaussian noise in the PBMC CITE-seq dataset. (D)** Cell-number scaling at different relative noise variances, 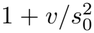, where *v* is the added noise variance and 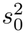 is the reference residual variance. **(E)** Predicted information ceilings and measured information at 128,000 training cells. **(F)** Cell-number sensitivity 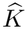. Dashed lines show RMT predictions calibrated on reference training data; points show held-out experimental estimates. **(G) RMT predictions in factor-specific SNR coordinates**. Each column re-expresses the same experimental data and three-factor RMT predictions from D–F using the SNR *q*_*k*_(*v*) = *q*_*X,k*_(*v*) of reference component *k* = 1, …, 6. Colors in the top row indicate relative SNR *q*_*k*_(*v*)*/q*_*k*_(0); the middle and bottom rows share a common absolute SNR axis. **(H) Illustration of cell-number sensitivity**. Under the approximation 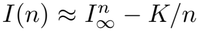, the same increase in cell number from a common baseline yields a larger information gain for larger *K*.

**Figure S4.**
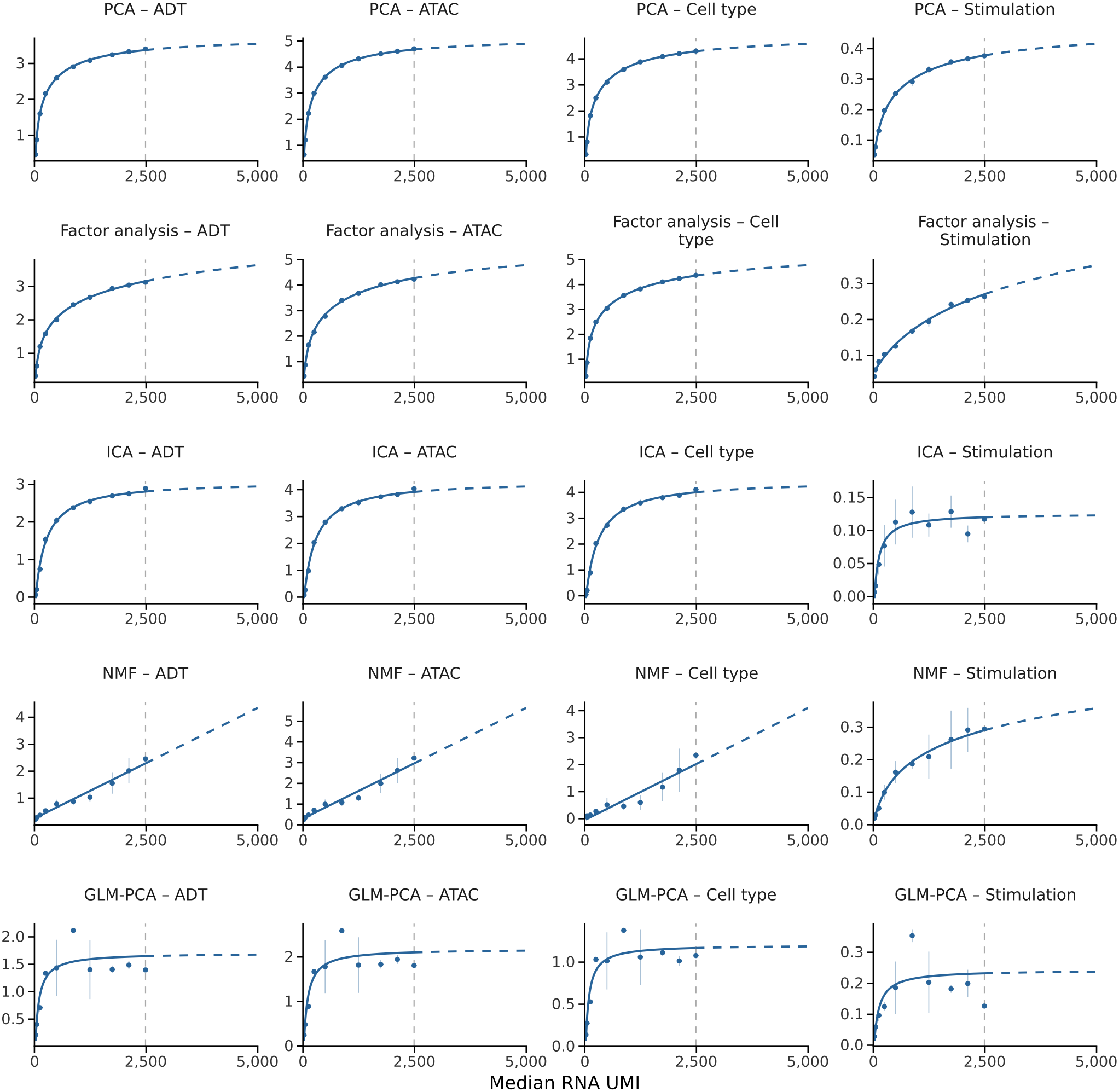
UMI-depth scaling across linear methods. Information recovery and fitted RMT scaling curves for ADT abundance, chromatin accessibility, cell type, and stimulation state.

**Figure S5.**
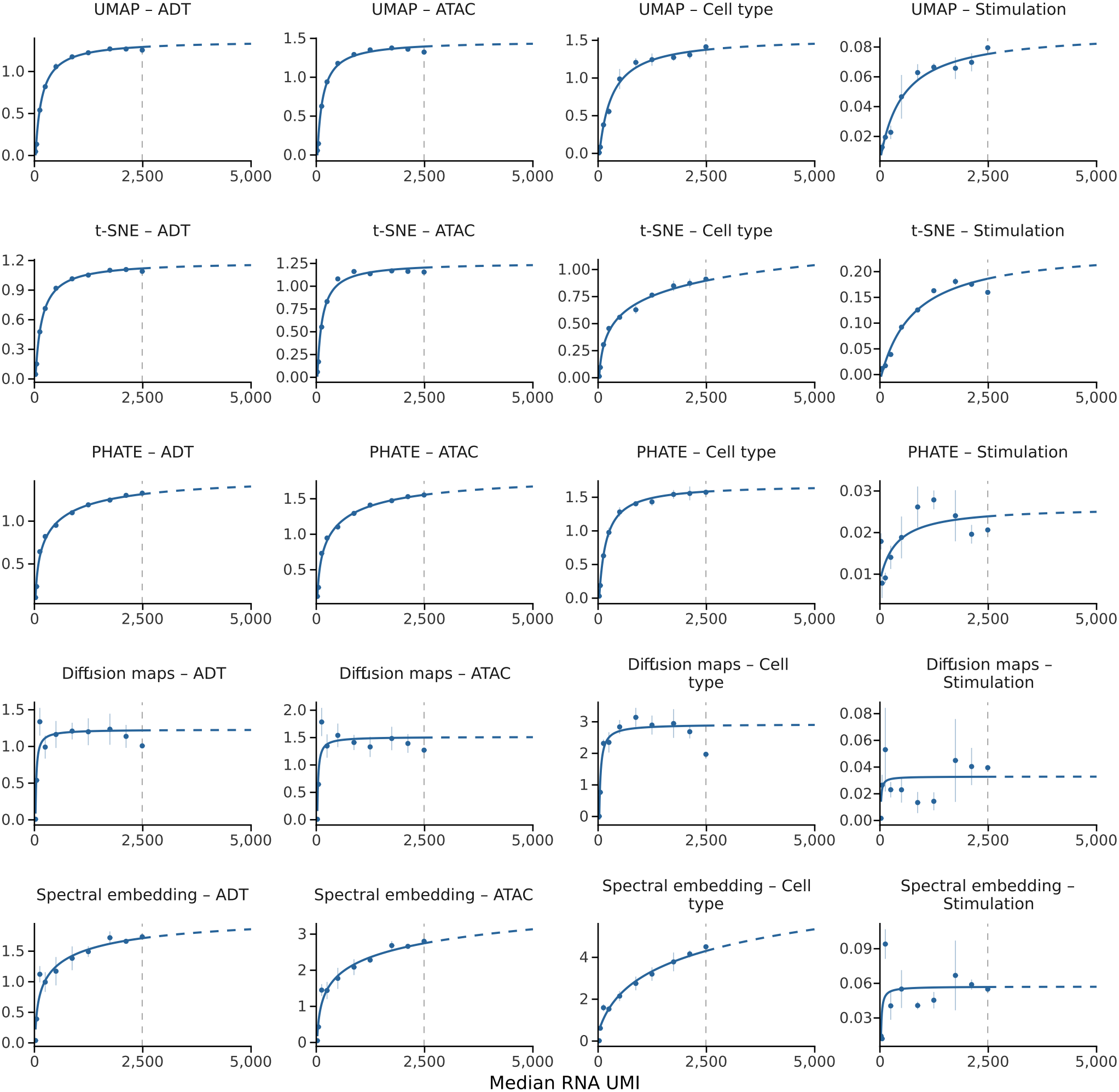
UMI-depth scaling across manifold learning methods. Information recovery and fitted RMT scaling curves for ADT abundance, chromatin accessibility, cell type, and stimulation state.

**Figure S6.**
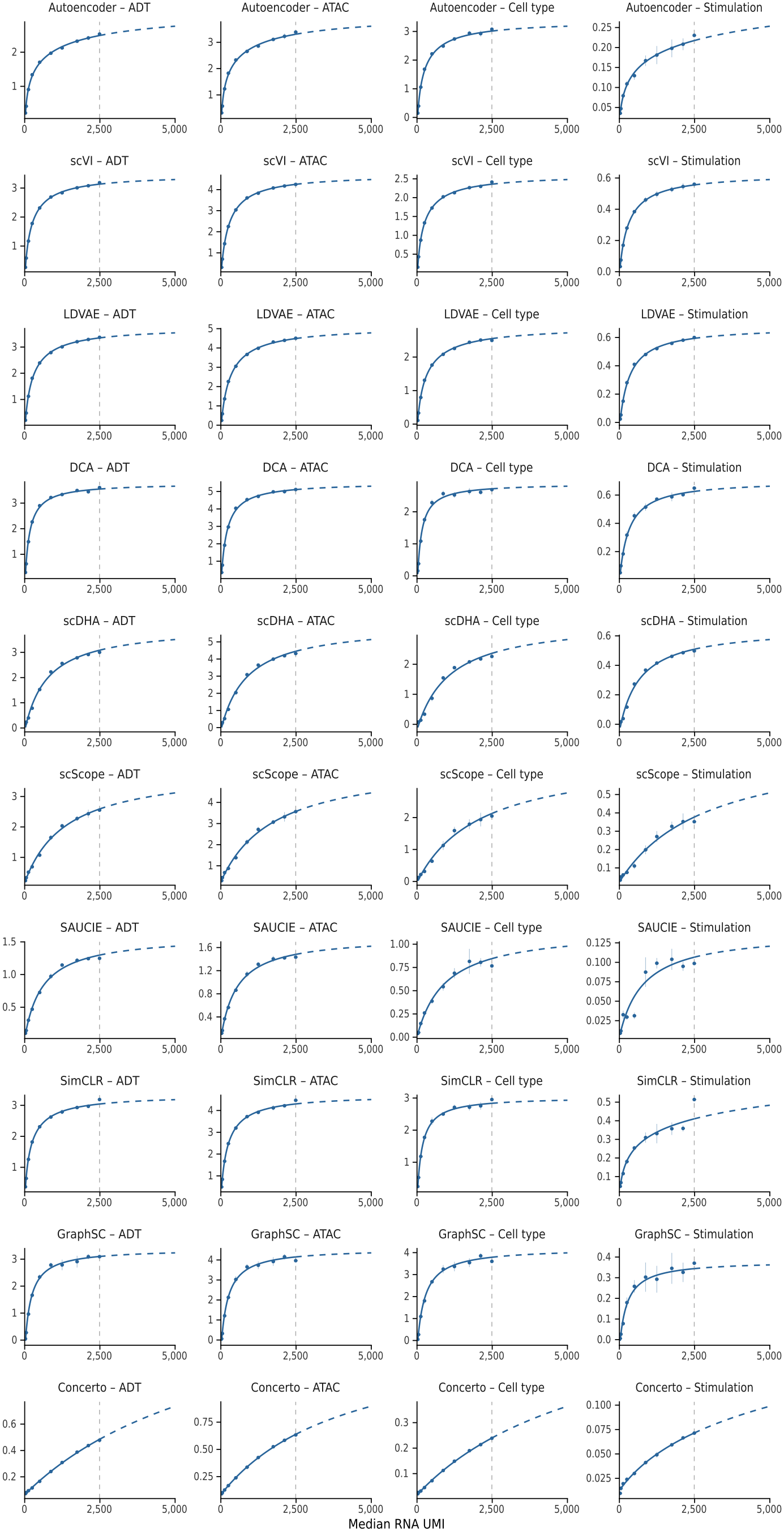
UMI-depth scaling across neural networks. Information recovery and fitted RMT scaling curves for ADT abundance, chromatin accessibility, cell type, and stimulation state.

**Figure S7.**
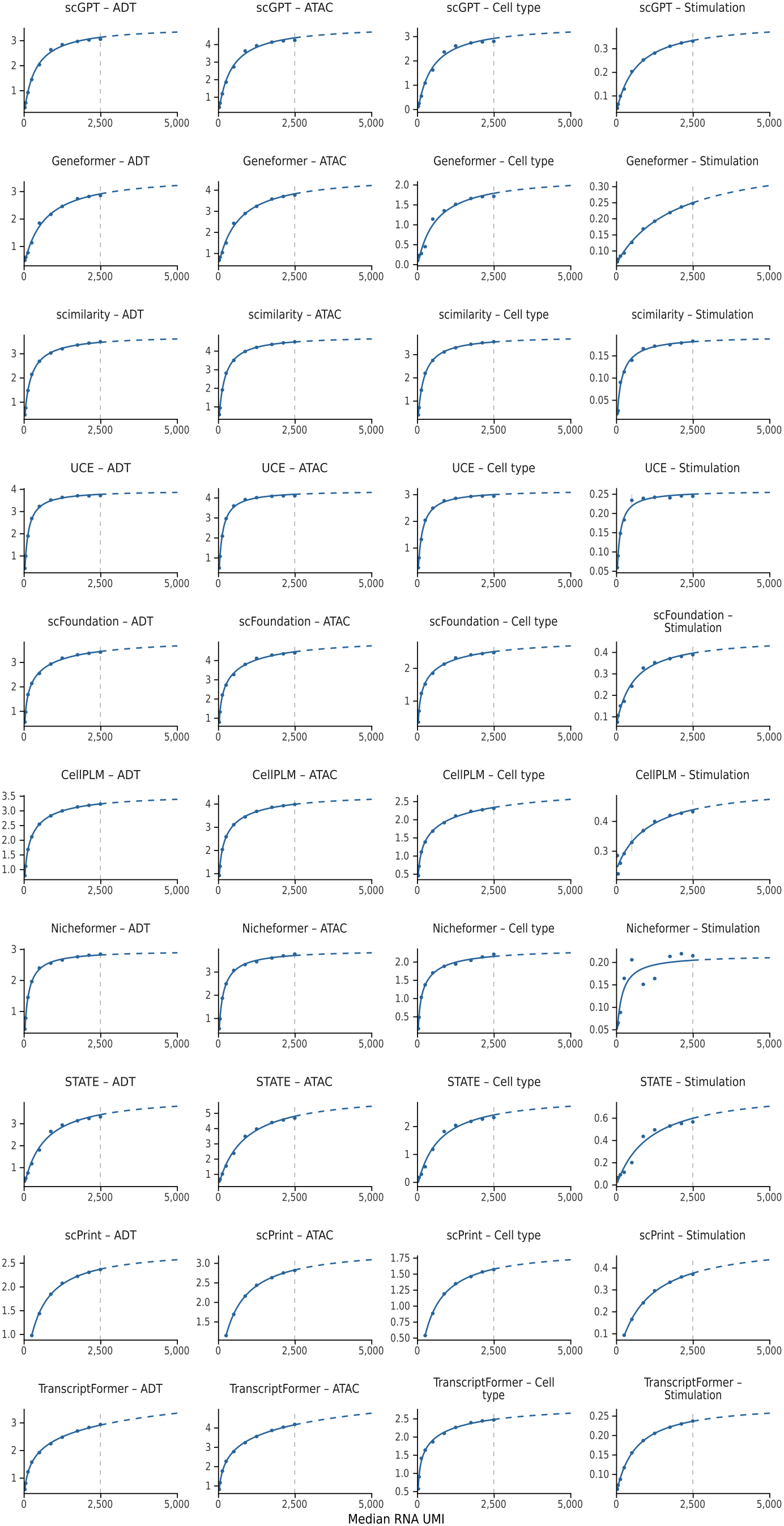
UMI-depth scaling across foundation models. Information recovery and fitted RMT scaling curves for ADT abundance, chromatin accessibility, cell type, and stimulation state.

**Figure S8.**
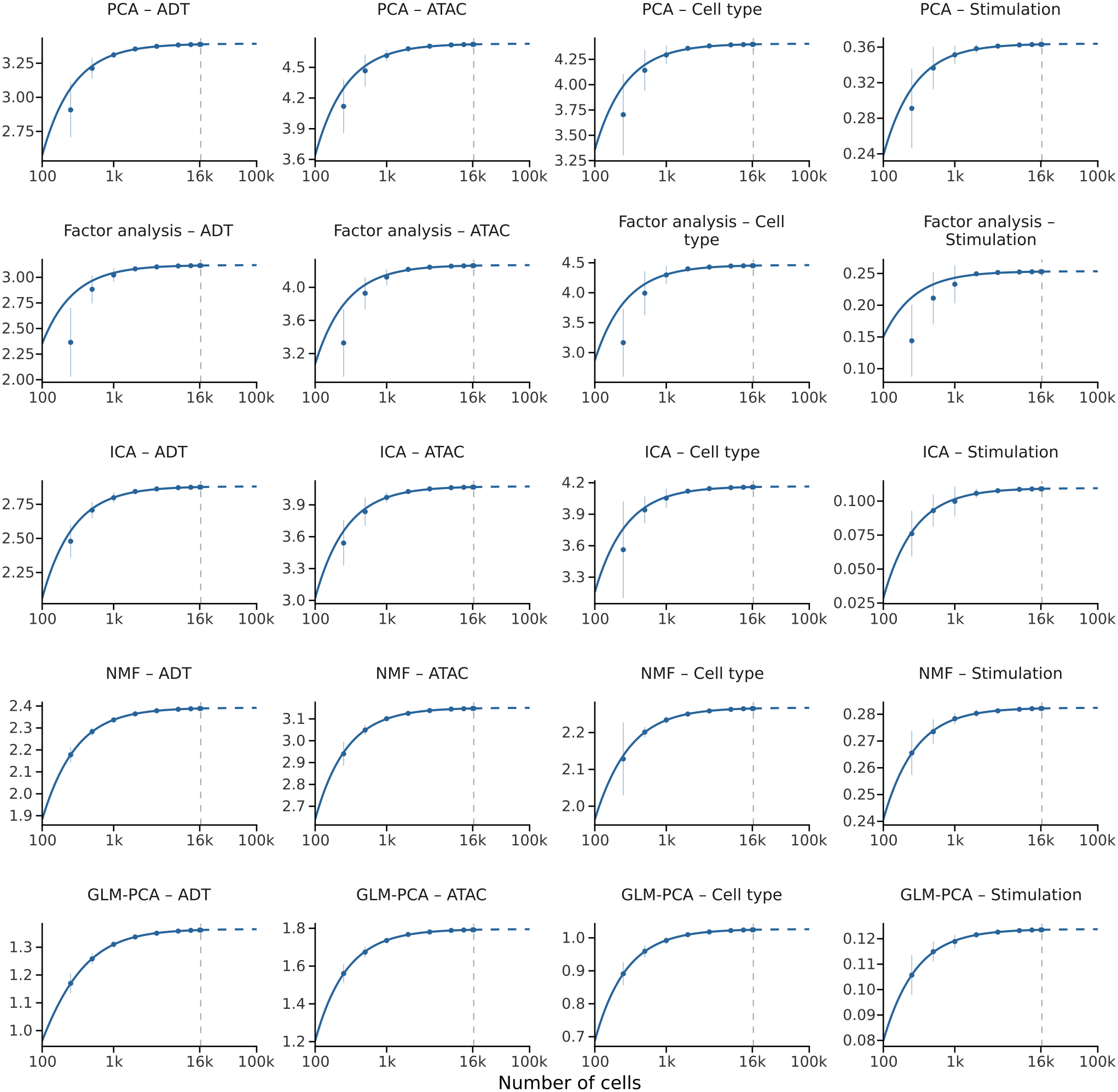
Cell-number scaling across linear methods. Information recovery and fitted RMT scaling curves for ADT abundance, chromatin accessibility, cell type, and stimulation state.

**Figure S9.**
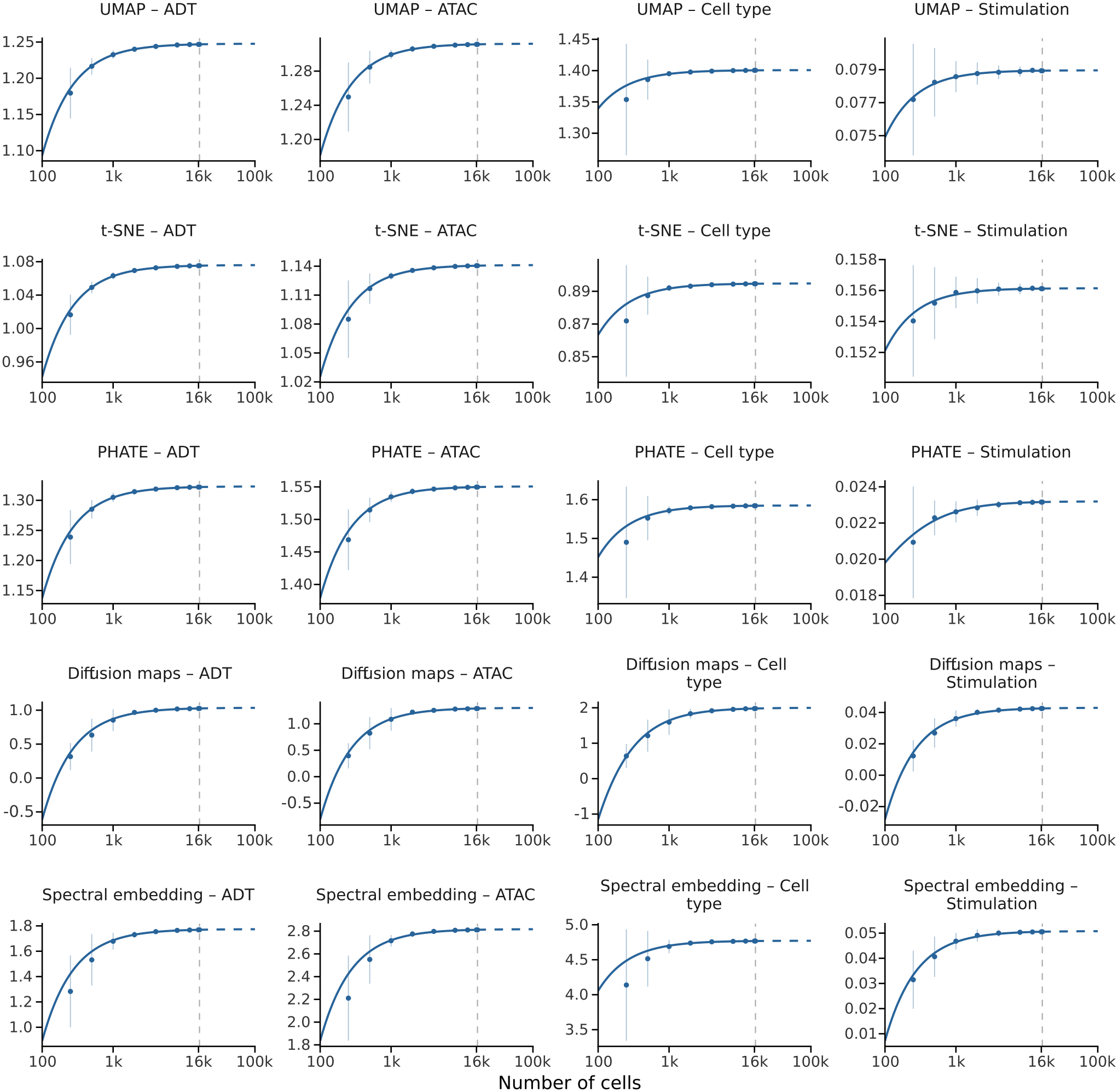
Cell-number scaling across manifold learning methods. Information recovery and fitted RMT scaling curves for ADT abundance, chromatin accessibility, cell type, and stimulation state.

**Figure S10.**
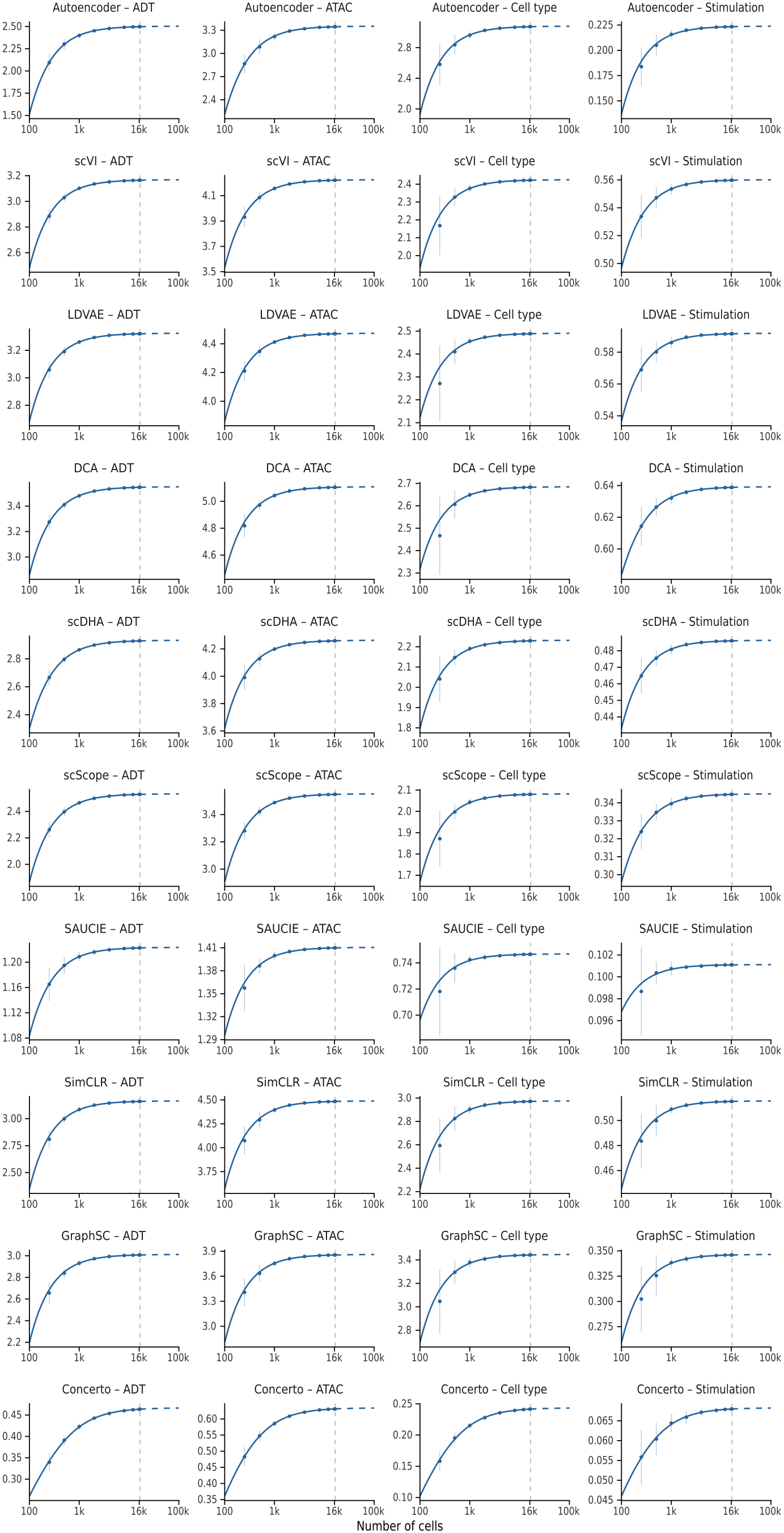
Cell-number scaling across neural networks. Information recovery and fitted RMT scaling curves for ADT abundance, chromatin accessibility, cell type, and stimulation state.

**Figure S11.**
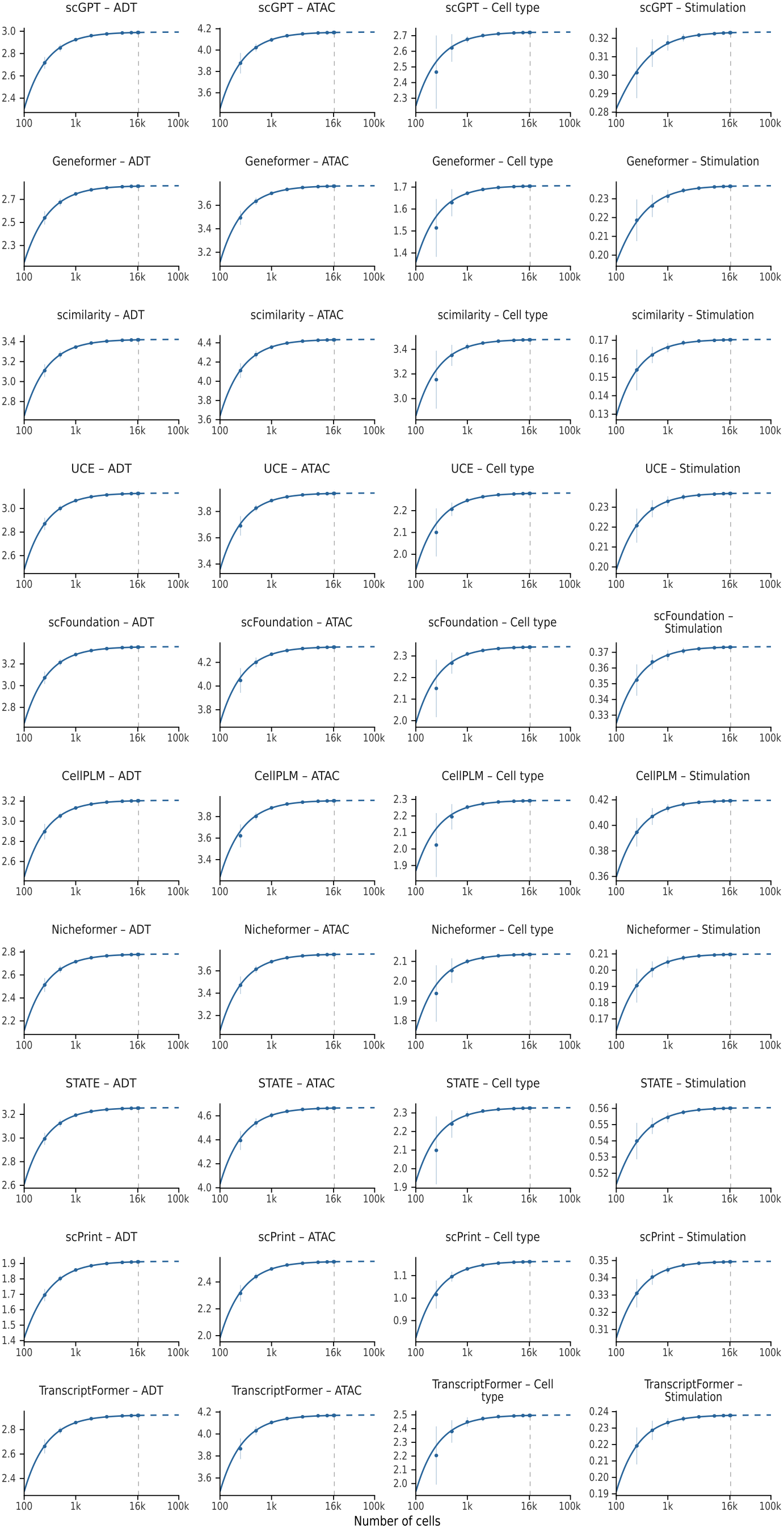
Cell-number scaling across foundation models. Information recovery and fitted RMT scaling curves for ADT abundance, chromatin accessibility, cell type, and stimulation state.

**Figure S12.**
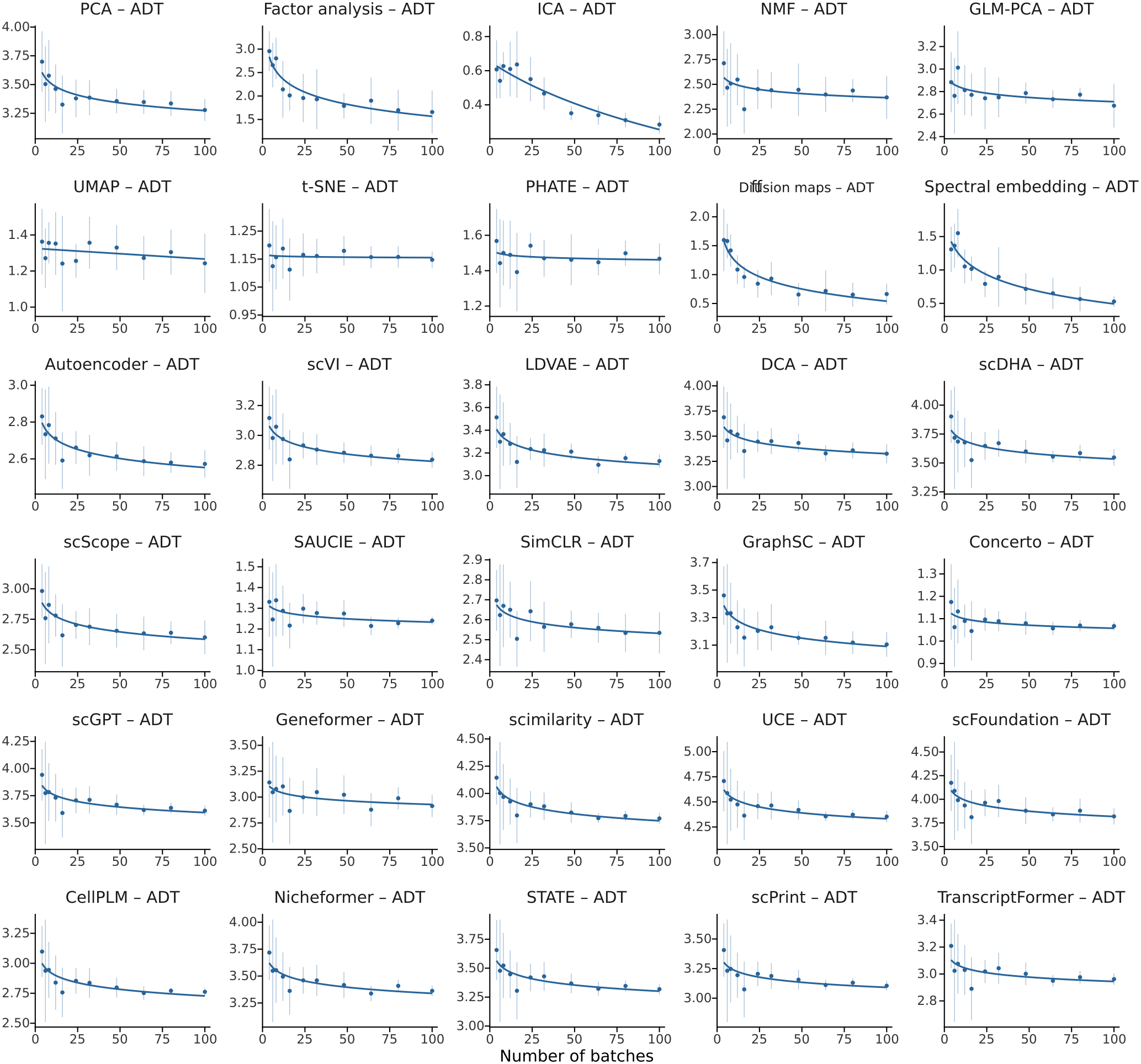
Batch-dependent information scaling. Information recovery and fitted scaling curves across participant numbers and cell numbers.

**Figure S13.**
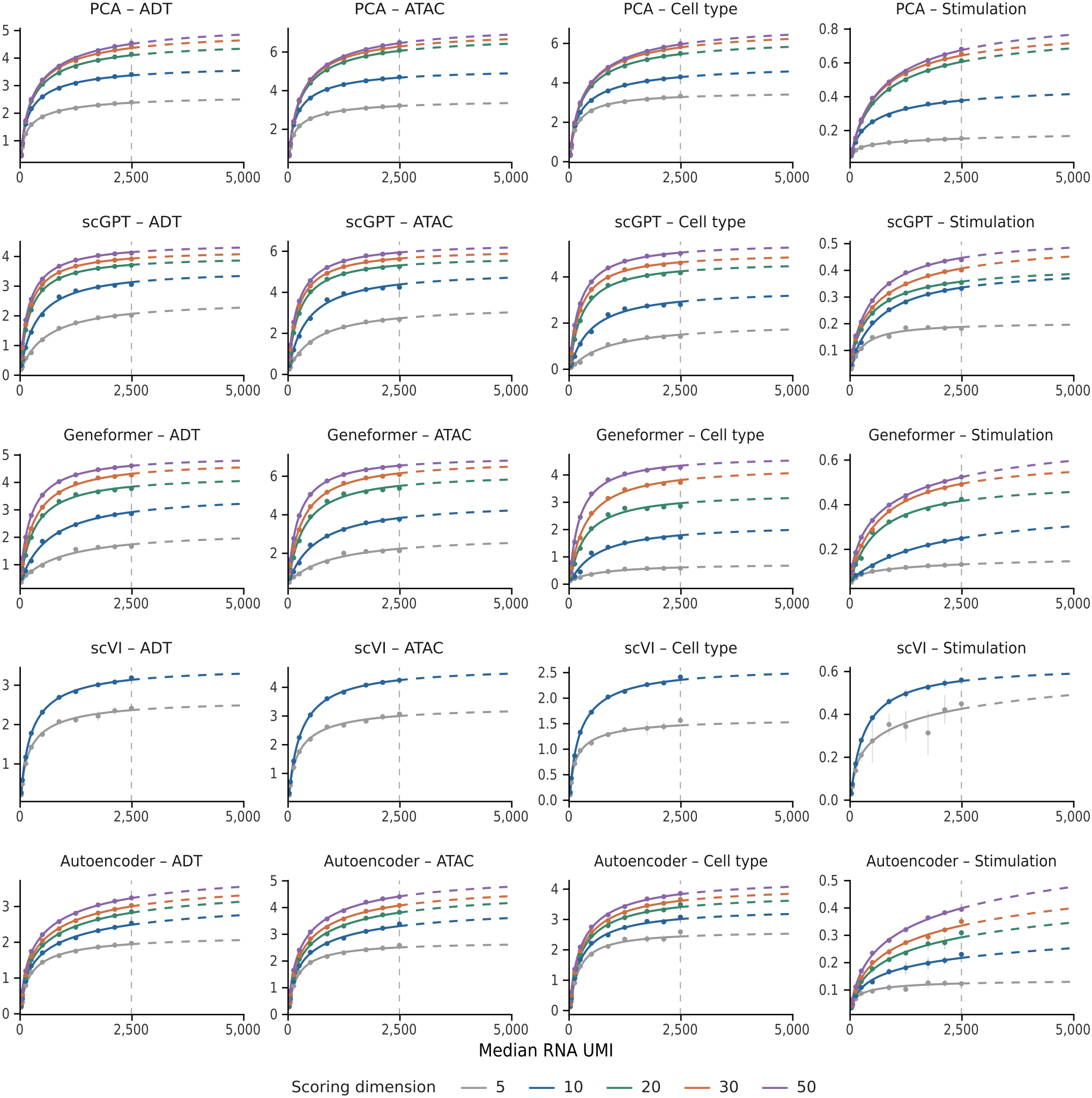
Sensitivity of UMI-depth scaling to scoring dimension. Information scaling curves evaluated at different scoring dimensions.

**Figure S14.**
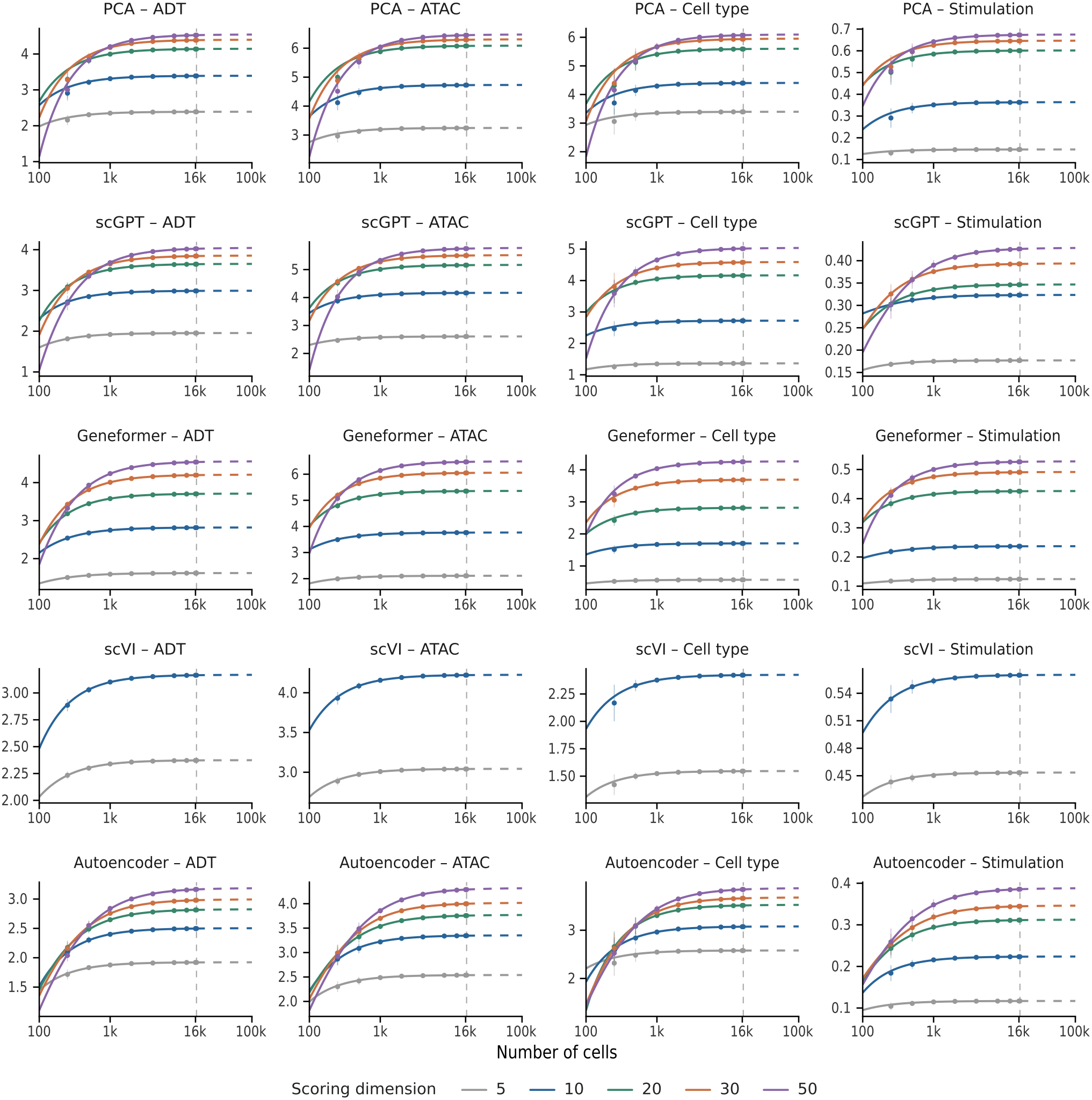
Sensitivity of cell-number scaling to scoring dimension. Information scaling curves evaluated at different scoring dimensions.

**Figure S15.**
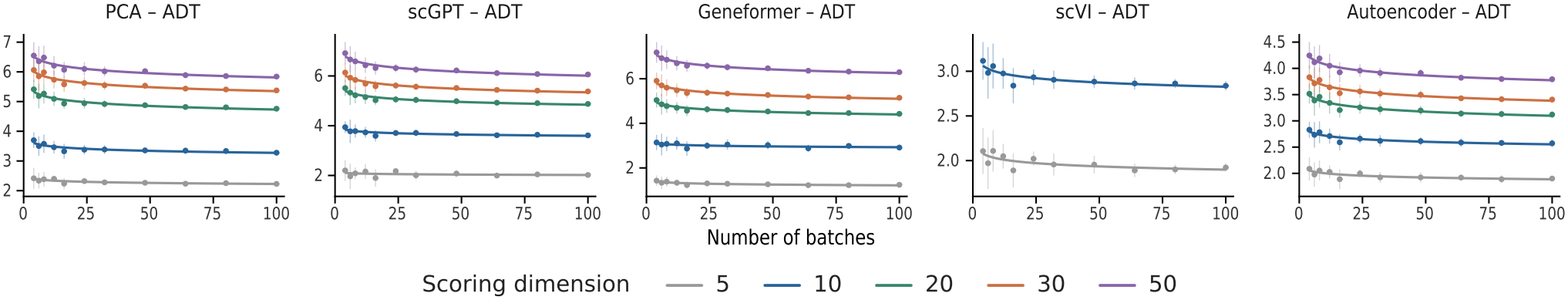
Sensitivity of batch-number scaling to scoring dimension. Information scaling curves evaluated at different scoring dimensions.

**Figure S16.**
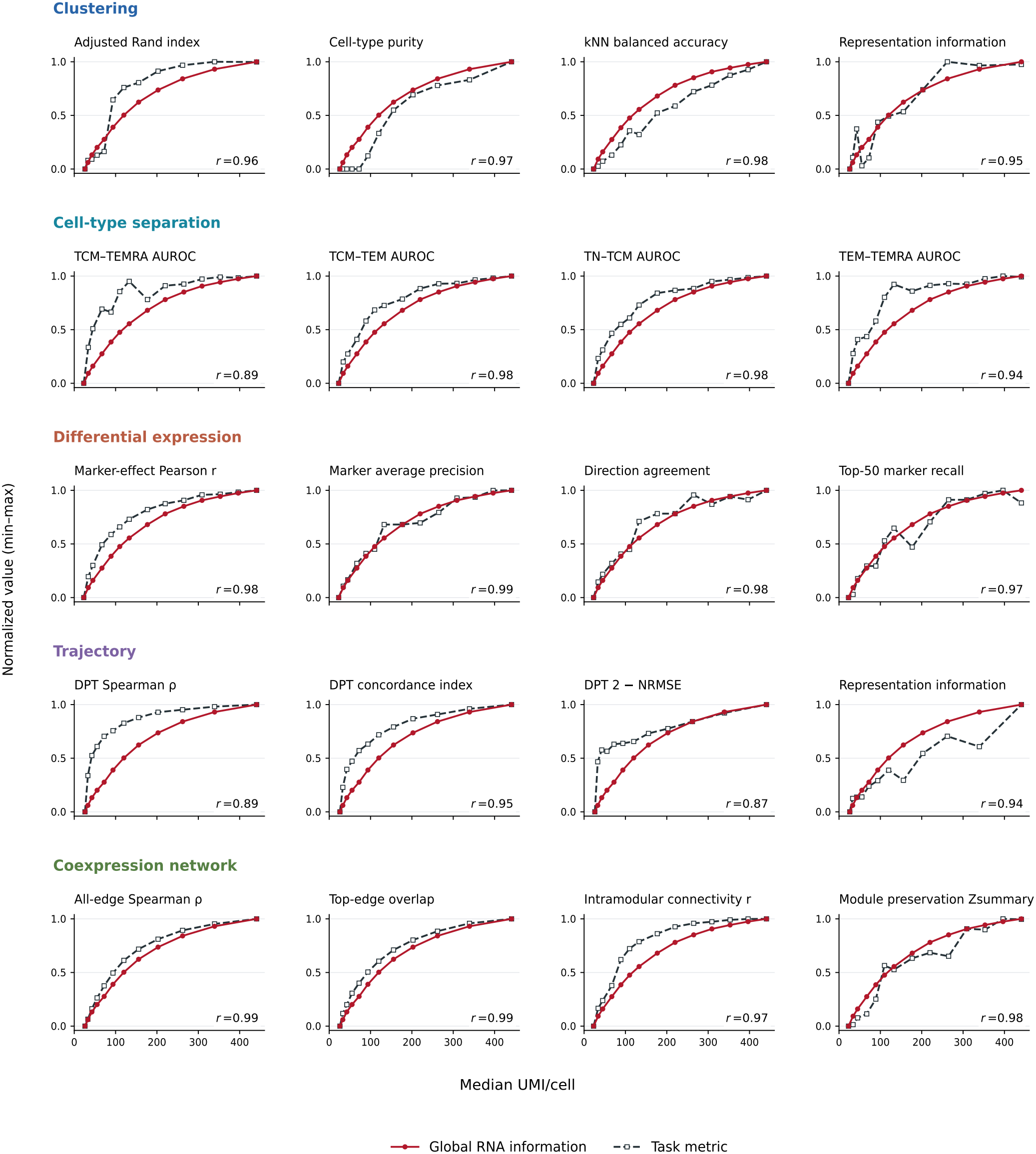
Global RNA information tracks downstream task performance. Global RNA information (red) and task metrics (dark dashed) are plotted against median UMI per cell, with each series normalized to [0, 1]. Pearson r between global RNA information and the task metric is shown in each panel.

**Figure S17.**
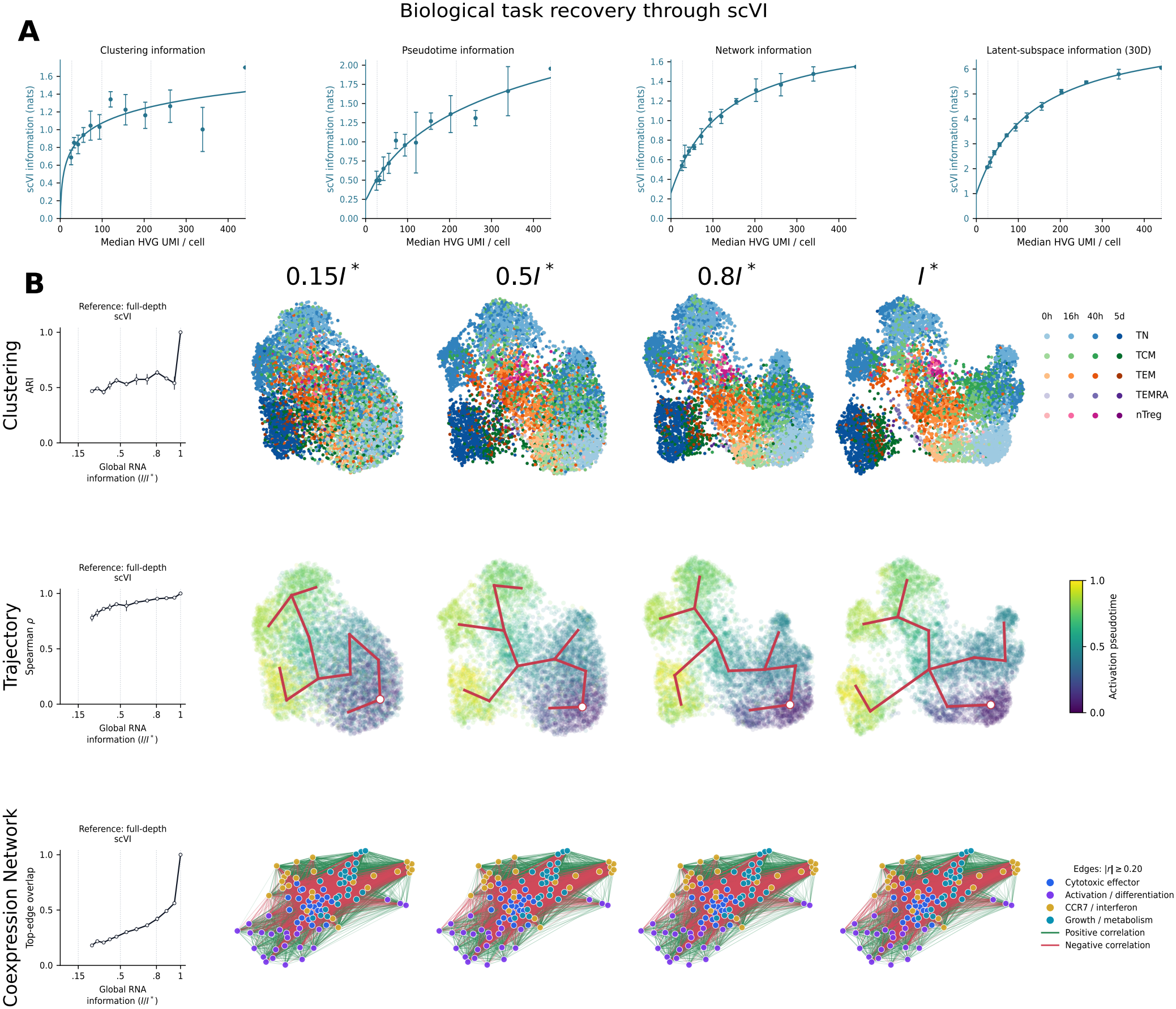
Information scaling and task recovery with scVI representations. (A) Representation information versus median UMI per cell for clustering, trajectory, coexpression networks, and the 30-dimensional latent subspace. (B) Clustering ARI, pseudotime Spearman correlation, and top-10,000-edge overlap relative to full-depth scVI outputs, with snapshots at the indicated input-RNA information levels. Trajectories are colored by published activation pseudotime. Network edges satisfy |*r*| ≥ 0.20, with color indicating sign and opacity increasing with |*r*|.

**Figure S18.**
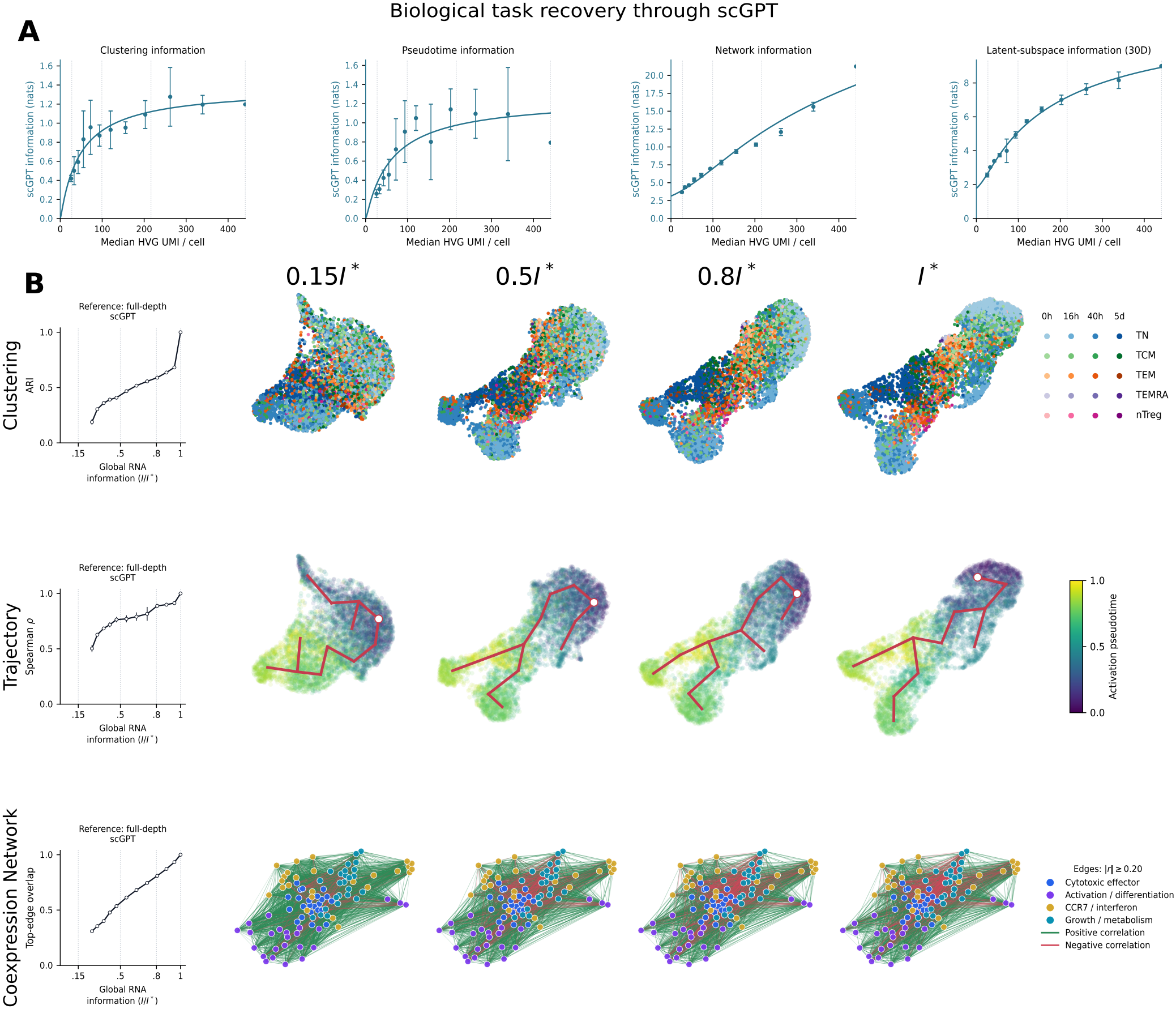
Information scaling and task recovery with pretrained scGPT representations. (A) Representation information versus median UMI per cell for clustering, trajectory, coexpression networks, and the 30-dimensional latent subspace. (B) Clustering ARI, pseudotime Spearman correlation, and top-10,000-edge overlap relative to full-depth scGPT outputs, with snapshots at the indicated input-RNA information levels. The pretrained model remains frozen across depths. Trajectories are colored by published activation pseudotime. Network edges satisfy |*r*| ≥ 0.20, with color indicating sign and opacity increasing with |*r*|.

**Figure S19.**
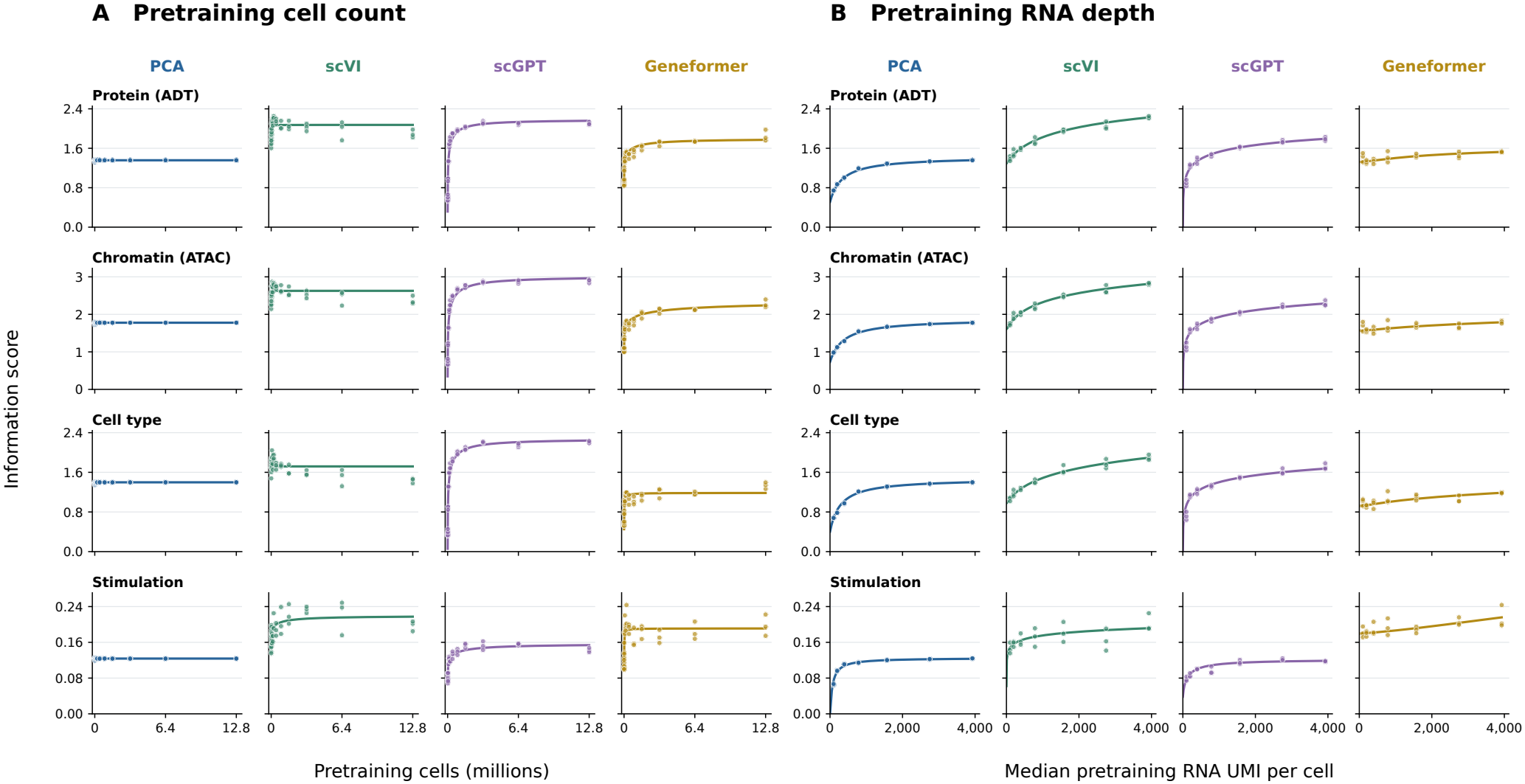
Pretraining cell-number and UMI scaling. Information recovery across four representations and four biological targets.

**Figure S20.**
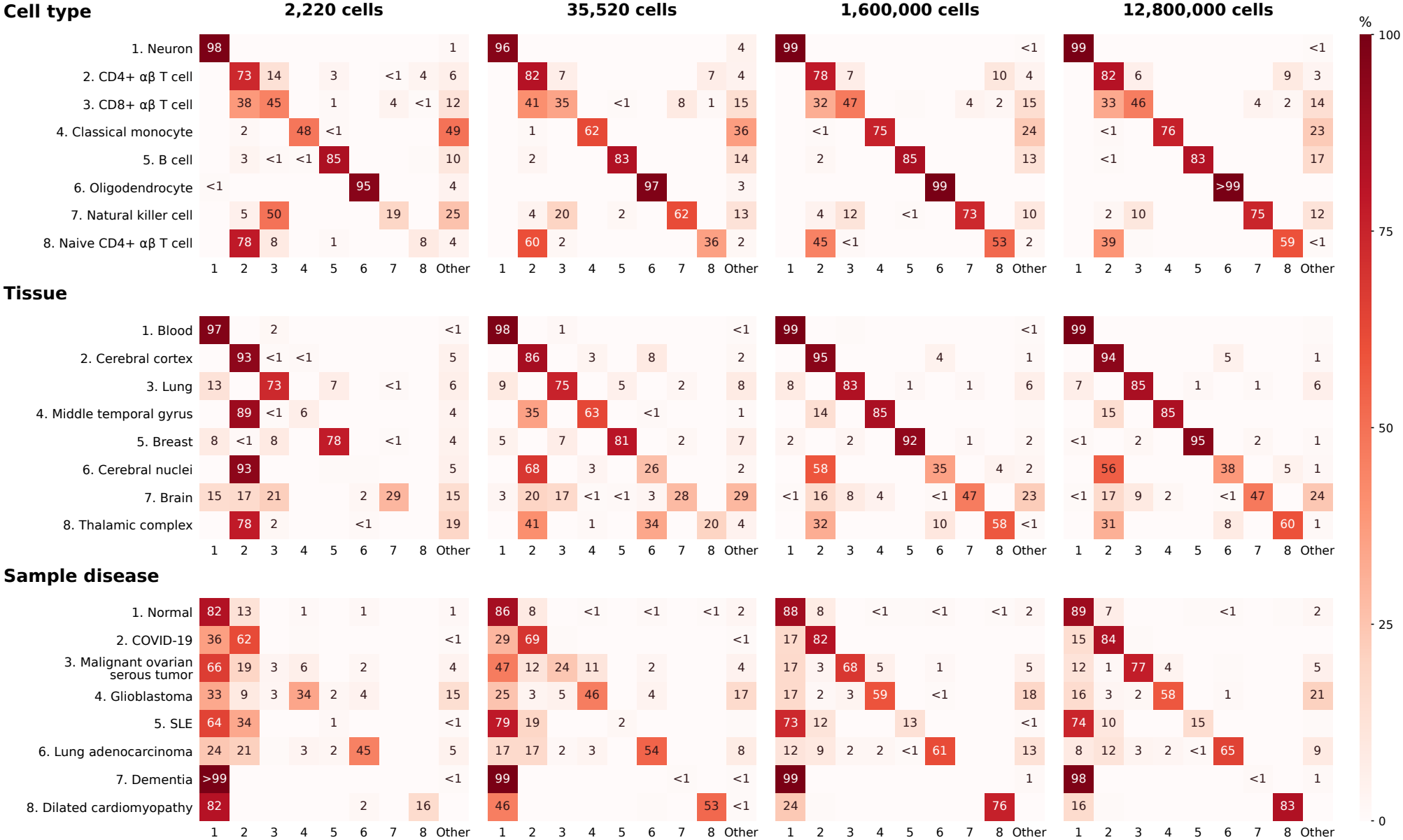
Classification performance of cell-to-text generation across pretraining dataset sizes. Confusion matrices for cell type, tissue of origin, and sample disease condition predicted by scGPT paired with Mistral-7B at four pretraining dataset sizes. For each task, the eight most frequent reference classes among the 10,000 held-out cells are shown. Rows represent reference classes, and numbered columns represent the corresponding predicted classes. All remaining predictions are grouped into “Other.” Values indicate row-normalized percentages pooled across three pretraining seeds.

**Figure S21.**
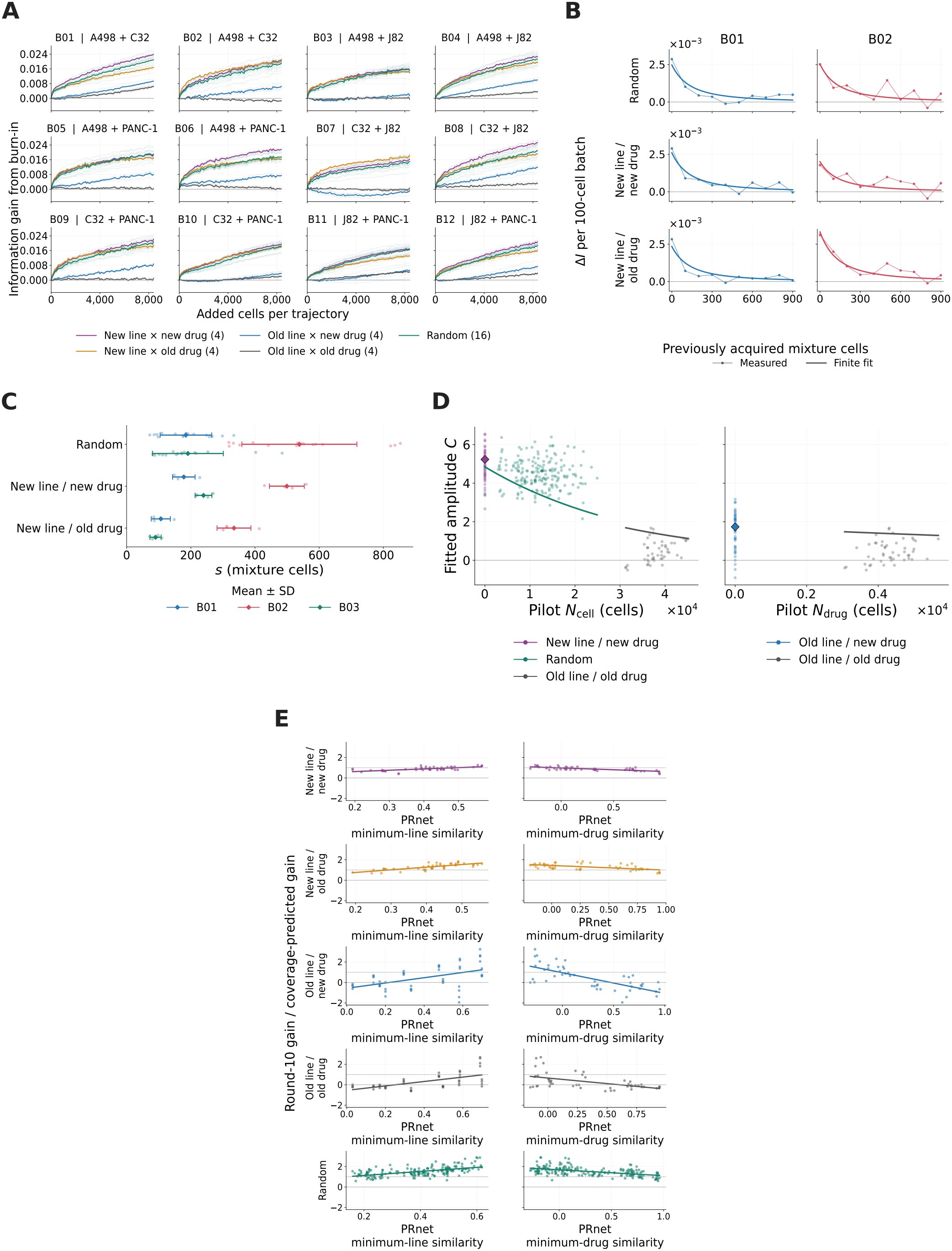
Calibration of the scaling-law acquisition model. (A) Cumulative information gain by acquisition group. B01–B12 denote 12 pilot training sets. For each of the six pairs drawn from four cell lines, we split 36 drugs into two nonoverlapping sets of 18 and trained a separate PRnet model on each set. (B) Information gain (Δ*I*) per 100-cell batch and finite-gain fits. (C) Estimates of the effective transferred cell count *s* (mean ± SD). (D) Information-gain amplitude versus pilot cell-line and drug coverage. (E) Observed-to-predicted gain ratios versus similarity to the pilot set. For each cell line or drug, similarity was the minimum cosine similarity between its PRnet embedding and those of the pilot cell lines or drugs, respectively.

**Table S1.** Representation methods.

| Method class | Method name | Representation dimension | Dimensions used for scoring | Reference |
|---|---|---|---|---|
| Linear methods | PCA | 50 | 10 | — |
|  | Factor analysis | 50 | 10 | [ 82] |
|  | ICA | 50 | 10 | [ 83] |
|  | NMF | 50 | 10 | [ 84] |
|  | GLM-PCA | 50 | 10 | [ 85] |
| Manifold learning | UMAP | 2 | 2 | [ 86] |
|  | t-SNE | 2 | 2 | [ 87] |
|  | PHATE | 2 | 2 | [ 88] |
|  | Diffusion maps | 20 | 10 | [ 89] |
|  | Spectral embedding | 20 | 10 | [ 90] |
| Neural networks | Autoencoder | 50 | 10 | [ 91] |
|  | scVI | 10 | 10 | [ 92] |
|  | LDVAE | 10 | 10 | [ 93] |
|  | DCA | 32 | 10 | [ 94] |
|  | scDHA | 135 | 10 | [ 95] |
|  | scScope | 100 | 10 | [ 96] |
|  | SAUCIE | 2 | 2 | [ 97] |
|  | SimCLR | 50 | 10 | [ 98] |
|  | GraphSC | 50 | 10 | [ 99] |
|  | Concerto | 128 | 10 | [ 100] |
| Foundation models | scGPT | 512 | 10 | [ 13] |
|  | Geneformer | 1152 | 10 | [ 12] |
|  | SCimilarity | 128 | 10 | [ 58] |
|  | UCE | 1280 | 10 | [ 15] |
|  | scFoundation | 3072 | 10 | [ 101] |
|  | CellPLM | 512 | 10 | [ 102] |
|  | Nicheformer | 512 | 10 | [ 103] |
|  | STATE | 2058 | 10 | [ 46] |
|  | scPRINT-2 | 424 | 10 | [ 104] |
|  | TranscriptFormer | 2048 | 10 | [ 105] |

**Table S2.**
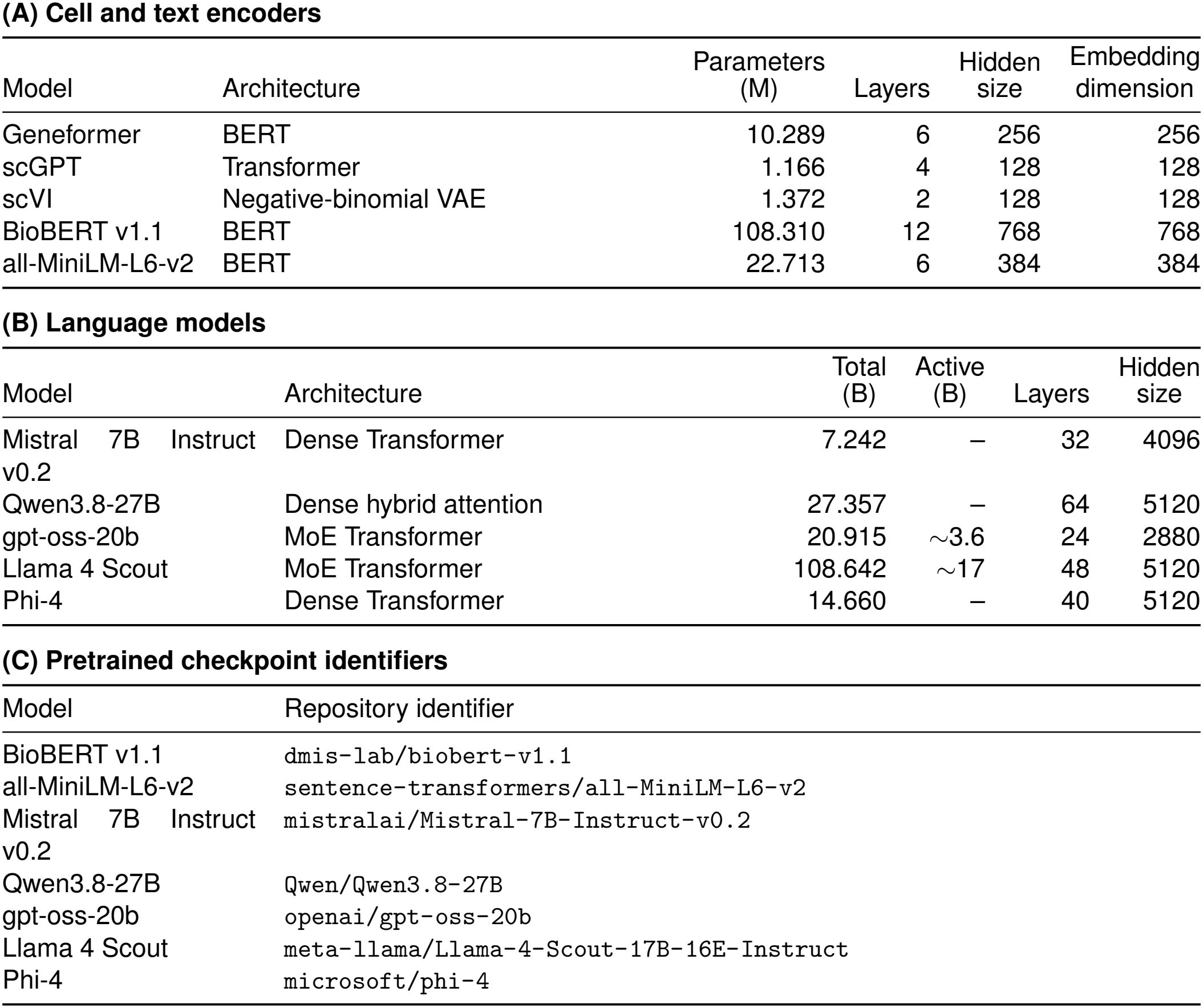
Model architectures and pretrained checkpoints.

**Table S3.** Training, adaptation, generation and evaluation settings.

| **(A) Training protocol** |  |  |  |  |  |
| Setting | Cell–text alignment | Shared generator training |  |  |  |
|---|---|---|---|---|---|
| Trainable modules | Cell-side adapter | Chat adapter and attention LoRA |  |  |  |
| Adapter dimensions | *d* → 512 → 768 | 768 → 512 → 8*h* |  |  |  |
| Cell soft tokens | — | 8 |  |  |  |
| Objective | Symmetric multi-positive contrastive loss | Cross-entropy over assistant answers |  |  |  |
| Updates | 2,000 | 2,000 |  |  |  |
| Adapter only | All updates | First 200 updates |  |  |  |
| Effective batch size | 500 | 16 (microbatch 2 × 8 accumulation steps) |  |  |  |
| Optimizer | AdamW | AdamW |  |  |  |
| Learning rate | 0.001 | 0.001 (adapter), 0.0001 (LoRA) |  |  |  |
| Weight decay | 0.01 for matrices, 0 for biases and nor-malization | 0.01 |  |  |  |
| Warmup | 100 updates | 200 updates |  |  |  |
| Schedule | Cosine decay | Cosine decay |  |  |  |
| Selection metric | Validation retrieval NLL | Mean validation answer NLL |  |  |  |
| **(B) Language-model adaptation** |  |  |  |  |  |
| Model | LoRA projections | Adapted layers | LoRA (M) | Chat adapter (M) | Trainable total (M) |
| Mistral 7B Instruct v0.2 | Q, K, V, O | 32 | 6.816 | 17.204 | 24.019 |
| Qwen3.8-27B | Q, K, V, O | 16 | 5.243 | 21.406 | 26.649 |
| gpt-oss-20b | Q, K, V, O | 24 | 3.981 | 12.213 | 16.195 |
| Llama 4 Scout | Q, K, V, O | 48 | 12.583 | 21.406 | 33.989 |
| Phi-4 | QKV, O | 40 | 7.373 | 21.406 | 28.779 |
| **(C) Generation and evaluation** |  |  |  |  |  |
| Setting | Value |  |  |  |  |
| Downstream cohort | 8,000 training, 5,000 validation and 10,000 held-out test cells |  |  |  |  |
| Model pairs | 3 cell encoders × 5 language models = 15 pairs |  |  |  |  |
| Generator training | 60 checkpoints per encoder (42 cell-number and 18 reduced-depth checkpoints) |  |  |  |  |
| Cell-number evaluation | 14 sizes (2,220–12.8 million cells) × 3 pretraining seeds = 42 checkpoints per encoder |  |  |  |  |
| Generation task | One sentence per cell specifying cell type, tissue of origin and sample disease annotation |  |  |  |  |
| Generated descriptions | 15 pairs × 42 checkpoints × 10,000 matched test cells = 6,300,000 responses |  |  |  |  |
| Decoding | Greedy decoding with one beam and at most 96 new tokens |  |  |  |  |
| Input limit | 512 text tokens plus 8 cell soft tokens |  |  |  |  |
| Text representation | Frozen all-MiniLM-L6-v2, attention-mask mean pooling and *L*<sub>2</sub> normalization (384 dimensions) |  |  |  |  |

LoRA used rank 8, a scaling parameter of 16, and a dropout rate of 0.05. Q, K, V, and O denote query, key, value, and output projections. *d* and *h* denote the cell embedding dimension and the language model’s hidden dimension, respectively. NLL denotes negative log-likelihood.

**Table S4.** Minimum budget design for the SLE cohort.

| **(A) Pilot, selected design, and full data** |  |  |  |  |  |  |  |
|  | Donors | Cells | Cells/donor, median (range) | Median UMIs/cell | Mean UMIs/cell | GEX pairs/cell | Total GEX pairs |
|---|---|---|---|---|---|---|---|
| Pilot | 78 | 446,281 | 4,936.5 (456–13,543) | 2,447 | 2,696 | – | – |
| Selected | 256 | 222,451 | 871 (456–871) | 1,782 | 1,953 | 8,023 | 1.79 × 10<sup>9</sup> |
| Full | 256 | 1,208,030 | 4,013.5 (456–13,543) | 2,121 | 2,368 | – | – |
| **(B) Predicted retention of the selected design** |  |  |  |  |  |  |  |
| Representation | Predicted retention | Requirement |  |  |  |  |  |
| Global | 0.840 | 0.75 |  |  |  |  |  |
| Naive CD4 T cells | 0.704 | 0.60 |  |  |  |  |  |
| GZMH<sup>+</sup> cytotoxic T cells | 0.600 | 0.60 |  |  |  |  |  |
| Classical monocytes | 0.768 | 0.60 |  |  |  |  |  |
| **(C) Designs and recovery across retention requirements** |  |  |  |  |  |  |  |
| Global requirement | Local requirement | Cells/donor | GEX pairs/cell | Reference cost (USD) | Recovery (%) |  |  |
| 0.30 | 0.20 | 78 | 3,911.2 | 1,418.21 | 24.6 ± 1.1 |  |  |
| 0.30 | 0.40 | 214 | 4,971.0 | 4,126.00 | 47.3 ± 1.7 |  |  |
| 0.30 | 0.60 | 871 | 8,022.8 | 19,547.59 | 76.9 ± 0.8 |  |  |
| 0.50 | 0.20 | 78 | 3,911.2 | 1,418.21 | 24.6 ± 1.1 |  |  |
| 0.50 | 0.40 | 214 | 4,971.0 | 4,126.00 | 47.3 ± 1.7 |  |  |
| 0.50 | 0.60 | 871 | 8,022.8 | 19,547.59 | 76.9 ± 0.8 |  |  |
| 0.75 | 0.20 | 69 | 8,054.5 | 1,550.81 | 25.5 ± 2.0 |  |  |
| 0.75 | 0.40 | 214 | 4,971.0 | 4,126.00 | 47.3 ± 1.7 |  |  |
| 0.75 | 0.60 | 871 | 8,022.8 | 19,547.59 | 76.9 ± 0.8 |  |  |
| **(D) Allocations at the same planned reference cost** |  |  |  |  |  |  |  |
| Design | Cells/donor | GEX pairs/cell | Preparation (USD) | Sequencing (USD) | Total (USD) | Recovery (%) |  |
| RMT | 871 | 8,023 | 12,307 | 7,241 | 19,548 | 76.0 ± 1.3 |  |
| Deeper | 669 | 14,562 | 9,453 | 10,095 | 19,548 | 71.7 ± 1.1 |  |
| More cells | 1,339 | 453 | 18,919 | 628 | 19,548 | 50.8 ± 1.6 |  |

Dashes indicate unavailable read counts. Recovery is reported as mean ± SD across three repeats in (C) and twenty in (D).

**Table S5.**
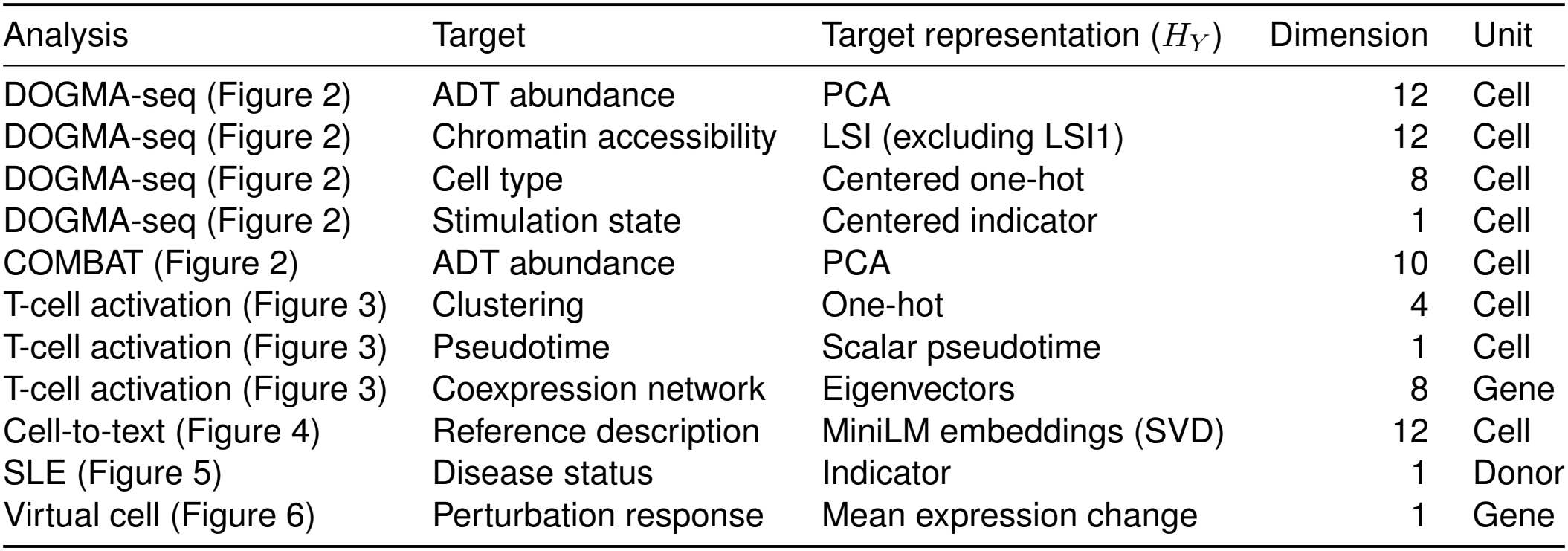
Target representations used for information scores.

| Analysis | Target | Target representation (*H<sub>Y</sub>*) | Dimension | Unit |
|---|---|---|---|---|
| DOGMA-seq (Figure 2) | ADT abundance | PCA | 12 | Cell |
| DOGMA-seq (Figure 2) | Chromatin accessibility | LSI (excluding LSI1) | 12 | Cell |
| DOGMA-seq (Figure 2) | Cell type | Centered one-hot | 8 | Cell |
| DOGMA-seq (Figure 2) | Stimulation state | Centered indicator | 1 | Cell |
| COMBAT (Figure 2) | ADT abundance | PCA | 10 | Cell |
| T-cell activation (Figure 3) | Clustering | One-hot | 4 | Cell |
| T-cell activation (Figure 3) | Pseudotime | Scalar pseudotime | 1 | Cell |
| T-cell activation (Figure 3) | Coexpression network | Eigenvectors | 8 | Gene |
| Cell-to-text (Figure 4) | Reference description | MiniLM embeddings (SVD) | 12 | Cell |
| SLE (Figure 5) | Disease status | Indicator | 1 | Donor |
| Virtual cell (Figure 6) | Perturbation response | Mean expression change | 1 | Gene |

**Table S6.** Model settings for virtual-cell experiments.

| Model | Architecture | Loss | Optimizer | Batch | Online LR |
|---|---|---|---|---|---|
| STATE<sup>46</sup> | Frozen SE-600M; 4 layers, width 256, 8 heads | Energy | Adam | 1,024 | 10<sup>−4</sup> |
| PRnet<sup>47</sup> | Encoder–decoder; hidden 128, latent 64, dropout 0.05 | Gaussian NLL | Adam | 512 | 10<sup>−4</sup> |

Shared settings: 32-dimensional chemical input; 1,977 output genes; 80 updates per 1k acquired cells; 3 computational seeds. Online LR was constant. PRnet updates used 128 new, 256 replay and 128 control cells; STATE updates used 2 new, 4 replay and 2 control sets of 128 cells. Batch denotes training examples per update, not acquisition size.

