## Supplementary Note S2. for "Scaling laws predict how much biological information single-cell data can reveal"

**Document S2. Derivations of the scaling laws**

### S1 Problem setup

We study how recoverable biological information changes in single-cell representation learning.

Consider a paired single-cell dataset with $n$ cells. Let $X \in \mathbb{R}^{p \times n}$ denote a noisy high-dimensional omics measurement, where $p$ is the number of features, and let $Y' \in \mathbb{R}^{p_Y \times n}$ denote a matched high-dimensional biological target measured on the same cells, such as protein abundance, spatially resolved molecular measurements, or another omics modality. Low-dimensional and categorical targets, such as cell labels, are discussed in STAR Methods.

#### S1.1 Low-rank biological structure

We impose the following two spiked-matrix models.

**Assumption S1.1.** The matrices $X$ and $Y'$ satisfy

$$
\begin{aligned}
X &= U_X \Lambda_X Y^\top + \tau_X W_X, \\
Y' &= U_Y \Lambda_Y Y^\top + \tau_{Y'} W_{Y'},
\end{aligned}
\tag{S1.1}
$$

where $U_X \in \mathbb{R}^{p \times r}$, $U_Y \in \mathbb{R}^{p_Y \times r}$, $Y \in \mathbb{R}^{n \times r}$ are deterministic matrices with orthonormal columns:

$$
U_X^\top U_X = U_Y^\top U_Y = Y^\top Y = I_r.
$$

The signal-strength matrices are

$$
\Lambda_X = \operatorname{diag}(\lambda_{X,1}, \ldots, \lambda_{X,r}), \qquad \Lambda_Y = \operatorname{diag}(\lambda_{Y,1}, \ldots, \lambda_{Y,r}),
$$

with strictly positive diagonal entries, and $\tau_X, \tau_{Y'} > 0$ are the noise levels.

The noise matrices $W_X \in \mathbb{R}^{p \times n}$ and $W_{Y'} \in \mathbb{R}^{p_Y \times n}$ are independent, with independent entries satisfying

$$
(W_X)_{ij} \sim \mathcal{N}\left(0, \frac{1}{p}\right), \qquad (W_{Y'})_{ij} \sim \mathcal{N}\left(0, \frac{1}{p_Y}\right).
$$

The columns of $Y$ represent the shared latent cell-level directions, whereas $U_X$ and $U_Y$ contain the corresponding modality loading directions.

**Assumption S1.2.** As $n \to \infty$, the dimensions $p = p_n$ and $p_Y = p_{Y,n}$ satisfy

$$
\frac{p_n}{n} \longrightarrow c_X \in (0, \infty), \qquad \frac{p_{Y,n}}{n} \longrightarrow c_Y \in (0, \infty).
$$

The latent rank $r$ remains fixed.

Given measurable representation-learning maps

$$
f_{X,n} : \mathbb{R}^{p \times n} \longrightarrow \mathbb{R}^{n \times D_X}, \qquad f_{Y,n} : \mathbb{R}^{p_Y \times n} \longrightarrow \mathbb{R}^{n \times D_Y},
$$

we have the cell representations

$$
H_X = f_{X,n}(X) \in \mathbb{R}^{n \times D_X}, \qquad H_Y = f_{Y,n}(Y') \in \mathbb{R}^{n \times D_Y}.
$$

Our objective is to quantify the biological information about the target representation $H_Y$ that is retained by $H_X$.

#### S1.2 Performance metric

To evaluate the learned representation $H_X$, we compare it with the matched target representation $H_Y$ across the same $n$ cells. We assume that both representations have been centered across cells. Their sample joint covariance matrix is

$$\widehat{\Sigma}_{(H_X,H_Y)} = \frac{1}{n} \begin{pmatrix} H_X^\top \\ H_Y^\top \end{pmatrix} \begin{pmatrix} H_X & H_Y \end{pmatrix} = \begin{pmatrix} \widehat{\Sigma}_{H_X} & \widehat{\Sigma}_{H_X H_Y} \\ \widehat{\Sigma}_{H_X H_Y}^\top & \widehat{\Sigma}_{H_Y} \end{pmatrix}, \tag{S1.2}$$

where

$$\widehat{\Sigma}_{H_X} = \frac{1}{n} H_X^\top H_X, \qquad \widehat{\Sigma}_{H_Y} = \frac{1}{n} H_Y^\top H_Y, \qquad \widehat{\Sigma}_{H_X H_Y} = \frac{1}{n} H_X^\top H_Y.$$

**Definition S1.1.** Suppose that $\widehat{\Sigma}_{(H_X,H_Y)}$ is positive definite. We define the empirical Gaussian information score between $H_X$ and $H_Y$ by

$$I(H_X, H_Y) = \frac{1}{2} \log \frac{\det(\widehat{\Sigma}_{H_X}) \det(\widehat{\Sigma}_{H_Y})}{\det(\widehat{\Sigma}_{(H_X,H_Y)})}. \tag{S1.3}$$

**Proposition S1.1** (Second-moment representation)**.** *Under the conditions of Definition S1.1, define the cross-covariance matrix*

$$\widehat{R} = \widehat{\Sigma}_{H_X}^{-1/2} \widehat{\Sigma}_{H_X H_Y} \widehat{\Sigma}_{H_Y}^{-1/2}.$$

*Then*

$$\begin{aligned} I(H_X, H_Y) &= -\frac{1}{2} \log \det \left( I_{D_X} - \widehat{R} \widehat{R}^\top \right) \\ &= -\frac{1}{2} \log \det \left( I_{D_Y} - \widehat{R}^\top \widehat{R} \right). \end{aligned} \tag{S1.4}$$

*Because $H_X$ and $H_Y$ are centered, $\widehat{R}$ is their standardized empirical cross-second-moment matrix. So $I(H_X, H_Y)$ depends only on the empirical second-order structure of the two representations.*

*Proof.* By the block-determinant identity,

$$\det\big(\widehat{\Sigma}_{(H_X,H_Y)}\big) = \det(\widehat{\Sigma}_{H_X}) \det(\widehat{\Sigma}_{H_Y}) \det \left( I_{D_X} - \widehat{R} \widehat{R}^\top \right).$$

Substitution into (S1.3) gives the first equality. The second follows from

$$\det(I_{D_X} - \widehat{R} \widehat{R}^\top) = \det(I_{D_Y} - \widehat{R}^\top \widehat{R}).$$

$\square$

**Corollary S1.1.** *Under the conditions of Definition S1.1,*

$$I(H_X, H_Y) = 0 \quad \Longleftrightarrow \quad \widehat{\Sigma}_{H_X H_Y} = 0.$$

*Indeed, when $\widehat{\Sigma}_{H_X H_Y} = 0$, the joint covariance matrix is block diagonal:*

$$\widehat{\Sigma}_{(H_X,H_Y)} = \begin{pmatrix} \widehat{\Sigma}_{H_X} & 0 \\ 0 & \widehat{\Sigma}_{H_Y} \end{pmatrix}.$$

*Consequently,*

$$\det\big(\widehat{\Sigma}_{(H_X,H_Y)}\big) = \det(\widehat{\Sigma}_{H_X}) \det(\widehat{\Sigma}_{H_Y}),$$

*so the determinant ratio in* (S1.3) *equals one and $I(H_X, H_Y) = 0$.*

**Proposition S1.2** (Gaussian special case)**.** *Let $(h_X, h_Y)$ be a jointly Gaussian random vector with positive-definite population covariance matrix*

$$\Sigma_{(h_X,h_Y)} = \begin{pmatrix} \Sigma_{h_X} & \Sigma_{h_X h_Y} \\ \Sigma_{h_Y h_X} & \Sigma_{h_Y} \end{pmatrix}.$$

*Then the information score is*

$$I(h_X, h_Y) = \frac{1}{2} \log \frac{\det(\Sigma_{h_X}) \det(\Sigma_{h_Y})}{\det(\Sigma_{(h_X,h_Y)})}, \tag{S1.5}$$

*and it is exactly the mutual information between $h_X$ and $h_Y$.*

*Proof.* For a Gaussian random vector $h$,

$$\mathrm{h}(h) = \frac{1}{2} \log \left( (2\pi e)^{\dim(h)} \det(\Sigma_h) \right).$$

Substituting this identity into

$$I(h_X, h_Y) = \mathrm{h}(h_X) + \mathrm{h}(h_Y) - \mathrm{h}(h_X, h_Y)$$

gives (S1.5). □

*Remark* S1.1*.* For a general joint distribution, mutual information depends on the full joint distribution and is not determined by covariance alone. Therefore, the empirical information score should generally be interpreted as a covariance-based second-order dependence measure. A jointly Gaussian distribution, however, is completely determined by its mean and covariance matrix. Since mutual information is unchanged by shifts in the mean, the covariance-based expression in (S1.5) captures the full dependence and therefore coincides with the true mutual information.

### S2 PCA representations under the spiked model

We first derive an exact formula for the PCA representations. Let

$$X = \sum_{j=1}^{p \wedge n} \widehat{\mu}_{X,j} \widehat{u}_{X,j} \widehat{v}_{X,j}^{\top}, \qquad \widehat{\mu}_{X,1} \geq \widehat{\mu}_{X,2} \geq \cdots \geq 0, \tag{S2.1}$$

be the singular value decomposition of $X$, where $\widehat{u}_{X,j} \in \mathbb{R}^p$, $\widehat{v}_{X,j} \in \mathbb{R}^n$, and $\widehat{\mu}_{X,j}$ is the $j$-th singular value.

Similarly, let

$$Y' = \sum_{j=1}^{p_Y \wedge n} \widehat{\mu}_{Y,j} \widehat{u}_{Y,j} \widehat{v}_{Y,j}^{\top}, \qquad \widehat{\mu}_{Y,1} \geq \widehat{\mu}_{Y,2} \geq \cdots \geq 0, \tag{S2.2}$$

be the singular value decomposition of $Y'$, where $\widehat{u}_{Y,j} \in \mathbb{R}^{p_Y}$, $\widehat{v}_{Y,j} \in \mathbb{R}^n$, and $\widehat{\mu}_{Y,j}$ is the $j$-th singular value. Fix

$$r \leq \min\{\operatorname{rank}(X), \operatorname{rank}(Y')\}$$

and retain the first $r$ components of each matrix. Define

$$\widehat{U}_X = (\widehat{u}_{X,1}, \ldots, \widehat{u}_{X,r}), \qquad \widehat{V}_X = (\widehat{v}_{X,1}, \ldots, \widehat{v}_{X,r}), \qquad \widehat{\Lambda}_X = \operatorname{diag}(\widehat{\mu}_{X,1}, \ldots, \widehat{\mu}_{X,r}),$$

and

$$\widehat{U}_Y = (\widehat{u}_{Y,1}, \ldots, \widehat{u}_{Y,r}), \qquad \widehat{V}_Y = (\widehat{v}_{Y,1}, \ldots, \widehat{v}_{Y,r}), \qquad \widehat{\Lambda}_Y = \operatorname{diag}(\widehat{\mu}_{Y,1}, \ldots, \widehat{\mu}_{Y,r}).$$

In this section, we take $H_X$ and $H_Y$ to be the PCA representations

$$H_X = X^\top \widehat{U}_X = \widehat{V}_X \widehat{\Lambda}_X, \qquad H_Y = Y'^\top \widehat{U}_Y = \widehat{V}_Y \widehat{\Lambda}_Y, \tag{S2.3}$$

where

$$H_X, H_Y \in \mathbb{R}^{n \times r}.$$

We assume that

$$\operatorname{rank} \begin{pmatrix} H_X^\top \\ H_Y^\top \end{pmatrix} = 2r. \tag{S2.4}$$

This condition implies that $\widehat{\Sigma}_{(H_X, H_Y)}$ is positive definite.

Define

$$P_{H_Y} = H_Y (H_Y^\top H_Y)^{-1} H_Y^\top = \widehat{V}_Y \widehat{V}_Y^\top, \tag{S2.5}$$

which is the orthogonal projection onto the column space of $H_Y$. Define

$$\widehat{\rho}_j = \sigma_j \left( \widehat{V}_X^\top \widehat{V}_Y \right), \qquad j = 1, \ldots, r. \tag{S2.6}$$

**Proposition S2.1.** *Under the above conditions, the empirical Gaussian information score between the PCA representations $H_X$ and $H_Y$ is given by*

$$\widehat{I}(H_X, H_Y) = \frac{1}{2} \log \frac{1}{\det \left( I_r - \widehat{V}_X^\top P_{H_Y} \widehat{V}_X \right)} = -\frac{1}{2} \sum_{j=1}^{r} \log \left( 1 - \widehat{\rho}_j^2 \right), \tag{S2.7}$$

*where*

$$0 \leq \widehat{\rho}_j < 1, \qquad j = 1, \ldots, r.$$

*Proof.* Since

$$H_X = \widehat{V}_X \widehat{\Lambda}_X, \qquad H_Y = \widehat{V}_Y \widehat{\Lambda}_Y,$$

and

$$\widehat{V}_X^\top \widehat{V}_X = \widehat{V}_Y^\top \widehat{V}_Y = I_r,$$

we have

$$H_X^\top H_X = \widehat{\Lambda}_X^2, \qquad H_Y^\top H_Y = \widehat{\Lambda}_Y^2. \tag{S2.8}$$

So

$$\widehat{\Sigma}_{H_X} = \frac{1}{n} \widehat{\Lambda}_X^2, \qquad \widehat{\Sigma}_{H_Y} = \frac{1}{n} \widehat{\Lambda}_Y^2,$$

and

$$\widehat{\Sigma}_{H_X H_Y} = \frac{1}{n} \widehat{\Lambda}_X \widehat{V}_X^\top \widehat{V}_Y \widehat{\Lambda}_Y.$$

By (S2.4), $\widehat{\Sigma}_{(H_X, H_Y)}$ is positive definite. Applying the Schur complement formula gives

$$\begin{aligned}
\det\bigl(\widehat{\Sigma}_{(H_X, H_Y)}\bigr) &= \det(\widehat{\Sigma}_{H_Y}) \det \left( \widehat{\Sigma}_{H_X} - \widehat{\Sigma}_{H_X H_Y} \widehat{\Sigma}_{H_Y}^{-1} \widehat{\Sigma}_{H_Y H_X} \right) \\
&= \det(\widehat{\Sigma}_{H_Y}) \det \left[ \frac{1}{n} \widehat{\Lambda}_X \left( I_r - \widehat{V}_X^\top \widehat{V}_Y \widehat{V}_Y^\top \widehat{V}_X \right) \widehat{\Lambda}_X \right] \\
&= \det(\widehat{\Sigma}_{H_Y}) \det(\widehat{\Sigma}_{H_X}) \det \left( I_r - \widehat{V}_X^\top P_{H_Y} \widehat{V}_X \right).
\end{aligned} \tag{S2.9}$$

Substituting this identity into Definition S1.1 yields

$$\widehat{I}(H_X, H_Y) = \frac{1}{2} \log \frac{1}{\det\left(I_r - \widehat{V}_X^\top P_{H_Y} \widehat{V}_X\right)}. \tag{S2.10}$$

Let

$$C = \widehat{V}_X^\top \widehat{V}_Y.$$

Then

$$CC^\top = \widehat{V}_X^\top \widehat{V}_Y \widehat{V}_Y^\top \widehat{V}_X = \widehat{V}_X^\top P_{H_Y} \widehat{V}_X. \tag{S2.11}$$

So the eigenvalues of $\widehat{V}_X^\top P_{H_Y} \widehat{V}_X$ are $\widehat{\rho}_1^2, \ldots, \widehat{\rho}_r^2$. Since $\widehat{\Sigma}_{(H_X, H_Y)}$ is positive definite, its Schur complement is positive definite:

$$\frac{1}{n} \widehat{\Lambda}_X \left(I_r - \widehat{V}_X^\top P_{H_Y} \widehat{V}_X\right) \widehat{\Lambda}_X \succ 0.$$

Since $\widehat{\Lambda}_X$ is invertible,

$$I_r - \widehat{V}_X^\top P_{H_Y} \widehat{V}_X \succ 0.$$

With

$$\widehat{V}_X^\top P_{H_Y} \widehat{V}_X = CC^\top \succeq 0,$$

we have

$$0 \leq \widehat{\rho}_j < 1, \qquad j = 1, \ldots, r.$$

So

$$\det\left(I_r - \widehat{V}_X^\top P_{H_Y} \widehat{V}_X\right) = \prod_{j=1}^{r} \left(1 - \widehat{\rho}_j^2\right).$$

Combining this identity with (S2.10) gives

$$\widehat{I}(H_X, H_Y) = -\frac{1}{2} \sum_{j=1}^{r} \log\left(1 - \widehat{\rho}_j^2\right).$$

□

### S3 Asymptotic analysis under the spiked model

In this section, we derive the asymptotic limit of the PCA information in Proposition S2.1 under Assumptions S1.1 and S1.2. By Proposition S2.1, it is enough to study the matrix

$$\widehat{V}_X^\top P_{H_Y} \widehat{V}_X = \widehat{V}_X^\top \widehat{V}_Y \widehat{V}_Y^\top \widehat{V}_X.$$

We first study how well the empirical PCA directions $\widehat{V}_X$ and $\widehat{V}_Y$ recover the shared factors $Y$. We then derive the limit of $\widehat{V}_X^\top P_{H_Y} \widehat{V}_X$ and the resulting limit of $\widehat{I}(H_X, H_Y)$. All limits below are taken as $n \to \infty$ under the high-dimensional setting.

#### S3.1 Recovery of the shared factors

We study how well the empirical right singular vectors recover the shared cell-level factors $Y$. We first consider $X$; the same argument applies to $Y'$.

Write $Y = (y_1, \ldots, y_r)$, and define the normalized signal strengths by

$$\omega_{X,k} = \frac{\lambda_{X,k}}{\tau_X}, \qquad k = 1, \ldots, r, \tag{S3.1}$$

and

$$\omega_{Y,k} = \frac{\lambda_{Y,k}}{\tau_{Y'}}, \qquad k = 1, \ldots, r. \tag{S3.2}$$

*Remark* S3.1 (BBP phase transition)*.* Under the normalization $\mathrm{Var}\big((W_X)_{ij}\big) = \frac{1}{p}$, the squared singular values of $W_X$ asymptotically follow the Marchenko–Pastur law, whose upper edge is $\left(1 + c_X^{-1/2}\right)^2$.

After rescaling the singular-vector results of Ding (2020, Theorem 2.3), the critical value of the normalized spike $\omega_{X,k}$ is $\omega_{X,k} = c_X^{-1/4}$.

If $\omega_{X,k} < c_X^{-1/4}$, the corresponding empirical singular value does not separate from the noise spectrum, and

$$\left|\widehat{v}_{X,k}^{\top} y_k\right|^2 \xrightarrow{\mathbb{P}} 0.$$

If $\omega_{X,k} > c_X^{-1/4}$, the empirical singular value separates from the noise spectrum, and $\widehat{v}_{X,k}$ has a nonzero limiting alignment with $y_k$.

This sharp change at $c_X^{-1/4}$ is called a BBP phase transition. Analogously, the critical value for the $k$-th normalized spike of $Y'$ is $\omega_{Y,k} = c_Y^{-1/4}$.

**Assumption S3.1.** For each $a \in \{X, Y\}$, the normalized signal strengths satisfy

$$\omega_{a,1} > \cdots > \omega_{a,r} > 0.$$

Moreover, there exists a constant $\delta > 0$ such that

$$|\omega_{a,j} - \omega_{a,k}| \geq \delta, \qquad j \neq k, \qquad a \in \{X, Y\},$$

and

$$\left|\omega_{a,k} - c_a^{-1/4}\right| \geq \delta, \qquad k = 1, \ldots, r, \qquad a \in \{X, Y\}.$$

Assumption S3.1 ensures that the spikes are distinct and bounded away from their BBP thresholds. Following Ding (2020, Theorem 2.3), we define the asymptotic PCA recovery coefficients, which measure the limiting overlap between the empirical PCA directions and the corresponding true factor directions.

For $k = 1, \ldots, r$, define

$$\theta_{X,k} = \begin{cases} \dfrac{c_X \omega_{X,k}^4 - 1}{\omega_{X,k}^2 (c_X \omega_{X,k}^2 + 1)}, & \omega_{X,k} > c_X^{-1/4}, \\ 0, & \omega_{X,k} < c_X^{-1/4}, \end{cases} \tag{S3.3}$$

and

$$\theta_{Y,k} = \begin{cases} \dfrac{c_Y \omega_{Y,k}^4 - 1}{\omega_{Y,k}^2 (c_Y \omega_{Y,k}^2 + 1)}, & \omega_{Y,k} > c_Y^{-1/4}, \\ 0, & \omega_{Y,k} < c_Y^{-1/4}. \end{cases} \tag{S3.4}$$

The following proposition shows that $\theta_{X,k}$ and $\theta_{Y,k}$ are precisely the limiting squared overlap between the empirical PCA directions and the corresponding true factor direction $y_k$.

**Proposition S3.1.** *Under Assumptions S1.1, S1.2, and S3.1, for every $j, k = 1, \ldots, r$,*

$$\left|\widehat{v}_{X,j}^{\top} y_k\right|^2 \xrightarrow{\mathbb{P}} \delta_{jk}\theta_{X,k}, \qquad \left|\widehat{v}_{Y,j}^{\top} y_k\right|^2 \xrightarrow{\mathbb{P}} \delta_{jk}\theta_{Y,k}, \tag{S3.5}$$

*where $\delta_{jk}$ is the Kronecker delta.*

*Proof.* We first prove the result for $X$. Let

$$c_{X,n} = \frac{p_n}{n}.$$

Multiplication by a positive scalar does not change the singular vectors. Define

$$\widetilde{X} = \sqrt{c_{X,n}} \frac{X}{\tau_X}.$$

Using $\omega_{X,k} = \lambda_{X,k}/\tau_X$, we have

$$\widetilde{X} = U_X \operatorname{diag}\left(\sqrt{c_{X,n}}\,\omega_{X,1}, \ldots, \sqrt{c_{X,n}}\,\omega_{X,r}\right) Y^{\top} + \widetilde{W}_X, \tag{S3.6}$$

where

$$\widetilde{W}_X = \sqrt{c_{X,n}}\, W_X.$$

Since

$$\operatorname{Var}\bigl((W_X)_{ij}\bigr) = \frac{1}{p_n},$$

we have

$$\operatorname{Var}\bigl((\widetilde{W}_X)_{ij}\bigr) = c_{X,n} \frac{1}{p_n} = \frac{1}{n}.$$

Thus, (S3.6) has the noise normalization used by Ding (2020). In Ding's notation, set

$$M = p_n, \qquad N = n, \qquad v_k = y_k, \qquad \widetilde{v}_j = \widehat{v}_{X,j}.$$

The dimension ratio is

$$\frac{N}{M} = \frac{n}{p_n} = \frac{1}{c_{X,n}} \longrightarrow \frac{1}{c_X},$$

and the $k$-th spike in (S3.6) is

$$\widetilde{\omega}_{X,k,n} = \sqrt{c_{X,n}}\,\omega_{X,k} \longrightarrow \sqrt{c_X}\,\omega_{X,k}.$$

Ding's critical value is

$$\left(\frac{N}{M}\right)^{-1/4} = c_{X,n}^{1/4}.$$

Therefore,

$$\widetilde{\omega}_{X,k,n} > c_{X,n}^{1/4} \quad \Longleftrightarrow \quad \omega_{X,k} > c_{X,n}^{-1/4}.$$

Since $c_{X,n} \to c_X$, the limiting threshold is $c_X^{-1/4}$.

Suppose first that $\omega_{X,k} > c_X^{-1/4}$. By Assumption S3.1, the $k$-th spike is separated from the threshold and from the other spikes. Theorem 2.3 of Ding (2020) therefore gives

$$\left|\widehat{v}_{X,k}^{\top} y_k\right|^2 \xrightarrow{\mathbb{P}} \frac{(\sqrt{c_X}\,\omega_{X,k})^4 - c_X}{(\sqrt{c_X}\,\omega_{X,k})^2\left((\sqrt{c_X}\,\omega_{X,k})^2 + 1\right)}.$$

Simplifying the right-hand side yields

$$\left|\widehat{v}_{X,k}^{\top} y_k\right|^2 \xrightarrow{\mathbb{P}} \frac{c_X\omega_{X,k}^4 - 1}{\omega_{X,k}^2(c_X\omega_{X,k}^2 + 1)} = \theta_{X,k}.$$

For $j \neq k$, the same theorem gives

$$\left|\widehat{v}_{X,j}^{\top} y_k\right|^2 \xrightarrow{\mathbb{P}} 0.$$

If $\omega_{X,k} < c_X^{-1/4}$, the non-outlier bounds in the same theorem give

$$\left|\widehat{v}_{X,j}^{\top} y_k\right|^2 \xrightarrow{\mathbb{P}} 0, \qquad j = 1, \ldots, r.$$

This proves the first convergence in (S3.5).

Applying the same argument with

$$(X, p_n, c_X, \tau_X, U_X) \quad \text{replaced by} \quad (Y', p_{Y,n}, c_Y, \tau_{Y'}, U_Y)$$

proves

$$\left|\widehat{v}_{Y,j}^{\top} y_k\right|^2 \xrightarrow{\mathbb{P}} \delta_{jk}\theta_{Y,k},$$

which proves the second convergence in (S3.5). $\square$

*Remark* S3.2. The quantities $\theta_{X,k}$ and $\theta_{Y,k}$ are the limiting squared cosines between the empirical PCA directions and the corresponding shared factor $y_k$. The square removes the arbitrary sign of a singular vector. For $a \in \{X, Y\}$, if $\omega_{a,k} < c_a^{-1/4}$, then $\theta_{a,k} = 0$; if $\omega_{a,k} > c_a^{-1/4}$, then $\theta_{a,k} > 0$. Moreover,

$$\theta_{a,k} \longrightarrow 1 \qquad \text{as } \omega_{a,k} \longrightarrow \infty.$$

#### S3.2 Limit of the target projection

Define

$$\Theta_X = \operatorname{diag}(\theta_{X,1}, \ldots, \theta_{X,r}), \qquad \Theta_Y = \operatorname{diag}(\theta_{Y,1}, \ldots, \theta_{Y,r}).$$

Let

$$P_Y = YY^{\top}, \qquad P_Y^{\perp} = I_n - P_Y,$$

and define

$$A_X = Y^{\top}\widehat{V}_X, \qquad A_Y = Y^{\top}\widehat{V}_Y,$$

and

$$R_X = P_Y^{\perp}\widehat{V}_X, \qquad R_Y = P_Y^{\perp}\widehat{V}_Y.$$

Then

$$\widehat{V}_X = YA_X + R_X, \qquad \widehat{V}_Y = YA_Y + R_Y, \tag{S3.7}$$

where

$$Y^{\top}R_X = 0, \qquad Y^{\top}R_Y = 0.$$

**Lemma S3.1.** *Under Assumption S1.1,*

$$\left\| R_X^\top R_Y \right\|_{\mathrm{F}} \xrightarrow{\mathbb{P}} 0. \tag{S3.8}$$

*Proof.* Write

$$R_X = (r_{X,1}, \ldots, r_{X,r}), \qquad R_Y = (r_{Y,1}, \ldots, r_{Y,r}).$$

Since $W_X$ and $W_{Y'}$ are independent, $R_X$ and $R_Y$ are independent. We can fix $k \in \{1, \ldots, r\}$, and define $M_{Y,k} = \mathbb{E}\left[ r_{Y,k} r_{Y,k}^\top \right]$. Let $O \in \mathbb{R}^{n \times n}$ be any orthogonal matrix satisfying $OY = Y$. Since the entries of $W_{Y'}$ are Gaussian, $W_{Y'} O \overset{d}{=} W_{Y'}$. Moreover, $Y^\top O = Y^\top$, so

$$Y' O = U_Y \Lambda_Y Y^\top + \tau_{Y'} W_{Y'} O \overset{d}{=} Y'.$$

Therefore, the distribution of the right singular vectors of $Y'$ is invariant under $O^\top$, up to their arbitrary signs. It follows that

$$O^\top M_{Y,k} O = M_{Y,k}.$$

Since $r_{Y,k} \in \mathrm{col}(Y)^\perp$, invariance under all such $O$ implies

$$M_{Y,k} = \alpha_{Y,k} P_Y^\perp$$

for some $\alpha_{Y,k} \geq 0$. Taking traces gives

$$(n - r)\alpha_{Y,k} = \mathbb{E}\| r_{Y,k} \|^2 \leq 1.$$

So

$$0 \leq \alpha_{Y,k} \leq \frac{1}{n - r}.$$

By the independence of $R_X$ and $R_Y$, for every $j, k$,

$$\begin{aligned}
\mathbb{E}\left[ \left( r_{X,j}^\top r_{Y,k} \right)^2 \right] &= \mathbb{E}\left[ r_{X,j}^\top M_{Y,k} r_{X,j} \right] \\
&= \alpha_{Y,k} \mathbb{E}\left[ r_{X,j}^\top P_Y^\perp r_{X,j} \right] \\
&\leq \frac{1}{n - r}.
\end{aligned}$$

So

$$\mathbb{E}\left\| R_X^\top R_Y \right\|_{\mathrm{F}}^2 = \sum_{j=1}^{r} \sum_{k=1}^{r} \mathbb{E}\left[ \left( r_{X,j}^\top r_{Y,k} \right)^2 \right] \leq \frac{r^2}{n - r}.$$

Since $r$ is fixed,

$$\frac{r^2}{n - r} \longrightarrow 0.$$

Equation (S3.8) follows from Markov's inequality. □

**Proposition S3.2.** *Under Assumptions S1.1, S1.2, and S3.1,*

$$\left\| \widehat{V}_X^\top \widehat{V}_Y \widehat{V}_Y^\top \widehat{V}_X - \Theta_X \Theta_Y \right\|_{\mathrm{F}} \xrightarrow{\mathbb{P}} 0. \tag{S3.9}$$

*Equivalently,*

$$\widehat{V}_X^\top \widehat{V}_Y \widehat{V}_Y^\top \widehat{V}_X \xrightarrow{\mathbb{P}} \mathrm{diag}\left( \theta_{X,1}\theta_{Y,1}, \ldots, \theta_{X,r}\theta_{Y,r} \right). \tag{S3.10}$$

*Consequently, for* $k = 1, \ldots, r$,

$$\widehat{\rho}_k^2 \xrightarrow{\mathbb{P}} \theta_{X,k}\theta_{Y,k}. \tag{S3.11}$$

*Proof.* Let

$$C_n = \widehat{V}_X^\top \widehat{V}_Y.$$

Write

$$R_X = (r_{X,1}, \ldots, r_{X,r}), \qquad R_Y = (r_{Y,1}, \ldots, r_{Y,r}).$$

By (S3.7),

$$\begin{aligned} C_n &= (Y A_X + R_X)^\top (Y A_Y + R_Y) \\ &= A_X^\top A_Y + R_X^\top R_Y, \end{aligned} \tag{S3.12}$$

because

$$Y^\top Y = I_r, \qquad Y^\top R_X = Y^\top R_Y = 0.$$

For every $j, k = 1, \ldots, r$,

$$(C_n)_{jk} = \sum_{\ell=1}^{r} (A_X)_{\ell j} (A_Y)_{\ell k} + r_{X,j}^\top r_{Y,k}. \tag{S3.13}$$

By Lemma S3.1,

$$r_{X,j}^\top r_{Y,k} \xrightarrow{\mathbb{P}} 0.$$

Moreover, Proposition S3.1 gives

$$|(A_X)_{\ell j}|^2 \xrightarrow{\mathbb{P}} \delta_{\ell j} \theta_{X,\ell}, \qquad |(A_Y)_{\ell k}|^2 \xrightarrow{\mathbb{P}} \delta_{\ell k} \theta_{Y,\ell}.$$

Suppose that $j \neq k$. For every $\ell$, at least one of $(A_X)_{\ell j}$ and $(A_Y)_{\ell k}$ converges in probability to zero. By (S3.13),

$$(C_n)_{jk} \xrightarrow{\mathbb{P}} 0, \qquad j \neq k. \tag{S3.14}$$

Now let $j = k$. All terms in (S3.13) with $\ell \neq k$ converge in probability to zero.

$$(C_n)_{kk} - (A_X)_{kk} (A_Y)_{kk} \xrightarrow{\mathbb{P}} 0.$$

Since all inner products are bounded in absolute value by one,

$$(C_n)_{kk}^2 - (A_X)_{kk}^2 (A_Y)_{kk}^2 \xrightarrow{\mathbb{P}} 0.$$

By Proposition S3.1,

$$(A_X)_{kk}^2 \xrightarrow{\mathbb{P}} \theta_{X,k}, \qquad (A_Y)_{kk}^2 \xrightarrow{\mathbb{P}} \theta_{Y,k}.$$

Therefore,

$$(C_n)_{kk}^2 \xrightarrow{\mathbb{P}} \theta_{X,k} \theta_{Y,k}. \tag{S3.15}$$

Define

$$M_n = C_n C_n^\top.$$

For each $k = 1, \ldots, r$,

$$(M_n)_{kk} = \sum_{\ell=1}^{r} (C_n)_{k\ell}^2.$$

By (S3.14) and (S3.15),

$$(M_n)_{kk} \xrightarrow{\mathbb{P}} \theta_{X,k} \theta_{Y,k}. \tag{S3.16}$$

For $j \neq k$,

$$(M_n)_{jk} = \sum_{\ell=1}^{r} (C_n)_{j\ell}(C_n)_{k\ell}.$$

For every $\ell$, at least one of $(C_n)_{j\ell}$ and $(C_n)_{k\ell}$ is an off-diagonal entry. Hence,

$$(M_n)_{jk} \xrightarrow{\mathbb{P}} 0, \qquad j \neq k. \tag{S3.17}$$

Combining (S3.16) and (S3.17) gives

$$(M_n)_{jk} \xrightarrow{\mathbb{P}} \delta_{jk}\theta_{X,k}\theta_{Y,k}.$$

Since $r$ is fixed, this entrywise convergence implies

$$M_n \xrightarrow{\mathbb{P}} \operatorname{diag}\left(\theta_{X,1}\theta_{Y,1}, \ldots, \theta_{X,r}\theta_{Y,r}\right).$$

So

$$M_n = C_n C_n^\top = \widehat{V}_X^\top \widehat{V}_Y \widehat{V}_Y^\top \widehat{V}_X = \widehat{V}_X^\top P_{H_Y} \widehat{V}_X.$$

This proves (S3.9).

The eigenvalues of $M_n$ are $\widehat{\rho}_1^2, \ldots, \widehat{\rho}_r^2$. Since the ordered eigenvalues of a symmetric matrix are continuous functions of its entries, they converge to the ordered eigenvalues of

$$\operatorname{diag}\left(\theta_{X,1}\theta_{Y,1}, \ldots, \theta_{X,r}\theta_{Y,r}\right).$$

The recovery coefficients are nonincreasing in $k$, so

$$\theta_{X,1}\theta_{Y,1} \geq \cdots \geq \theta_{X,r}\theta_{Y,r}.$$

Therefore,

$$\widehat{\rho}_k^2 \xrightarrow{\mathbb{P}} \theta_{X,k}\theta_{Y,k}, \qquad k = 1, \ldots, r.$$

$\square$

#### S3.3 Asymptotic Gaussian information score

We now combine Proposition S2.1 and Proposition S3.2 to obtain the asymptotic PCA information.

**Theorem S3.1.** *Under Assumptions S1.1, S1.2, S3.1, and condition* (S2.4)*, the information score can be defined as*

$$I(H_X, H_Y) = -\frac{1}{2} \sum_{k=1}^{r} \log\left(1 - \theta_{X,k}\theta_{Y,k}\right). \tag{S3.18}$$

*Proof.* Define

$$M_n = \widehat{V}_X^\top P_{H_Y} \widehat{V}_X$$

and

$$M_\infty = \Theta_X \Theta_Y = \operatorname{diag}\left(\theta_{X,1}\theta_{Y,1}, \ldots, \theta_{X,r}\theta_{Y,r}\right).$$

By Proposition S3.2,

$$\|M_n - M_\infty\|_{\mathrm{F}} \xrightarrow{\mathbb{P}} 0. \tag{S3.19}$$

For $a \in \{X, Y\}$, if $\omega_{a,k} < c_a^{-1/4}$, then

$$\theta_{a,k} = 0.$$

If $\omega_{a,k} > c_a^{-1/4}$, then

$$\theta_{a,k} = \frac{c_a\omega_{a,k}^4 - 1}{\omega_{a,k}^2(c_a\omega_{a,k}^2 + 1)}.$$

$$\begin{aligned}
1 - \theta_{a,k} &= 1 - \frac{c_a\omega_{a,k}^4 - 1}{\omega_{a,k}^2(c_a\omega_{a,k}^2 + 1)} \\
&= \frac{\omega_{a,k}^2 + 1}{\omega_{a,k}^2(c_a\omega_{a,k}^2 + 1)} > 0.
\end{aligned}$$

So

$$0 \leq \theta_{a,k} < 1, \qquad a \in \{X, Y\},$$

and

$$0 \leq \theta_{X,k}\theta_{Y,k} < 1.$$

It follows that

$$I_r - M_\infty \succ 0$$

and

$$\det(I_r - M_\infty) = \prod_{k=1}^{r} (1 - \theta_{X,k}\theta_{Y,k}) > 0. \tag{S3.20}$$

By (S3.19) and continuity of the determinant,

$$\det(I_r - M_n) \xrightarrow{\mathbb{P}} \det(I_r - M_\infty).$$

Since the limit in (S3.20) is strictly positive, continuity of the logarithm gives

$$-\frac{1}{2}\log\det(I_r - M_n) \xrightarrow{\mathbb{P}} -\frac{1}{2}\log\det(I_r - M_\infty).$$

By Proposition S2.1,

$$\widehat{I}(H_X, H_Y) = -\frac{1}{2}\log\det(I_r - M_n).$$

So

$$\begin{aligned}
-\frac{1}{2}\log\det(I_r - M_\infty) &= -\frac{1}{2}\log\prod_{k=1}^{r} (1 - \theta_{X,k}\theta_{Y,k}) \\
&= -\frac{1}{2}\sum_{k=1}^{r} \log(1 - \theta_{X,k}\theta_{Y,k}).
\end{aligned}$$

This proves (S3.18). $\square$

Define the set of shared factors that are above the phase-transition threshold in both matrices by

$$\mathcal{K} = \left\{k \in \{1, \ldots, r\} : \omega_{X,k} > c_X^{-1/4} \text{ and } \omega_{Y,k} > c_Y^{-1/4}\right\}. \tag{S3.21}$$

**Corollary S3.1** (Joint phase transition)**.** *Under the conditions of Theorem S3.1,*

$$I_\infty = -\frac{1}{2}\sum_{k \in \mathcal{K}} \log\left[1 - \frac{(c_X\omega_{X,k}^4 - 1)(c_Y\omega_{Y,k}^4 - 1)}{\omega_{X,k}^2\omega_{Y,k}^2(c_X\omega_{X,k}^2 + 1)(c_Y\omega_{Y,k}^2 + 1)}\right]. \tag{S3.22}$$

*In particular,*

$$I_\infty = 0 \qquad \textit{if } \mathcal{K} = \varnothing.$$

*Proof.* By the definitions of $\theta_{X,k}$ and $\theta_{Y,k}$,

$$\theta_{X,k}\theta_{Y,k} > 0$$

if and only if

$$\omega_{X,k} > c_X^{-1/4} \qquad \text{and} \qquad \omega_{Y,k} > c_Y^{-1/4}.$$

Thus, only the indices in $\mathcal{K}$ contribute to (S3.18). Substituting (S3.3) and (S3.4) proves (S3.22). □

### S4 From molecular sampling noise to RMT signal strength

#### S4.1 Purpose and notation

This section expands the STAR Methods arguments for the RMT signal-to-noise ratio and its connection to single-cell sequencing depth. We follow the sequence from molecular sampling to entry-level noise, matrix-level signal and noise, and the RMT parameter $q_{X,k}$:

$$\text{count model} \longrightarrow \text{entry SNR} \longrightarrow \text{matrix SNR} \longrightarrow q_{X,k}(U). \tag{S4.1}$$

Here $p$ denotes the number of RNA features, $n$ the number of cells, and $U$ the expected UMI count per cell within the modeled feature set. The biological compositions and feature set are held fixed as depth varies. If depth is measured before feature filtering, a stable retained-molecule fraction can be absorbed into the depth-conversion coefficient. We use $d(U) = U/p_{\text{eff}}$ for the effective expression level per gene, matching the main text. Relations written with $\asymp$ describe scaling up to constants independent of depth in the stated regime.

#### S4.2 Count model

Let

$$C(U) = (C_{ji}(U)) \in \mathbb{N}^{p \times n} \tag{S4.2}$$

denote the raw RNA count matrix at expected UMI depth $U$ per cell. For cell $i$, let

$$\pi_i = (\pi_{1i}, \ldots, \pi_{pi}) \tag{S4.3}$$

be the relative RNA composition vector, so that

$$\pi_{ji} \geq 0, \qquad \sum_{j=1}^{p} \pi_{ji} = 1. \tag{S4.4}$$

The interpretation is that $\pi_{ji}$ is the probability that a randomly sampled molecule from cell $i$ belongs to gene $j$.

**Negative binomial and Poisson views.** A common model for single-cell UMI counts is the negative binomial model

$$C_{ji}(U) \sim \text{NB}(\mu_{ji}(U), \theta_j), \qquad \mu_{ji}(U) = U\pi_{ji}, \tag{S4.5}$$

with

$$\mathbb{E}[C_{ji}(U)] = \mu_{ji}(U), \tag{S4.6}$$

and

$$\mathrm{Var}(C_{ji}(U)) = \mu_{ji}(U) + \frac{\mu_{ji}^2(U)}{\theta_j}. \tag{S4.7}$$

The first term is the Poisson sampling variance from observing only a finite number of molecules. The second term is overdispersion; it can reflect biological heterogeneity, transcriptional bursting, cell-state variation, or other unmodeled structure.

For the depth-scaling adapter, we focus on the Poisson component

$$C_{ji}(U) \mid \pi_i \sim \mathrm{Poisson}(U\pi_{ji}). \tag{S4.8}$$

Conditional on the biological composition, Poisson sampling isolates the noise due to observing a finite number of molecules. Its variance changes linearly with depth. Overdispersion is not automatically biological signal: its allocation to signal or residual noise depends on the conditioning model. The derivation below focuses on Poisson sampling noise.

Under independent Poisson sampling, the total count in a cell has mean $U$ and is random. Conditioning on an exact total gives

$$C_{\cdot i} \mid \pi_i, U \sim \mathrm{Multinomial}(U, \pi_i), \qquad \mathrm{Cov}(C_{\cdot i} \mid \pi_i, U) = U\{\mathrm{diag}(\pi_i) - \pi_i \pi_i^\top\}. \tag{S4.9}$$

The entry variance is then $U\pi_{ji}(1 - \pi_{ji})$, with negative cross-gene covariances. Independent Poisson entries are an approximation to this fixed-total setting. Downsampling without replacement from an observed finite library also introduces a finite-population correction.

#### S4.3 Effective number of genes

For a fixed UMI budget $U$, the relevant question is how this budget is distributed across genes. If a cell spreads its molecules across many genes, then each gene receives only a small number of counts. If the expression profile is concentrated on fewer genes, then each active gene receives more counts.

We summarize this concentration by the effective number of expressed genes

$$p_{\mathrm{eff}}(i) = \frac{1}{\sum_{j=1}^{p} \pi_{ji}^2}. \tag{S4.10}$$

This is the inverse participation ratio of the composition vector $\pi_i$. It has two useful sanity checks.

If all genes are equally represented,

$$\pi_{ji} = \frac{1}{p}, \tag{S4.11}$$

then

$$p_{\mathrm{eff}}(i) = \frac{1}{p(1/p^2)} = p. \tag{S4.12}$$

In this case, the UMI budget is spread uniformly across all $p$ genes.

If the expression profile is concentrated on only $m$ genes, with each active gene having probability approximately $1/m$, then

$$p_{\mathrm{eff}}(i) \approx m. \tag{S4.13}$$

Thus $p_{\mathrm{eff}}(i)$ measures the effective number of genes sharing the sequencing budget, not necessarily the literal number of genes in the annotation.

Using this effective gene number as a characteristic expression scale, we approximate the modeled expressed entries by

$$\pi_{ji} \asymp \frac{1}{p_{\text{eff}}(i)}. \tag{S4.14}$$

Therefore

$$\mu_{ji}(U) = U\pi_{ji} \asymp \frac{U}{p_{\text{eff}}(i)}. \tag{S4.15}$$

The effective gene number does not imply that every gene has this expression probability. Indeed, $\sum_j \pi_{ji}^2$ is the average value of $\pi_{ji}$ when genes are sampled with probabilities $\pi_{ji}$. Using $1/p_{\text{eff}}$ as a representative entry scale therefore requires an approximation to the expression profile; it is not a uniform bound on all genes.

#### S4.4 Effective expression level per gene

This motivates the effective expression level per gene

$$d_i(U) = \frac{U}{p_{\text{eff}}(i)}. \tag{S4.16}$$

The total UMI count $U$ measures how many molecules are sampled from the cell. The effective gene count $p_{\text{eff}}(i)$ measures how many genes are sharing that sampling budget. Their ratio is the typical number of sampled molecules per effectively expressed gene.

When the effective gene number is approximately stable across cells, we write

$$p_{\text{eff}}(i) \asymp p_{\text{eff}}, \qquad d(U) = \frac{U}{p_{\text{eff}}}. \tag{S4.17}$$

This quantity is the natural entry-level sequencing-depth parameter. Increasing $U$ increases $d$, while increasing effective gene number $p_{\text{eff}}$ decreases it.

#### S4.5 Entry-level SNR in the count model

Under the Poisson approximation,

$$\mathbb{E}[C_{ji}(U) \mid \pi_i] = \mu_{ji}(U), \tag{S4.18}$$

and

$$\text{Var}(C_{ji}(U) \mid \pi_i) = \mu_{ji}(U). \tag{S4.19}$$

For a typical expressed gene,

$$\mu_{ji}(U) \asymp d(U). \tag{S4.20}$$

Thus the count-level signal scale is

$$\mathbb{E}[C_{ji}(U)] = O(d(U)), \tag{S4.21}$$

while the noise standard deviation is

$$\sqrt{\text{Var}(C_{ji}(U))} = O(\sqrt{d(U)}). \tag{S4.22}$$

Consequently the entry-level count SNR is

$$\text{SNR}_{\text{count},ji}(U) = \frac{\mathbb{E}[C_{ji}(U)]}{\sqrt{\text{Var}(C_{ji}(U))}} \asymp \sqrt{d(U)} = \sqrt{\frac{U}{p_{\text{eff}}}}. \tag{S4.23}$$

This is the first important scaling statement: at the raw count level, the entry-wise signal-to-noise ratio grows as the square root of effective sequencing depth.

This SNR compares the full count mean with its sampling standard deviation. It contains no biological-component amplitude $\beta_k$. The strength of a centered biological component is a separate assumption introduced below.

#### S4.6 Log counts and Gaussian entry noise

The count calculation also motivates the depth dependence of noise after normalization and a log transformation. Let $C \sim \text{Poisson}(\mu)$ and use $f(x) = \log(x + a)$ with pseudocount $a > 0$. Taylor expansion gives

$$f(C) = f(\mu) + f'(\mu)(C - \mu) + \frac{1}{2} f''(\mu)(C - \mu)^2 + \cdots, \tag{S4.24}$$

where

$$f'(\mu) = \frac{1}{\mu + a}, \qquad f''(\mu) = -\frac{1}{(\mu + a)^2}. \tag{S4.25}$$

Using $\mathbb{E}[C] = \text{Var}(C) = \mu$, the delta method gives

$$\mathbb{E}[\log(C + a)] \approx \log(\mu + a) - \frac{\mu}{2(\mu + a)^2}, \qquad \text{Var}[\log(C + a)] \approx \frac{\mu}{(\mu + a)^2}. \tag{S4.26}$$

When $\mu$ is sufficiently large and $\mu \gg a$, these reduce to

$$\mathbb{E}[\log(C + a)] \approx \log \mu - \frac{1}{2\mu}, \qquad \text{Var}[\log(C + a)] \approx \frac{1}{\mu}. \tag{S4.27}$$

For a characteristic expressed entry, $\mu_{ji}(U) \asymp d(U)$, so

$$\text{Var}[\log(C_{ji}(U) + a)] \asymp \frac{1}{d(U)} = \frac{p_{\text{eff}}}{U}, \qquad \text{sd}[\log(C_{ji}(U) + a)] \asymp \sqrt{\frac{p_{\text{eff}}}{U}}. \tag{S4.28}$$

A stable biological contrast on this scale therefore has SNR growing as $\sqrt{d(U)}$, with a coefficient set by the contrast amplitude. This is a local approximation; unregularized $\log C$ is undefined at zero, and sparse transformed counts need not be approximately Gaussian.

For library-normalized counts $R_{ji} = C_{ji}/U$,

$$\mathbb{E}[R_{ji} \mid \pi_i] = \pi_{ji}, \qquad \text{Var}(R_{ji} \mid \pi_i) = \frac{\pi_{ji}}{U}. \tag{S4.29}$$

For a fixed differentiable transformation $g$, the corresponding local variance is

$$\text{Var}[g(R_{ji}) \mid \pi_i] \approx [g'(\pi_{ji})]^2 \frac{\pi_{ji}}{U}. \tag{S4.30}$$

For example, $g(x) = \log(1 + Lx)$ with fixed $L$ gives

$$\text{Var}[\log(1 + LC_{ji}/U) \mid \pi_i] \approx \frac{L^2 \pi_{ji}}{U(1 + L\pi_{ji})^2}. \tag{S4.31}$$

This preserves the inverse-depth variance dependence at fixed composition, although the prefactor depends on expression and preprocessing. Nonlinear transformations can also change biological component amplitudes. The same depth exponent does not imply that the numerical value of $\beta_k$ is unchanged by every preprocessing operation.

#### S4.7 From entry-level noise to matrix-level noise

We now convert the count entry-level noise scale into a matrix-level noise scale. Work on the raw count scale and write

$$C_U = M_U + W_U \in \mathbb{N}^{p \times n}, \tag{S4.32}$$

where $C_U$ is the count matrix at total UMI depth $U$, $M_U = \mathbb{E}[C_U \mid \pi_1, \ldots, \pi_n]$ is the count-scale mean matrix, and

$$W_U = C_U - M_U \tag{S4.33}$$

is the count-scale sampling noise.

For a typical expressed entry,

$$(M_U)_{ji} \asymp d(U), \qquad \mathrm{Var}((W_U)_{ji}) \asymp d(U). \tag{S4.34}$$

Thus the raw count entry SNR is

$$\frac{(M_U)_{ji}}{\sqrt{\mathrm{Var}((W_U)_{ji})}} \asymp \sqrt{d(U)}. \tag{S4.35}$$

More generally, suppose a centered noise matrix $A \in \mathbb{R}^{p \times n}$ has independent entries with comparable variances of order $\sigma_X^2$, controlled row and column variance sums, and suitable tail bounds. In a sufficiently dense regime, the usual random-matrix noise scale gives

$$\|A\|_{\mathrm{op}} = O\big(\sigma_X(\sqrt{p} + \sqrt{n})\big) \tag{S4.36}$$

under these regularity conditions. Applying this to the count-scale noise matrix gives

$$\|W_U\|_{\mathrm{op}} = O\left(\sqrt{d(U)}(\sqrt{p} + \sqrt{n})\right). \tag{S4.37}$$

The operator norm is the entry noise standard deviation times the matrix-size factor $\sqrt{p} + \sqrt{n}$. In other words, the passage from entry-level noise to matrix-level noise does not change the per-entry variance; it only aggregates that variance across the $p \times n$ matrix through the usual random-matrix size factor.

The operator norm is the right matrix-level noise scale because it controls singular-value perturbations. For example, on the count scale let

$$s_1(M_U) \geq s_2(M_U) \geq \cdots \tag{S4.38}$$

and

$$s_1(C_U) \geq s_2(C_U) \geq \cdots \tag{S4.39}$$

be the singular values of $M_U$ and $C_U$. Weyl's inequality gives

$$|s_k(C_U) - s_k(M_U)| \leq \|W_U\|_{\mathrm{op}}. \tag{S4.40}$$

This explains why spectral signal-to-noise ratios compare a component singular value with the noise operator norm. The exact BBP threshold requires the specific RMT model, rather than this perturbation bound alone.

These noise scales require regularity: a typical variance alone is not sufficient for a general sparse or strongly heterogeneous count matrix. Centering features across cells uses $H = I_n - \mathbf{1}\mathbf{1}^\top/n$. Although centering introduces dependence, it cannot increase the operator norm: $\|W_U H\|_{\mathrm{op}} \leq \|W_U\|_{\mathrm{op}}$.

#### S4.8 Biological signal strength and spectral SNR

We now connect the matrix-level signal to a fixed biological effect size. For biological recovery, center the mean across cells and write $B_U = M_U H$. Suppose this centered biological structure has rank $r$:

$$B_U = \sum_{k=1}^{r} s_k(B_U) u_{X,k} y_k^\top, \qquad \|u_{X,k}\|_2 = \|y_k\|_2 = 1. \tag{S4.41}$$

The vector $y_k \in \mathbb{R}^n$ is the cell-side factor and $u_{X,k} \in \mathbb{R}^p$ is the RNA feature loading.

To express a fixed biological effect size, look at the feature covariance of the mean matrix:

$$\frac{1}{n} B_U B_U^\top. \tag{S4.42}$$

The nonzero eigenvalues of this covariance matrix are

$$\frac{s_k^2(B_U)}{n}. \tag{S4.43}$$

On the count scale, a typical expressed entry has mean size

$$d(U) = \frac{U}{p_{\text{eff}}}. \tag{S4.44}$$

A fixed biological component with relative amplitude $\beta_k$ held fixed as depth varies has covariance eigenvalue of order

$$\frac{s_k^2(B_U)}{n} \asymp \beta_k^2 d^2(U)\, p. \tag{S4.45}$$

Equivalently,

$$s_k(B_U) \asymp \beta_k d(U) \sqrt{np}. \tag{S4.46}$$

This is the coherent matrix-level signal singular value: the factor $d(U)$ is the count-scale entry signal size, and $\sqrt{np}$ is the matrix-size contribution.

The count-scale noise operator norm from the previous section is

$$\|W_U H\|_{\text{op}} = O\left(\sqrt{d(U)}(\sqrt{p} + \sqrt{n})\right). \tag{S4.47}$$

Therefore the count-scale spectral SNR is

$$\text{SNR}_{\text{count},k}(U) = \frac{s_k(B_U)}{\|W_U H\|_{\text{op}}} \asymp \beta_k \sqrt{d(U)} \frac{\sqrt{np}}{\sqrt{p} + \sqrt{n}}. \tag{S4.48}$$

Thus, after accounting for matrix dimensions, spectral recoverability grows like the square root of effective sequencing depth.

Under the log-scale approximation in Section S4.6, a fixed biological contrast has noise variance of order $d(U)^{-1}$, so its SNR grows as $\sqrt{d(U)}$, with a coefficient set by that contrast. Repeating the same covariance and operator-norm argument on the log scale therefore gives the same dependence on $U/p_{\text{eff}}$. This is why it is enough to carry out the matrix calculation on the simpler count scale.

The covariance scaling above is the biological-component assumption. It is not implied by the Poisson count distribution. In particular, $\sqrt{d(U)}$ is the entry mean-to-noise ratio, whereas $\beta_k \sqrt{d(U)} \sqrt{np}/(\sqrt{p} + \sqrt{n})$ is the spectral SNR of component $k$. This distinction accounts for the two rows of the single-cell table in STAR Methods. Stability of $\beta_k$ as cells or features are changed is an additional assumption about the sampled biological structure.

Dividing the centered counts by $d(U)$ gives normalized signal singular value of order $\beta_k \sqrt{np}$ and noise variance of order $1/d(U)$. This preserves SNR and connects the relative count-scale amplitude to $\beta_k = \lambda_{X,k}/\sqrt{np}$ in the main-text RMT parameterization.

#### S4.9 Matching to the Gaussian spiked model

The Gaussian model writes the RNA matrix as

$$X_U = \sum_{k=1}^{r} \lambda_{X,k}(U) u_{X,k} y_k^\top + \tau_X(U) W_X, \qquad \mathrm{Var}[(W_X)_{ji}] = \frac{1}{p}, \tag{S4.49}$$

with independent Gaussian noise and orthonormal signal directions. Under this normalization,

$$\|W_X\|_{\mathrm{op}} \asymp 1 + \sqrt{\frac{n}{p}}. \tag{S4.50}$$

The Gaussian spectral SNR is therefore

$$\mathrm{SNR}_{\mathrm{RMT},k}(U) \asymp \frac{\lambda_{X,k}(U)}{\tau_X(U)(1 + \sqrt{n/p})}. \tag{S4.51}$$

Writing $\beta_k = \lambda_{X,k}/\sqrt{np}$ and $\sigma_X = \tau_X/\sqrt{p}$ on the normalized expression scale gives

$$\mathrm{SNR}_{\mathrm{RMT},k} \asymp \frac{\beta_k}{\sigma_X} \frac{\sqrt{np}}{\sqrt{p} + \sqrt{n}}. \tag{S4.52}$$

These definitions remove the matrix-size factors from the entry signal and noise amplitudes. Holding them fixed as dimensions change is a signal-model assumption. When the factors are spread over genes and cells, their characteristic entries have scales $p^{-1/2}$ and $n^{-1/2}$, respectively. Thus the signal entry scale is $\beta_k$, the cell-vector signal norm scale is $\beta_k\sqrt{p}$, and the signal singular value is $\beta_k\sqrt{np}$. The corresponding noise scales are $\sigma_X$, $\sigma_X\sqrt{p}$, and $\sigma_X(\sqrt{p} + \sqrt{n})$. Strongly concentrated factors need not have representative entries at these scales.

The count-scale spectral SNR can be written in the same aspect-ratio form:

$$\mathrm{SNR}_{\mathrm{count},k}(U) \asymp \frac{\beta_k d(U)\sqrt{np}}{\sqrt{d(U)}\sqrt{p}(1 + \sqrt{n/p})} = \frac{\beta_k\sqrt{nd(U)}}{1 + \sqrt{n/p}}. \tag{S4.53}$$

Matching the two SNRs cancels the common aspect-ratio factor and gives

$$\frac{\lambda_{X,k}(U)}{\tau_X(U)} \asymp \beta_k\sqrt{nd(U)}. \tag{S4.54}$$

The normalized RMT parameter is

$$q_{X,k}(U) = \frac{p}{n}\left(\frac{\lambda_{X,k}(U)}{\tau_X(U)}\right)^2. \tag{S4.55}$$

Substitution yields

$$q_{X,k}(U) \asymp \frac{p}{n}\{\beta_k^2 nd(U)\} = \beta_k^2 p\frac{U}{p_{\mathrm{eff}}}. \tag{S4.56}$$

Equivalently, with $c_X = p/n$,

$$\mathrm{SNR}_{\mathrm{RMT},k}(U) \asymp \frac{\sqrt{q_{X,k}(U)}}{1 + \sqrt{c_X}}. \tag{S4.57}$$

The parameter $q_{X,k}$ is unchanged by a common rescaling of $X$. It is not generally independent of feature number. At fixed aspect ratio, it is the relative signal-strength parameter that controls recovery. Matching spectral scales supplies this parameterization; it does not establish equality of the full count and Gaussian matrix distributions.

##### S4.10 Affine dependence on sequencing depth

If $p$, $p_{\mathrm{eff}}$, and the biological amplitudes are stable across the downsampling experiment, the matching result motivates

$$q_{X,k}(U) \propto U. \tag{S4.58}$$

Absorbing fixed factors into fitted coefficients, we allow the affine form

$$\boxed{q_{X,k}(U) \approx a_{X,k} + b_{X,k}U, \qquad b_{X,k} > 0,} \tag{S4.59}$$

with $q_{X,k}(U) > 0$ over the analyzed range. The intercept is an empirical offset rather than a term derived from Poisson sampling. It does not imply recoverable signal at zero molecules. Joint cell-number and depth predictions additionally assume stable conversion coefficients as cells are subsampled.

A depth-independent noise contribution can limit this approximation. For example, fixed signal amplitude and noise variance $A/U + B$ give squared SNR proportional to $U/(A + BU)$, which saturates when $B > 0$. Similarly, conditional negative-binomial variance $\mu + \mu^2/\theta$ gives normalized-count variance $\pi/U + \pi^2/\theta$. These cases distinguish the Poisson-dominated regime from one with a persistent noise contribution.

#### S5 Single-cell scaling laws for representation learning

In this section, the target representation $H_Y$ is computed once and then kept fixed. Thus, $\theta_{Y,k}$ does not depend on the experimental design. Only $H_X$ is recomputed when the number of cells or sequencing depth changes. By Theorem S3.1, the RMT prediction is

$$I = -\frac{1}{2} \sum_{k=1}^{r} \log\left(1 - \theta_{X,k}\theta_{Y,k}\right). \tag{S5.1}$$

##### S5.1 Cell-number scaling law

In the cell-number experiment, the number of features $p$ and the sequencing depth are fixed, while the number of cells $n$ varies. For each $n$, define

$$c_X(n) = \frac{p}{n}, \qquad q_{X,k}(n) = c_X(n)\omega_{X,k}^2(n), \qquad k = 1, \ldots, r. \tag{S5.2}$$

**Assumption S5.1** (Cell-number scaling)**.** For each $k = 1, \ldots, r$, the quantity $q_{X,k}(n)$ is independent of $n$. There exists a constant $q_{X,k} > 0$ such that

$$q_{X,k}(n) \equiv q_{X,k}.$$

Define the cell-number threshold

$$n_{\mathrm{crit}} = \max_{1 \le k \le r} \frac{p}{q_{X,k}^2}. \tag{S5.3}$$

For $n > n_{\mathrm{crit}}$, all retained spikes of $X$ are above the BBP threshold. In this regime, let $I(n)$ denote the RMT prediction for $I(H_X, H_Y)$ at cell number $n$.

For $k = 1, \ldots, r$, define

$$\kappa_k = \theta_{Y,k}\frac{q_{X,k}}{q_{X,k} + 1}, \qquad \nu_k = \theta_{Y,k}\frac{p}{q_{X,k}(q_{X,k} + 1)}, \tag{S5.4}$$

and

$$I_\infty^n = -\frac{1}{2}\sum_{k=1}^{r} \log(1-\kappa_k), \qquad A_k = \frac{\nu_k}{1-\kappa_k}. \tag{S5.5}$$

**Proposition S5.1.** *Under Assumption S5.1, for every $n > n_{\mathrm{crit}}$,*

$$I(n) = I_\infty^n - \frac{1}{2}\sum_{k=1}^{r} \log\left(1 + \frac{A_k}{n}\right). \tag{S5.6}$$

*Consequently,*

$$I(n) \longrightarrow I_\infty^n \qquad \textit{as } n \longrightarrow \infty.$$

*Proof.* For each $k = 1, \ldots, r$, the condition $n > n_{\mathrm{crit}}$ gives

$$q_{X,k}^2 > \frac{p}{n} = c_X(n).$$

Since

$$q_{X,k}^2 = c_X^2(n)\omega_{X,k}^4(n),$$

this is equivalent to

$$\omega_{X,k}(n) > c_X(n)^{-1/4}.$$

Thus, every retained spike is above the phase transition.

By Assumption S5.1,

$$\omega_{X,k}^2(n) = \frac{q_{X,k}}{c_X(n)}.$$

Substituting this relation into (S3.3) gives

$$\begin{aligned}
\theta_{X,k}(n) &= \frac{c_X(n)\omega_{X,k}^4(n) - 1}{\omega_{X,k}^2(n)\left(c_X(n)\omega_{X,k}^2(n) + 1\right)} \\
&= \frac{q_{X,k}^2 - c_X(n)}{q_{X,k}(q_{X,k}+1)} \\
&= \frac{q_{X,k}}{q_{X,k}+1} - \frac{p}{nq_{X,k}(q_{X,k}+1)}.
\end{aligned} \tag{S5.7}$$

It follows from (S5.4) that

$$\theta_{Y,k}\theta_{X,k}(n) = \kappa_k - \frac{\nu_k}{n}.$$

By Theorem S3.1,

$$\begin{aligned}
I(n) &= -\frac{1}{2}\sum_{k=1}^{r} \log\left(1 - \kappa_k + \frac{\nu_k}{n}\right) \\
&= -\frac{1}{2}\sum_{k=1}^{r} \log(1-\kappa_k) - \frac{1}{2}\sum_{k=1}^{r} \log\left(1 + \frac{\nu_k}{n(1-\kappa_k)}\right) \\
&= I_\infty^n - \frac{1}{2}\sum_{k=1}^{r} \log\left(1 + \frac{A_k}{n}\right).
\end{aligned} \tag{S5.8}$$

Because $0 \leq \theta_{Y,k} \leq 1$ and $0 < q_{X,k}/(q_{X,k}+1) < 1$, we have

$$0 \leq \kappa_k < 1, \qquad \nu_k \geq 0.$$

So

$$\log\left(1+\frac{A_k}{n}\right)\longrightarrow 0,$$

which proves the limit. $\square$

For empirical fitting, we use the single-scale approximation

$$I(n)\approx I_\infty^n - C_1\log\left(1+\frac{A_1}{n}\right),\qquad C_1, A_1>0. \tag{S5.9}$$

This approximation is exact if all $A_k$ are equal, in which case $A_1$ equals their common value and $C_1=r/2$.

#### S5.2 Sequencing-depth scaling law

Let $U$ denote the sequencing depth per cell. In this experiment, $n$ and $p$ are fixed, so $c_X=\frac{p}{n}$ does not depend on $U$. Define

$$q_{X,k}(U)=c_X\omega_{X,k}^2(U),\qquad k=1,\ldots,r. \tag{S5.10}$$

**Assumption S5.2** (Sequencing-depth scaling)**.** For each $k=1,\ldots,r$, there exist constants $a_{X,k}\in\mathbb{R}$ and $b_{X,k}>0$ such that, for every sequencing depth $U$ considered,

$$q_{X,k}(U)=a_{X,k}+b_{X,k}U>0. \tag{S5.11}$$

This affine form is motivated by the molecular-sampling argument in Section S4.10.

Define the phase-transition depth

$$U_{\text{crit}}=\max_{1\le k\le r}\left\{0,\,\frac{\sqrt{c_X}-a_{X,k}}{b_{X,k}}\right\}. \tag{S5.12}$$

Let $I(U)$ denote the design-dependent RMT prediction for $\widehat{I}(H_X,H_Y)$. We consider $U>U_{\text{crit}}$, so that all retained spikes are above the phase transition. Define

$$I_\infty^U=-\frac{1}{2}\sum_{k=1}^{r}\log(1-\theta_{Y,k}). \tag{S5.13}$$

**Proposition S5.2.** *Under Assumption S5.2, for every* $U>U_{\text{crit}}$*,*

$$I(U)=I_\infty^U-\frac{1}{2}\sum_{k=1}^{r}\log\left[1+\frac{\theta_{Y,k}}{1-\theta_{Y,k}}\frac{q_{X,k}(U)+c_X}{q_{X,k}(U)\bigl(q_{X,k}(U)+1\bigr)}\right]. \tag{S5.14}$$

*Moreover,* $I(U)$ *is nondecreasing in* $U$*, and*

$$I(U)\longrightarrow I_\infty^U\qquad \textit{as } U\longrightarrow\infty.$$

*Proof.* For $U>U_{\text{crit}}$, we have

$$q_{X,k}(U)>\sqrt{c_X},\qquad k=1,\ldots,r.$$

Since $q_{X,k}(U)=c_X\omega_{X,k}^2(U)$, this is equivalent to

$$\omega_{X,k}(U)>c_X^{-1/4}.$$

So every retained spike is above the phase transition.

Substituting

$$\omega_{X,k}^2(U) = \frac{q_{X,k}(U)}{c_X}$$

into (S3.3) gives

$$\begin{aligned}
\theta_{X,k}(U) &= \frac{c_X \omega_{X,k}^4(U) - 1}{\omega_{X,k}^2(U)\left(c_X \omega_{X,k}^2(U) + 1\right)} \\
&= \frac{q_{X,k}^2(U) - c_X}{q_{X,k}(U)\bigl(q_{X,k}(U) + 1\bigr)} \\
&= 1 - \frac{q_{X,k}(U) + c_X}{q_{X,k}(U)\bigl(q_{X,k}(U) + 1\bigr)}.
\end{aligned} \tag{S5.15}$$

Therefore,

$$\begin{aligned}
1 - \theta_{Y,k}\theta_{X,k}(U) &= 1 - \theta_{Y,k} + \theta_{Y,k}\frac{q_{X,k}(U) + c_X}{q_{X,k}(U)\bigl(q_{X,k}(U) + 1\bigr)} \\
&= (1 - \theta_{Y,k})\left[1 + \frac{\theta_{Y,k}}{1 - \theta_{Y,k}}\frac{q_{X,k}(U) + c_X}{q_{X,k}(U)\bigl(q_{X,k}(U) + 1\bigr)}\right].
\end{aligned} \tag{S5.16}$$

Substituting (S5.16) into Theorem S3.1 proves (S5.14).

To show monotonicity, define

$$g(q) = \frac{q + c_X}{q(q + 1)}.$$

For $q > 0$,

$$g'(q) = -\frac{q^2 + 2c_X q + c_X}{q^2(q + 1)^2} < 0.$$

Since $q'_{X,k}(U) = b_{X,k} > 0$, every logarithmic correction in (S5.14) is nonincreasing in $U$. Hence, $I(U)$ is nondecreasing.

So $q_{X,k}(U) \to \infty$ as $U \to \infty$,

$$\frac{q_{X,k}(U) + c_X}{q_{X,k}(U)\bigl(q_{X,k}(U) + 1\bigr)} \longrightarrow 0.$$

This proves the stated limit. $\square$

For empirical fitting, under Assumption S5.2, we use the single-scale approximation

$$I(U) \approx I_\infty^U - C_2 \log\left(1 + \frac{A_2}{U + D}\right), \qquad C_2, A_2 > 0, \quad D \geq 0. \tag{S5.17}$$

#### S5.3 Scaling law under batch correction

We consider observed technical batch effects in $X$. Let $G \in \mathbb{R}^{n \times b}$ be the centered batch-design matrix, where

$$G^\top \mathbf{1}_n = 0, \qquad \operatorname{rank}(G) = b. \tag{S5.18}$$

For $B$ nonempty batches, we usually have $b = B - 1$. We assume

$$X = U_X \Lambda_X Y^\top + \Gamma_G G^\top + \tau_X W_X, \tag{S5.19}$$

where $\Gamma_G \in \mathbb{R}^{p \times b}$ contains the batch effects. Batch correction is applied only to $X$, while the target representation $H_Y$ remains fixed.

Define

$$P_G = G(G^\top G)^{-1}G^\top, \qquad M_G = I_n - P_G. \tag{S5.20}$$

Here $P_G$ is the orthogonal projection onto $\operatorname{col}(G)$, and $M_G$ is the projection onto its orthogonal complement.

The least-squares estimate of the batch coefficient is

$$\widehat{\Gamma}_G = XG(G^\top G)^{-1}.$$

Therefore, the batch-corrected input is

$$X_{\mathrm{corr}} = X - \widehat{\Gamma}_G G^\top = XM_G. \tag{S5.21}$$

Since $G^\top M_G = 0$, substituting (S5.19) into (S5.21) gives

$$X_{\mathrm{corr}} = U_X \Lambda_X Y^\top M_G + \tau_X W_X M_G. \tag{S5.22}$$

So batch correction removes the term $\Gamma_G G^\top$, but it may also remove part of the biological signal $U_X \Lambda_X Y^\top$.

For $k = 1, \ldots, r$, define the biological survival factor

$$h_k(G) = y_k^\top M_G y_k = 1 - \|P_G y_k\|_2^2, \qquad 0 \le h_k(G) \le 1. \tag{S5.23}$$

The value $h_k(G)$ is the fraction of the $k$-th biological direction that remains after batch correction.

**Assumption S5.3.** The biological directions satisfy

$$Y^\top M_G Y = \operatorname{diag}\bigl(h_1(G), \ldots, h_r(G)\bigr). \tag{S5.24}$$

This means that batch correction does not mix different biological directions. A direction with $h_k(G) = 0$ is completely removed and has no information contribution. We therefore consider directions with $h_k(G) > 0$.

Let $Q_G \in \mathbb{R}^{n \times (n-b)}$ have orthonormal columns spanning $\operatorname{col}(G)^\perp$.

$$Q_G Q_G^\top = M_G, \qquad Q_G^\top Q_G = I_{n-b}. \tag{S5.25}$$

For $k = 1, \ldots, r$, define

$$\widetilde{y}_{G,k} = \frac{Q_G^\top y_k}{\sqrt{h_k(G)}}, \qquad \widetilde{Y}_G = (\widetilde{y}_{G,1}, \ldots, \widetilde{y}_{G,r}).$$

By Assumption S5.3,

$$\widetilde{Y}_G^\top \widetilde{Y}_G = I_r.$$

The nonzero singular structure of $X_{\mathrm{corr}}$ is the same as that of

$$\begin{aligned}
\widetilde{X}_{\mathrm{corr}} &= X_{\mathrm{corr}} Q_G \\
&= U_X \Lambda_X \operatorname{diag}\bigl(\sqrt{h_1(G)}, \ldots, \sqrt{h_r(G)}\bigr) \widetilde{Y}_G^\top + \tau_X \widetilde{W}_X,
\end{aligned} \tag{S5.26}$$

where

$$\widetilde{W}_X = W_X Q_G.$$

Under Assumption S1.1, $\widetilde{W}_X$ has independent Gaussian entries with variance $1/p$. Thus, the corrected model has effective cell dimension $n - b$, aspect ratio

$$c_X^{\mathrm{corr}} = \frac{p}{n-b}, \tag{S5.27}$$

and normalized squared spike strength

$$\omega_{X,k,\mathrm{corr}}^2 = \omega_{X,k}^2 h_k(G). \tag{S5.28}$$

Let $H_X^{\mathrm{corr}}$ be the rank-$r$ PCA representation of $X_{\mathrm{corr}}$, and let $I_{\mathrm{corr}}(G)$ denote the RMT prediction for $\widehat{I}(H_X^{\mathrm{corr}}, H_Y)$. For $k = 1, \ldots, r$, define

$$\theta_{X,k}^{\mathrm{corr}} = \begin{cases} \dfrac{c_X^{\mathrm{corr}} \omega_{X,k}^4 h_k^2(G) - 1}{\omega_{X,k}^2 h_k(G) \left( c_X^{\mathrm{corr}} \omega_{X,k}^2 h_k(G) + 1 \right)}, & \omega_{X,k}^2 h_k(G) > (c_X^{\mathrm{corr}})^{-1/2}, \\ 0, & \omega_{X,k}^2 h_k(G) < (c_X^{\mathrm{corr}})^{-1/2}. \end{cases} \tag{S5.29}$$

**Proposition S5.3.** *Under the assumptions of Theorem S3.1 and Assumption S5.3, suppose that the corrected spikes are distinct and separated from the phase-transition point. Then the limiting squared canonical correlations are*

$$\left\{ h_k(G) \theta_{X,k}^{\mathrm{corr}} \theta_{Y,k} : k = 1, \ldots, r \right\}. \tag{S5.30}$$

*Consequently,*

$$I_{\mathrm{corr}}(G) = -\frac{1}{2} \sum_{k=1}^{r} \log \left[ 1 - h_k(G) \theta_{X,k}^{\mathrm{corr}} \theta_{Y,k} \right]. \tag{S5.31}$$

*Proof.* By (S5.26), the $k$-th signal direction of $\widetilde{X}_{\mathrm{corr}}$ has normalized spike

$$\omega_{X,k}^{\mathrm{corr}} = \omega_{X,k} \sqrt{h_k(G)}$$

and the aspect ratio is $c_X^{\mathrm{corr}}$. Applying Proposition S3.1 to $\widetilde{X}_{\mathrm{corr}}$ gives

$$\left| \widehat{\widetilde{v}}_{X,j}^{\top} \widetilde{y}_{G,k} \right|^2 \xrightarrow{\mathbb{P}} \delta_{jk} \theta_{X,k}^{\mathrm{corr}}, \tag{S5.32}$$

where $\widehat{\widetilde{v}}_{X,j}$ is the $j$-th empirical right singular vector of $\widetilde{X}_{\mathrm{corr}}$.

The corresponding direction in the original cell space is

$$\widehat{v}_{X,j}^{\mathrm{corr}} = Q_G \widehat{\widetilde{v}}_{X,j}.$$

Since

$$Q_G^{\top} y_k = \sqrt{h_k(G)}\, \widetilde{y}_{G,k},$$

we have

$$\begin{aligned} \left| \left( \widehat{v}_{X,j}^{\mathrm{corr}} \right)^{\top} y_k \right|^2 &= \left| \widehat{\widetilde{v}}_{X,j}^{\top} Q_G^{\top} y_k \right|^2 \\ &= h_k(G) \left| \widehat{\widetilde{v}}_{X,j}^{\top} \widetilde{y}_{G,k} \right|^2 \\ &\xrightarrow{\mathbb{P}} \delta_{jk} h_k(G) \theta_{X,k}^{\mathrm{corr}}. \end{aligned} \tag{S5.33}$$

For the fixed target representation $H_Y$,

$$\left|\widehat{v}_{Y,j}^{\top} y_k\right|^2 \xrightarrow{\mathbb{P}} \delta_{jk}\theta_{Y,k}.$$

Using the same residual-orthogonality argument as in Theorem S3.1, the limiting squared canonical correlations between $H_X^{\mathrm{corr}}$ and $H_Y$ are $h_k(G)\theta_{X,k}^{\mathrm{corr}}\theta_{Y,k}, k = 1, \ldots, r$. Their order does not affect the sum in the information score. Applying Proposition S2.1 proves (S5.31). $\square$

Here $G$ contains only technical batch variables that should be removed. A donor or biological condition should not be included in $G$ when it is part of the biological target.

For $B$ balanced batches, $b = B - 1$. If the batch space is approximately independent of the biological directions, then $\|P_G y_k\|_2^2 \approx (B-1)/n$ for $k = 1, \ldots, r$, so that $h_k(G) \approx 1 - (B-1)/n$. In general, however, the information depends on the full batch design $G$ through $h_k(G)$, not only on the number of batches. The following corollary treats the balanced case under an explicit assumption on this overlap.

**Corollary S5.1** (Batch-number scaling law)**.** *Fix $n$, $p$, and the sequencing depth. For each batch number $B$, let $G_B$ be the centered design matrix of $B$ balanced batches, with*

$$\operatorname{rank}(G_B) = B - 1.$$

*Assume that $n - B + 1 \geq r$ and that the batch space has the same overlap with every biological direction:*

$$Y^{\top} M_{G_B} Y = h(B) I_r, \qquad h(B) = 1 - \frac{B-1}{n}. \tag{S5.34}$$

*Assume also that all corrected spikes remain above their phase transitions for the values of $B$ under consideration.*

*Let*

$$c_X = \frac{p}{n}, \qquad q_{X,k} = c_X \omega_{X,k}^2, \qquad k = 1, \ldots, r,$$

*and define*

$$I_{B=1} = -\frac{1}{2} \sum_{k=1}^{r} \log\left(1 - \theta_{X,k}\theta_{Y,k}\right), \tag{S5.35}$$

*and*

$$A_{B,k} = \frac{\theta_{Y,k} q_{X,k}}{(q_{X,k} + 1)(1 - \theta_{X,k}\theta_{Y,k})}. \tag{S5.36}$$

*Then the corrected RMT information satisfies*

$$I_{\mathrm{corr}}(B) = I_{B=1} - \frac{1}{2} \sum_{k=1}^{r} \log\left(1 + A_{B,k} \frac{B-1}{n}\right). \tag{S5.37}$$

*In particular, $I_{\mathrm{corr}}(B)$ is nonincreasing in $B$.*

*Proof.* Write

$$\delta_B = \frac{B-1}{n}, \qquad h(B) = 1 - \delta_B.$$

Since batch correction removes $B - 1$ directions, the corrected aspect ratio is

$$c_X^{\mathrm{corr}}(B) = \frac{p}{n - B + 1} = \frac{c_X}{h(B)}.$$

Therefore,

$$c_X^{\mathrm{corr}}(B)\omega_{X,k}^2 h(B) = c_X\omega_{X,k}^2 = q_{X,k}.$$

Because the corrected $k$-th spike is above its phase transition, its recovery coefficient is

$$\theta_{X,k}^{\mathrm{corr}}(B) = \frac{c_X^{\mathrm{corr}}(B)\omega_{X,k}^4 h^2(B) - 1}{\omega_{X,k}^2 h(B)\left(c_X^{\mathrm{corr}}(B)\omega_{X,k}^2 h(B) + 1\right)}.$$

Multiplying by $h(B)$ and using $c_X^{\mathrm{corr}}(B) = c_X/h(B)$, we obtain

$$\begin{aligned}
h(B)\theta_{X,k}^{\mathrm{corr}}(B) &= \frac{c_X\omega_{X,k}^4 h(B) - 1}{\omega_{X,k}^2(q_{X,k} + 1)} \\
&= \theta_{X,k} - \frac{q_{X,k}}{q_{X,k} + 1}\delta_B.
\end{aligned} \tag{S5.38}$$

The corrected information formula therefore gives

$$\begin{aligned}
I_{\mathrm{corr}}(B) &= -\frac{1}{2}\sum_{k=1}^{r} \log\left[1 - \theta_{Y,k}h(B)\theta_{X,k}^{\mathrm{corr}}(B)\right] \\
&= -\frac{1}{2}\sum_{k=1}^{r} \log\left[1 - \theta_{X,k}\theta_{Y,k} + \theta_{Y,k}\frac{q_{X,k}}{q_{X,k} + 1}\delta_B\right] \\
&= I_{B=1} - \frac{1}{2}\sum_{k=1}^{r} \log\left(1 + A_{B,k}\delta_B\right).
\end{aligned} \tag{S5.39}$$

Substituting $\delta_B = (B - 1)/n$ proves (S5.37). Since $A_{B,k} \geq 0$, the right-hand side is nonincreasing in $B$. □

*Remark* S5.1*.* Condition (S5.34) is an additional condition on the relation between batch and biology; it does not follow from balanced batch sizes alone. If this condition holds only approximately, then (S5.37) is also an approximation. If a corrected spike crosses its phase transition, the general piecewise formula for $\theta_{X,k}^{\mathrm{corr}}$ should be used.

##### S5.4 Joint scaling law

We now allow the number of cells $n$, sequencing depth $U$, and number of batches $B$ to vary jointly. The target representation $H_Y$ remains fixed. Assume that $p$ is fixed and

$$q_{X,k}(U) = \frac{p}{n}\omega_{X,k}^2(n, U) = a_{X,k} + b_{X,k}U, \qquad b_{X,k} > 0. \tag{S5.40}$$

For $B$ balanced batches, assume that

$$\mathrm{rank}(G) = B - 1, \qquad n - B + 1 \geq r,$$

and

$$Y^\top M_G Y = h(n, B)I_r, \qquad h(n, B) = \frac{n - B + 1}{n}. \tag{S5.41}$$

For $k = 1, \ldots, r$, define

$$\psi_{X,k}(n, U, B) = \begin{cases}
\dfrac{(n - B + 1)q_{X,k}^2(U) - p}{nq_{X,k}(U)\bigl(q_{X,k}(U) + 1\bigr)}, & q_{X,k}^2(U) > \dfrac{p}{n - B + 1}, \\
0, & q_{X,k}^2(U) < \dfrac{p}{n - B + 1}.
\end{cases} \tag{S5.42}$$

**Proposition S5.4.** *Suppose that the preceding assumptions hold and that no corrected spike is at its phase transition. Let $I(n, U, B)$ denote the RMT prediction for $\widehat{I}(H_X^{\mathrm{corr}}, H_Y)$. Then*

$$I(n, U, B) = -\frac{1}{2} \sum_{k=1}^{r} \log\left[1 - \theta_{Y,k}\psi_{X,k}(n, U, B)\right]. \tag{S5.43}$$

*Proof.* By (S5.40),

$$\omega_{X,k}^2(n, U) = \frac{n}{p} q_{X,k}(U).$$

Under batch correction, the effective aspect ratio and squared spike strength are

$$c_X^{\mathrm{corr}}(n, B) = \frac{p}{n - B + 1}, \qquad \left(\omega_{X,k}^{\mathrm{corr}}(n, U, B)\right)^2 = \omega_{X,k}^2(n, U) h(n, B).$$

Therefore,

$$\begin{aligned}
c_X^{\mathrm{corr}}(n, B) \left(\omega_{X,k}^{\mathrm{corr}}(n, U, B)\right)^2 &= \frac{p}{n - B + 1} \frac{n}{p} q_{X,k}(U) \frac{n - B + 1}{n} \\
&= q_{X,k}(U).
\end{aligned} \tag{S5.44}$$

The corrected spike is above the phase transition if and only if

$$q_{X,k}^2(U) > c_X^{\mathrm{corr}}(n, B) = \frac{p}{n - B + 1}.$$

For such a spike,

$$\theta_{X,k}^{\mathrm{corr}}(n, U, B) = \frac{q_{X,k}^2(U) - p/(n - B + 1)}{q_{X,k}(U)\big(q_{X,k}(U) + 1\big)}.$$

Multiplying by $h(n, B)$ gives

$$\begin{aligned}
h(n, B)\theta_{X,k}^{\mathrm{corr}}(n, U, B) &= \frac{n - B + 1}{n} \frac{q_{X,k}^2(U) - p/(n - B + 1)}{q_{X,k}(U)\big(q_{X,k}(U) + 1\big)} \\
&= \frac{(n - B + 1)q_{X,k}^2(U) - p}{n q_{X,k}(U)\big(q_{X,k}(U) + 1\big)} \\
&= \psi_{X,k}(n, U, B).
\end{aligned} \tag{S5.45}$$

Below the phase transition, both sides are zero. Substituting this identity into the corrected information formula proves (S5.43). $\square$

When $B = 1$, (S5.43) reduces to the cell-number and sequencing-depth scaling laws. When $n$ and $U$ are fixed, it reduces to the batch-number scaling law. For equal batch size $s$, one may substitute $n = Bs$.

### S6 Connection to the Gaussian-channel scaling law

We relate our RMT result to the Gaussian-channel scaling law of Gowri et al. (2026). The preceding sections use the natural logarithm. To compare with their result in bits, define $I^{(2)} = \frac{I}{\ln 2}$.

#### S6.1 The Gaussian-channel law of Gowri et al.

Consider the scalar Gaussian channel

$$y \sim \mathcal{N}(\mu_Y, \sigma_Y^2), \qquad x = y + u, \qquad z = \sqrt{\eta}\, x + \varepsilon, \tag{S6.1}$$

where

$$u \sim \mathcal{N}(0, \sigma_U^2), \qquad \varepsilon \sim \mathcal{N}(0, 1),$$

and $y, u, \varepsilon$ are independent. Let

$$V = \sigma_Y^2 + \sigma_U^2 = \operatorname{Var}(x).$$

Then

$$\operatorname{Corr}^2(y, z) = \frac{\eta \sigma_Y^2}{1 + \eta V}.$$

Since $y$ and $z$ are jointly Gaussian,

$$I_{\mathrm{GG}}(\eta) = \frac{1}{2} \log_2 \frac{1 + \eta V}{1 + \eta \sigma_U^2}. \tag{S6.2}$$

Define

$$I_{\max} = \frac{1}{2} \log_2 \frac{V}{\sigma_U^2}, \qquad \bar{\eta} = \frac{1}{\sigma_U^2}. \tag{S6.3}$$

Equation (S6.2) can then be written as

$$I_{\mathrm{GG}}(\eta) = I_{\max} - \frac{1}{2} \log_2 \left( \frac{\eta/\bar{\eta} + 1}{\eta/\bar{\eta} + 2^{-2I_{\max}}} \right). \tag{S6.4}$$

#### S6.2 Reduction of the RMT law to the GG law

Consider the rank-one case $r = 1$, without batch correction. Write

$$q_X = c_X \omega_X^2.$$

The input-side recovery coefficient is

$$\theta_X = \begin{cases} \dfrac{q_X^2 - c_X}{q_X(q_X + 1)}, & q_X^2 > c_X, \\ 0, & q_X^2 < c_X. \end{cases}$$

Define the effective RMT signal strength

$$\widetilde{q}_X = \frac{\theta_X}{1 - \theta_X} = \begin{cases} \dfrac{q_X^2 - c_X}{q_X + c_X}, & q_X^2 > c_X, \\ 0, & q_X^2 < c_X. \end{cases} \tag{S6.5}$$

Thus,

$$\theta_X = \frac{\widetilde{q}_X}{1 + \widetilde{q}_X}. \tag{S6.6}$$

By Theorem S3.1, the rank-one RMT information in bits is

$$I_{\mathrm{RMT}}^{(2)} = -\frac{1}{2} \log_2 \left( 1 - \theta_Y \theta_X \right). \tag{S6.7}$$

**Proposition S6.1** (Exact scalar equivalence)**.** *Let $\sigma_Y^2 > 0$, $\sigma_U^2 > 0$, and $V = \sigma_Y^2 + \sigma_U^2$. Under the identification*

$$\theta_Y = \frac{\sigma_Y^2}{V}, \qquad \widetilde{q}_X = \eta V, \tag{S6.8}$$

*the limiting rank-one RMT information satisfies*

$$I_{\mathrm{RMT}}^{(2)} = I_{\mathrm{GG}}(\eta)$$

*for every $\eta \geq 0$.*

*Proof.* By (S6.6) and (S6.8),

$$\theta_X = \frac{\eta V}{1 + \eta V}.$$

Substituting this and $\theta_Y = \sigma_Y^2/V$ into (S6.7) gives

$$\begin{aligned}
I_{\mathrm{RMT}}^{(2)} &= -\frac{1}{2} \log_2 \left( 1 - \frac{\sigma_Y^2}{V} \frac{\eta V}{1 + \eta V} \right) \\
&= -\frac{1}{2} \log_2 \left( \frac{1 + \eta V - \eta \sigma_Y^2}{1 + \eta V} \right) \\
&= \frac{1}{2} \log_2 \frac{1 + \eta V}{1 + \eta \sigma_U^2} \\
&= I_{\mathrm{GG}}(\eta),
\end{aligned} \tag{S6.9}$$

because $V - \sigma_Y^2 = \sigma_U^2$.

Moreover, (S6.3) and (S6.8) imply

$$2^{-2I_{\max}} = \frac{\sigma_U^2}{V} = 1 - \theta_Y$$

and

$$\frac{\eta}{\bar{\eta}} = \eta \sigma_U^2 = (1 - \theta_Y)\widetilde{q}_X.$$

Therefore, (S6.7) is exactly (S6.4). □

For fixed $c_X > 0$ and $\eta > 0$, the identification $\widetilde{q}_X = \eta V$ is equivalent to

$$q_X(\eta; c_X) = \frac{\eta V + \sqrt{(\eta V)^2 + 4c_X(1 + \eta V)}}{2}. \tag{S6.10}$$

**Corollary S6.1.** *Suppose that $q_X = \eta V > 0$ is fixed. In the RMT limiting formula, as $c_X \to 0^+$,*

$$I_{\mathrm{RMT}}^{(2)} \longrightarrow I_{\mathrm{GG}}(\eta).$$

*Proof.* For sufficiently small $c_X$, $q_X^2 > c_X$, and hence

$$\widetilde{q}_X = \frac{q_X^2 - c_X}{q_X + c_X} \longrightarrow q_X = \eta V.$$

The result follows from Proposition S6.1. □

If $\eta(U) = a_U U$, the direct GG sequencing-depth law corresponds to the special case

$$q_X(U) = a_U V U$$

of Assumption S5.2, with

$$a_X = 0, \qquad b_X = a_U V.$$

*Remark* S6.1*.* The equality above concerns the limiting information score formulas, not the finite-sample data models. For $r > 1$, our RMT information is a sum of rank-one channel contributions and is not generally a single two-parameter GG curve. At finite $c_X$, the RMT law also contains the phase transition and the loss from estimating the PCA direction.

#### S6.3 Effect of measurement noise on cell-number scaling

For a fixed set of recoverable biological factors, our RMT framework predicts two effects of increasing measurement noise on cell-number scaling: (1) a reduction in the asymptotic information ceiling $I_\infty^n$, and (2) an increase in cell-number sensitivity.

##### S6.3.1 Theoretical prediction

The Gaussian-channel noise law of Gowri et al. characterizes information loss due to measurement noise. In our RMT model, the recovery of shared biological directions depends jointly on the signal-to-noise ratio and the number of cells. Using natural logarithms, our effective cell-number scaling law (S5.9) can be written as

$$I(n) = I_\infty^n - C_1 \log(1 + A_1/n), \qquad I_\infty^n - I(n) = \frac{C_1 A_1}{n} + O(n^{-2}). \tag{S6.11}$$

Here $K = C_1 A_1$ controls the leading $1/n$ information loss.

For equal training and test RNA signal strengths and retained factors above the recovery threshold $nq_{X,k}^2 > p$, Eq. (S5.6) gives

$$I(n) = I_\infty^n - \frac{1}{2} \sum_{k=1}^{r} \log\left(1 + \frac{A_k}{n}\right), \qquad A_k = \frac{\theta_{Y,k} p}{q_{X,k}[1 + (1 - \theta_{Y,k}) q_{X,k}]}. \tag{S6.12}$$

Here $q_{X,k} = p\beta_k^2/\sigma_X^2$ is the signal strength, with signal amplitude $\beta_k$, noise SD $\sigma_X$, gene number $p$, and fixed target recovery $\theta_{Y,k}$. Taking $n \to \infty$ gives the ceiling, while using $\log(1 + A_k/n) \approx A_k/n$ gives the leading $1/n$ coefficient:

$$I_\infty^n = -\frac{1}{2} \sum_{k=1}^{r} \log\left(1 - \frac{\theta_{Y,k} q_{X,k}}{1 + q_{X,k}}\right), \qquad K = C_1 A_1 = \frac{1}{2} \sum_{k=1}^{r} A_k. \tag{S6.13}$$

At fixed biological signal and target recovery, increasing noise decreases $q_{X,k}$, reducing $I_\infty^n$ and increasing $K$.

##### S6.3.2 Empirical validation

We downsampled RNA UMIs in DOGMA-seq and applied square-root normalization to stabilize count variance. Our RMT scaling law closely fit RNA–ADT information across the stable depth range (Figure S3A; mean $R^2 = 0.999$). Lower UMI depth reduced the information ceiling and increased sensitivity (Figure S3B,C). Separate RMT-derived depth fits captured both trends. COMBAT showed the same trends with square-root normalization; DOGMA-seq with log normalization showed no significant change in sensitivity.

To test the RMT prediction directly, we added independent Gaussian noise with mean zero and variance $v$ to each entry of the normalized RNA data from the PBMC dataset, using the same variance for training and test data. We calibrated the reference signal-to-noise parameters $q_{X,k}(0)$ and target recovery $\theta_{Y,k}$ using only the original training data. Under our depth model, $q_{X,k}$ varies approximately linearly with UMI depth $U$, allowing an offset, $q_{X,k}(U) = a_{X,k} + b_{X,k}U$ (Section S4.10). In this added-noise experiment, UMI depth was held fixed, and $q_{X,k}(0)$ denotes the reference value at that depth before adding Gaussian noise. Under the spiked covariance approximation, the resulting signal-to-noise parameter is

$$q_{X,k}(v) = \frac{q_{X,k}(0)}{1 + v/s_0^2} \tag{S6.14}$$

where $s_0^2$ is the reference residual noise variance and $q_{X,k}(0)$ is the value before adding noise. Target recovery $\theta_{Y,k}$ remains fixed. Without refitting at each noise level, RMT captured the held-out scaling curves, particularly at larger cell numbers (Figure S3D), and predicted both the decrease in the information ceiling (Figure S3E) and the increase in cell-number sensitivity (Figure S3F). All 11 predicted sensitivities fell within the empirical 95% confidence intervals. Figure S3G shows the same results in factor-specific SNR coordinates.

In the large-$n$ regime, higher cell-number sensitivity means that adding the same number of cells from the same cell-number baseline yields a larger improvement in the information score (Figure S3H). With biological signal and target recovery fixed and the same signals remaining detectable, increasing input noise both lowers the information ceiling $I_\infty^n$ and increases the leading finite-cell deficit coefficient $K_{\mathrm{RMT}}$, estimated by $K = C_1A_1$ in the effective curve.

### S7 Scaling laws for pretraining resources

We train PCA on A and evaluate the information score of Section S1.2 on independent test data B.

#### S7.1 Independent training and test datasets

**Assumption S7.1** (Training and test model)**.** Let

$$
\begin{aligned}
X_A &= U_X \Lambda_{X,A} Y_A^\top + \tau_{X,A} W_{X,A}, \\
X_B &= U_X \Lambda_{X,B} Y_B^\top + \tau_{X,B} W_{X,B}, \\
Y'_B &= U_Y \Lambda_{Y,B} Y_B^\top + \tau_{Y',B} W_{Y',B},
\end{aligned}
\tag{S7.1}
$$

where $U_X \in \mathbb{R}^{p \times r}$, $U_Y \in \mathbb{R}^{p_Y \times r}$, and $Y_a \in \mathbb{R}^{n_a \times r}$, $a \in \{A, B\}$, are deterministic and satisfy

$$
U_X^\top U_X = U_Y^\top U_Y = Y_a^\top Y_a = I_r, \qquad Y_a^\top \mathbf{1}_{n_a} = 0.
$$

The $\Lambda$'s are positive diagonal matrices and the $\tau$'s are positive. The three noise matrices have mutually independent centered Gaussian entries with

$$
\operatorname{Var}((W_{X,A})_{ij}) = \operatorname{Var}((W_{X,B})_{ij}) = 1/p, \qquad \operatorname{Var}((W_{Y',B})_{ij}) = 1/p_Y.
$$

Define

$$
\begin{aligned}
c_A &= \frac{p}{n_A}, & q_{X,A,k} &= \frac{p}{n_A} \left( \frac{\lambda_{X,A,k}}{\tau_{X,A}} \right)^2, \\
c_{Y,B} &= \frac{p_Y}{n_B}, & q_{X,B,k} &= \frac{p}{n_B} \left( \frac{\lambda_{X,B,k}}{\tau_{X,B}} \right)^2, \\
& & q_{Y,B,k} &= \frac{p_Y}{n_B} \left( \frac{\lambda_{Y,B,k}}{\tau_{Y',B}} \right)^2.
\end{aligned}
\tag{S7.2}
$$

**Assumption S7.2** (Asymptotic regime)**.** The rank $r$ is fixed, $p, n_A, n_B, p_Y \to \infty$, and

$$
p/n_A \to c_A \in (0, \infty), \qquad p_Y/n_B \to c_{Y,B} \in (0, \infty).
$$

The strengths in (S7.2) converge to finite positive limits, denoted by the same symbols. The training and target limits are distinct within each set and satisfy, for some $\delta > 0$,

$$
\min_k |q_{X,A,k} - \sqrt{c_A}| \geq \delta, \qquad \min_k |q_{Y,B,k} - \sqrt{c_{Y,B}}| \geq \delta.
$$

Set $J_a = I_{n_a} - \mathbf{1}_{n_a} \mathbf{1}_{n_a}^\top / n_a$. Let $\widehat{U}_{X,A}$ contain the first $r$ left singular vectors of $X_A J_A$, and define

$$
H_{X,B} = X_B^\top \widehat{U}_{X,A}, \qquad \overline{H}_{X,B} = J_B H_{X,B}. \tag{S7.3}
$$

The target PCA of $Y'_B J_B$ is fixed across training designs:

$$
H_{Y,B} = \widehat{V}_{Y,B} \widehat{\Lambda}_{Y,B}, \qquad \widehat{V}_{Y,B}^\top \widehat{V}_{Y,B} = I_r, \qquad J_B \widehat{V}_{Y,B} = \widehat{V}_{Y,B}.
$$

By Section S3.1,

$$
\theta_{Y,B,k} = \begin{cases}
\dfrac{q_{Y,B,k}^2 - c_{Y,B}}{q_{Y,B,k}(q_{Y,B,k} + 1)}, & q_{Y,B,k} > \sqrt{c_{Y,B}}, \\
0, & q_{Y,B,k} < \sqrt{c_{Y,B}}.
\end{cases}
\tag{S7.4}
$$

Components are labeled by their population factors. B is held fixed across training designs at each problem size; the theorem still takes $n_B \to \infty$.

#### S7.2 Recovery of training gene directions

**Lemma S7.1** (Training loading recovery)**.** *Under Assumptions S7.1–S7.2, let*

$$\eta_{A,k} = \begin{cases} \dfrac{q_{X,A,k}^2 - c_A}{q_{X,A,k}(q_{X,A,k} + c_A)}, & q_{X,A,k} > \sqrt{c_A}, \\ 0, & q_{X,A,k} < \sqrt{c_A}. \end{cases} \tag{S7.5}$$

*After column signs and labeling,*

$$C_A := U_X^\top \widehat{U}_{X,A} \xrightarrow{\mathbb{P}} D_\eta^{1/2}, \qquad D_\eta = \operatorname{diag}(\eta_{A,1}, \ldots, \eta_{A,r}). \tag{S7.6}$$

*Proof.* For uncentered PCA, $\sqrt{c_A} X_A/\tau_{X,A}$ has noise variance $1/n_A$ and spikes $\sqrt{q_{X,A,k}}$. Ding (2020, Eq. (2.9), Theorem 2.3) gives

$$|u_{X,j}^\top \widehat{u}_{X,A,k}|^2 \xrightarrow{\mathbb{P}} \delta_{jk} \frac{q_{X,A,k}^2 - c_A}{q_{X,A,k}(q_{X,A,k} + c_A)} \quad (q_{X,A,k} > \sqrt{c_A}),$$

with vanishing subcritical overlaps.

For centered PCA, choose $L_A$ with

$$L_A^\top L_A = I_{n_A-1}, \quad L_A L_A^\top = J_A, \quad (L_A^\top Y_A)^\top (L_A^\top Y_A) = I_r.$$

The nonzero left singular vectors of $X_A J_A$ equal those of $X_A L_A$. Gaussian invariance gives independent $\mathcal{N}(0, 1/p)$ entries in $W_{X,A} L_A$, and

$$\frac{p}{n_A - 1} \to c_A, \qquad \frac{n_A}{n_A - 1} q_{X,A,k} \to q_{X,A,k}.$$

Applying the same theorem proves (S7.6). The target centering argument is identical. $\square$

#### S7.3 Information recovery on the test dataset

Set

$$G_B = \frac{\sqrt{p}}{\tau_{X,B}} \overline{H}_{X,B}, \qquad K_B = \sqrt{n_B} \widehat{V}_{Y,B}, \qquad Q_B = \operatorname{diag}(q_{X,B,1}, \ldots, q_{X,B,r}).$$

By invertible-column invariance of (S1.3), $\widehat{I}(G_B, K_B) = \widehat{I}(\overline{H}_{X,B}, H_{Y,B})$.

**Lemma S7.2** (Test covariance)**.** *Under Assumptions S7.1–S7.2,*

$$\begin{aligned} \widehat{\Sigma}_{G_B} &= I_r + C_A^\top Q_B C_A + O_{\mathbb{P}}(n_B^{-1/2}), \\ \widehat{\Sigma}_{K_B} &= I_r, \\ \widehat{\Sigma}_{G_B K_B} &= C_A^\top Q_B^{1/2} Y_B^\top \widehat{V}_{Y,B} + O_{\mathbb{P}}(n_B^{-1/2}). \end{aligned} \tag{S7.7}$$

*Errors are in Frobenius norm.*

*Proof.* Conditional on $\mathcal{F} = \sigma(X_A, Y_B')$, the rows of $E_B = \sqrt{p}\, W_{X,B}^\top \widehat{U}_{X,A}$ are independent $\mathcal{N}(0, I_r)$. Thus

$$G_B = \sqrt{n_B}\, Y_B Q_B^{1/2} C_A + J_B E_B, \tag{S7.8}$$

and

$$
\begin{aligned}
\widehat{\Sigma}_{G_B} &= C_A^\top Q_B C_A + \frac{1}{n_B} E_B^\top J_B E_B \\
&\quad + \frac{1}{\sqrt{n_B}} \left( C_A^\top Q_B^{1/2} Y_B^\top E_B + E_B^\top Y_B Q_B^{1/2} C_A \right), \\
\widehat{\Sigma}_{G_B K_B} &= C_A^\top Q_B^{1/2} Y_B^\top \widehat{V}_{Y,B} + \frac{1}{\sqrt{n_B}} E_B^\top \widehat{V}_{Y,B}.
\end{aligned}
$$

Since $r$ is fixed,

$$
\frac{1}{n_B} E_B^\top J_B E_B = I_r + O_{\mathbb{P}}(n_B^{-1/2}), \qquad Y_B^\top E_B = O_{\mathbb{P}}(1), \qquad E_B^\top \widehat{V}_{Y,B} = O_{\mathbb{P}}(1).
$$

Together with bounded $Q_B$ and $\|C_A\|_{\mathrm{op}} \le 1$, these imply (S7.7). □

**Theorem S7.1** (Test information)**.** *Under Assumptions S7.1–S7.2, the squared canonical correlations converge, as a multiset, to*

$$
\{\psi_{X,B,k}\theta_{Y,B,k} : k = 1, \ldots, r\}, \qquad \psi_{X,B,k} = \frac{q_{X,B,k}\eta_{A,k}}{1 + q_{X,B,k}\eta_{A,k}}. \tag{S7.9}
$$

*Moreover,*

$$
\begin{aligned}
\widehat{I}(\overline{H}_{X,B}, H_{Y,B}) &\xrightarrow{\mathbb{P}} I_{\mathrm{RMT}}^{\mathrm{test}}, \\
I_{\mathrm{RMT}}^{\mathrm{test}} &= -\frac{1}{2} \sum_{k=1}^{r} \log(1 - \psi_{X,B,k}\theta_{Y,B,k}) \\
&= \frac{1}{2} \sum_{k=1}^{r} \log \frac{1 + q_{X,B,k}\eta_{A,k}}{1 + q_{X,B,k}(1 - \theta_{Y,B,k})\eta_{A,k}}.
\end{aligned} \tag{S7.10}
$$

*Proof.* Let $D_\theta = \operatorname{diag}(\theta_{Y,B,k})$. By Section S3.1 and the preceding lemmas,

$$
\begin{aligned}
Y_B^\top \widehat{V}_{Y,B} &\xrightarrow{\mathbb{P}} D_\theta^{1/2}, \\
\widehat{\Sigma}_{G_B} &\xrightarrow{\mathbb{P}} S = \operatorname{diag}(1 + q_{X,B,k}\eta_{A,k}), \\
\widehat{\Sigma}_{G_B K_B} &\xrightarrow{\mathbb{P}} T = \operatorname{diag}(\sqrt{q_{X,B,k}\eta_{A,k}\theta_{Y,B,k}}), \\
S - TT^\top &= \operatorname{diag}\bigl(1 + q_{X,B,k}(1 - \theta_{Y,B,k})\eta_{A,k}\bigr) \succeq I_r.
\end{aligned}
$$

For $n_B - 1 \ge 2r$, the joint sample covariance is positive definite almost surely: conditional on $\mathcal{F}$, the noise component orthogonal to the target space has rank $r$. The squared canonical correlations are the eigenvalues of

$$
\widehat{\Sigma}_{G_B}^{-1/2} \widehat{\Sigma}_{G_B K_B} \widehat{\Sigma}_{K_B}^{-1} \widehat{\Sigma}_{K_B G_B} \widehat{\Sigma}_{G_B}^{-1/2} \xrightarrow{\mathbb{P}} S^{-1/2} TT^\top S^{-1/2}.
$$

Continuity of eigenvalues gives (S7.9). The block-determinant identity gives

$$
\widehat{I}(G_B, K_B) \xrightarrow{\mathbb{P}} \frac{1}{2} \log \frac{\det S}{\det(S - TT^\top)},
$$

proving (S7.10). □

For $Q_{X,B} = G_B(G_B^\top G_B)^{-1/2}$,

$$
Y_B^\top Q_{X,B} \xrightarrow{\mathbb{P}} \operatorname{diag}(\sqrt{\psi_{X,B,k}}), \qquad \psi_{X,B,k}\theta_{Y,B,k} > 0 \iff q_{X,A,k} > \sqrt{c_A},\ \theta_{Y,B,k} > 0.
$$

*Remark* S7.1. Below, $I_B$ denotes (S7.10) evaluated at finite-design parameters. Scaling identities and expansions refer to this deterministic prediction. Critical windows are excluded.

#### S7.4 Pretraining cell-number scaling

As in Assumption S5.1, hold $p, q_k = q_{X,A,k}, s_k = q_{X,B,k}, t_k = \theta_{Y,B,k}$ fixed and vary $n_A$, with $c_A = p/n_A$. Define

$$
\begin{aligned}
n_{A,\mathrm{crit}} &= \max_k \frac{p}{q_k^2}, \\
I_{\infty,B} &= \frac{1}{2} \sum_{k=1}^{r} \log \frac{1 + s_k}{1 + s_k(1 - t_k)}, \\
A_k^{\mathrm{num}} &= \frac{p(q_k - s_k)}{q_k^2(1 + s_k)}, \\
A_k^{\mathrm{den}} &= \frac{p[q_k - s_k(1 - t_k)]}{q_k^2[1 + s_k(1 - t_k)]}.
\end{aligned}
\tag{S7.11}
$$

**Proposition S7.1** (Training cell-number law)**.** *For $n_A > n_{A,\mathrm{crit}}$,*

$$
I_B(n_A) = I_{\infty,B} + \frac{1}{2} \sum_{k=1}^{r} \log \left( 1 + \frac{A_k^{\mathrm{num}}}{n_A} \right) - \frac{1}{2} \sum_{k=1}^{r} \log \left( 1 + \frac{A_k^{\mathrm{den}}}{n_A} \right). \tag{S7.12}
$$

*The logarithm arguments are positive, $I_B'(n_A) \geq 0$, and $I_B(n_A) \to I_{\infty,B}$.*

*Proof.* For one factor, set $q = q_k, s = s_k, t = t_k, c = p/n_A < q^2$. Substituting $\eta = (q^2 - c)/[q(q + c)]$ gives

$$
I_{B,k}(n_A) = \frac{1}{2} \log \frac{q^2(1 + s) + (q - s)c}{q^2[1 + s(1 - t)] + [q - s(1 - t)]c}. \tag{S7.13}
$$

The numerator and denominator satisfy

$$
q^2(1 + s) + (q - s)c = q(q + c) + s(q^2 - c) > 0,
$$

$$
q^2[1 + s(1 - t)] + [q - s(1 - t)]c = q(q + c) + s(1 - t)(q^2 - c) > 0.
$$

Factoring their leading constants yields (S7.12). Moreover,

$$
A_k^{\mathrm{den}} - A_k^{\mathrm{num}} = \frac{p s_k t_k (1 + q_k)}{q_k^2(1 + s_k)[1 + s_k(1 - t_k)]} \geq 0, \tag{S7.14}
$$

and hence

$$
\frac{dI_{B,k}}{dn_A} = \frac{A_k^{\mathrm{den}} - A_k^{\mathrm{num}}}{2(n_A + A_k^{\mathrm{num}})(n_A + A_k^{\mathrm{den}})} \geq 0.
$$

The limit follows from $p/n_A \to 0$. Subcritical contributions are zero by (S7.5). $\square$

**Corollary S7.1** (Matched strengths)**.** *If $s_k = q_k$ for all $k$, then*

$$
\psi_{X,B,k}(n_A) = \frac{q_k^2 - p/n_A}{q_k(q_k + 1)} \qquad (n_A > p/q_k^2), \tag{S7.15}
$$

*and, for $n_A > n_{A,\mathrm{crit}}$,*

$$
I_B(n_A) = I_{\infty,B} - \frac{1}{2} \sum_{k=1}^{r} \log \left( 1 + \frac{A_k^{\mathrm{match}}}{n_A} \right), \qquad A_k^{\mathrm{match}} = \frac{p t_k}{q_k[1 + q_k(1 - t_k)]}. \tag{S7.16}
$$

*This is* (S5.6) *with $n = n_A, q_{X,k} = q_k, \theta_{Y,k} = t_k$.*

*Proof.* Writing $c = p/n_A$,

$$\frac{q\eta}{1+q\eta} = \frac{q^2-c}{q+c+q^2-c} = \frac{q^2-c}{q(q+1)}.$$

Also $A_k^{\mathrm{num}} = 0$ and $A_k^{\mathrm{den}} = A_k^{\mathrm{match}}$ in (S7.12). □

Using $\log(1+x) = x + O(x^2)$,

$$I_{\infty,B} - I_B(n_A) = \frac{1}{2n_A}\sum_{k=1}^{r}(A_k^{\mathrm{den}} - A_k^{\mathrm{num}}) + O(n_A^{-2}). \tag{S7.17}$$

If $A_k^{\mathrm{match}} \equiv A$, the matched sum equals $(r/2)\log(1+A/n_A)$; otherwise a single logarithm is generally an empirical approximation.

*Remark* S7.2 (The limit $c_A \to 0$). Equation (S7.17) expands the deterministic curve at fixed $p$. For the random score, let $p$ be fixed or $p/n_A \to 0$, with distinct positive $q_k$. Then

$$\left\| \frac{p}{n_A\tau_{X,A}^2} X_A J_A X_A^\top - \left(I_p + U_X \operatorname{diag}(q_k) U_X^\top\right) \right\|_{\mathrm{op}} \xrightarrow{\mathbb{P}} 0,$$

by Gaussian sample-covariance consistency and a signal–noise term of order $O_{\mathbb{P}}(\sqrt{p/n_A})$. Fixed eigenvalue gaps give $C_A \xrightarrow{\mathbb{P}} I_r$; with $n_B \to \infty$, Lemma S7.2 yields the same ceiling. No inverse-$n_A$ rate for the random score follows from this argument.

#### S7.5 Pretraining sequencing-depth scaling

Fix $n_A, p, s_k = q_{X,B,k}, t_k = \theta_{Y,B,k}$. Following Section S4.10, assume

$$q_k(U) := q_{X,A,k}(U) = a_k + b_k U > 0, \qquad b_k > 0, \tag{S7.18}$$

at designs satisfying Assumption S7.2. Set

$$U_{A,\mathrm{crit}} = \max_{1\le k\le r}\left\{0, \frac{\sqrt{c_A} - a_k}{b_k}\right\}. \tag{S7.19}$$

**Proposition S7.2** (Training-depth law)**.** *For $U > U_{A,\mathrm{crit}}$,*

$$I_B(U) = \frac{1}{2}\sum_{k=1}^{r}\log\frac{(1+s_k)q_k(U)^2 + c_A q_k(U) - s_k c_A}{[1+s_k(1-t_k)]q_k(U)^2 + c_A q_k(U) - s_k(1-t_k)c_A}. \tag{S7.20}$$

*Moreover, $I_B'(U) \ge 0$. Under* (S7.18) *as $U \to \infty$,*

$$\lim_{U\to\infty} I_B(U) = I_{\infty,B} = \frac{1}{2}\sum_{k=1}^{r}\log\frac{1+s_k}{1+s_k(1-t_k)}, \tag{S7.21}$$

$$I_{\infty,B} - I_B(U) = \frac{1}{2U}\sum_{k=1}^{r}\frac{c_A s_k t_k}{b_k(1+s_k)[1+s_k(1-t_k)]} + O(U^{-2}). \tag{S7.22}$$

*Proof.* Substitution of $\eta_{A,k} = (q_k^2 - c_A)/[q_k(q_k + c_A)]$ in (S7.10) gives (S7.20); positivity follows as in (S7.13). Let

$$F_k(\eta) = \frac{1}{2} \log \frac{1 + s_k\eta}{1 + s_k(1 - t_k)\eta}.$$

For $q > \sqrt{c_A}$,

$$\frac{d\eta}{dq} = \frac{c_A(q^2 + 2q + c_A)}{q^2(q + c_A)^2} > 0, \qquad F_k'(\eta) = \frac{s_k t_k}{2(1 + s_k\eta)[1 + s_k(1 - t_k)\eta]} \geq 0.$$

Thus $dF_k(\eta(q_k(U)))/dU \geq 0$; subcritical terms are zero. For large $U$,

$$\begin{aligned}
1 - \eta_{A,k} &= \frac{c_A(q_k + 1)}{q_k(q_k + c_A)} = \frac{c_A}{q_k} + O(q_k^{-2}), \\
F_k(1) - F_k(\eta_{A,k}) &= F_k'(1)(1 - \eta_{A,k}) + O((1 - \eta_{A,k})^2) \\
&= \frac{c_A s_k t_k}{2(1 + s_k)[1 + s_k(1 - t_k)]q_k(U)} + O(U^{-2}), \\
q_k(U)^{-1} &= (b_k U)^{-1} + O(U^{-2}).
\end{aligned}$$

Summing proves (S7.21)–(S7.22). The high-dimensional limit precedes the large-depth expansion. □

With

$$D_k = \frac{c_A s_k t_k}{b_k(1 + s_k)[1 + s_k(1 - t_k)]}, \qquad \delta_k = a_k/b_k,$$

the expansion $\log(1 + x) = x + O(x^2)$ also gives

$$I_B(U) = I_{\infty,B} - \frac{1}{2} \sum_{k=1}^{r} \log\left(1 + \frac{D_k}{U + \delta_k}\right) + O(U^{-2}). \tag{S7.23}$$

For fixed test strengths,

$$\lim_{U \to \infty} \psi_{X,B,k} = \frac{s_k}{1 + s_k} < 1, \qquad I_{\infty,B} \leq -\frac{1}{2} \sum_k \log(1 - t_k) = I_\infty^U,$$

with strict inequality if some $t_k > 0$. If instead $q_{X,A,k}(U) = q_{X,B,k}(U) = q_k(U)$ for every depth, with fixed $t_k$, then

$$\psi_{X,B,k}(U) = \frac{q_k(U)^2 - c_A}{q_k(U)(q_k(U) + 1)} \quad (q_k(U) > \sqrt{c_A}),$$

recovering (S5.14) with $c_X = c_A, \theta_{Y,k} = t_k$.

*Remark* S7.3 (Scope)*.* The results assume a frozen PCA encoder and common input loadings $U_X$. The score is interpreted as in Section S1.2. If training strength saturates instead of satisfying (S7.18), the depth limit must be evaluated using (S7.10).
